# Telomeric repeat remodeling and dysploid evolution in slipper orchids: insights from comparative cytogenetics and a giant genome

**DOI:** 10.64898/2026.12.17.774974

**Authors:** Tianying Lan, Johanna Merkel, Charlotte Lindqvist, Victor A. Albert

## Abstract

Dysploid evolution remains incompletely understood in the slipper orchid genus *Paphiopedilum*, despite extensive phylogenetically structured chromosome-number variation. We integrate comparative fluorescence in situ hybridization (FISH) across 41 species with a new ca. 19-gigabase draft genome of *Paphiopedilum gigantifolium* to investigate chromosome evolution. Twelve chromosomal patterns of telomeric-repeat distribution reveal distinct evolutionary regimes, characterized by centromeric and pericentromeric accumulations in early-diverging species and extensive subtelomeric amplification in several derived lineages. Some of the most extensively remodeled chromosomes occur in species retaining the ancestral chromosome number, whereas entire dysploid lineages exhibit conventional terminal telomeric signals. Comparisons with FISH-based ribosomal DNA distributions in the same plants reveal both shared and independent patterns of repeat redistribution. Repetitive DNA occupies over 93% of the assembly of *P. gigantifolium*. The strongest telomeric-repeat concentrations preferentially occur near the ends of long contigs, and a single LTR-like repeat family overlaps nearly 99% of the sequence comprising tandem telomeric arrays of five or more copies, revealing a potential molecular substrate for their amplification and dispersal. Additional discoveries include a satellite-like repeat family approaching a gigabase in abundance, extensive diversification of ribosomal DNA-associated repeats, and distinctive repeat composition in exceptionally expanded putative introns. Together, our cytological and genomic findings inform a mechanistic model in which chromosome breakage, end stabilization, repeat amplification and differential persistence of rearrangements interact, but need not proceed in concert. This framework illuminates how repetitive DNA may contribute to genome expansion, karyotypic diversification and ultimately evolutionary divergence in slipper orchids.

**Article summary:** Changes in chromosome number and repetitive DNA proliferation are major features of plant genome evolution, but their interrelationships remain poorly understood. Comparative fluorescence in situ hybridization (FISH) across 41 species of *Paphiopedilum* reveals diverse patterns of telomeric and ribosomal DNA redistribution, often independent of chromosome-number changes. Sequence analyses of the ∼19-gigabase *P. gigantifolium* genome uncover unusual repeat architectures, suggesting mechanisms for repeat amplification and dispersal. Together, these findings illuminate the origins of chromosomal architectural diversity in slipper orchids and provide broader insights into dysploid evolution in plants, particularly the roles of telomeric DNA in chromosome breakage, repair, and restructuring.

**Graphical abstract:** 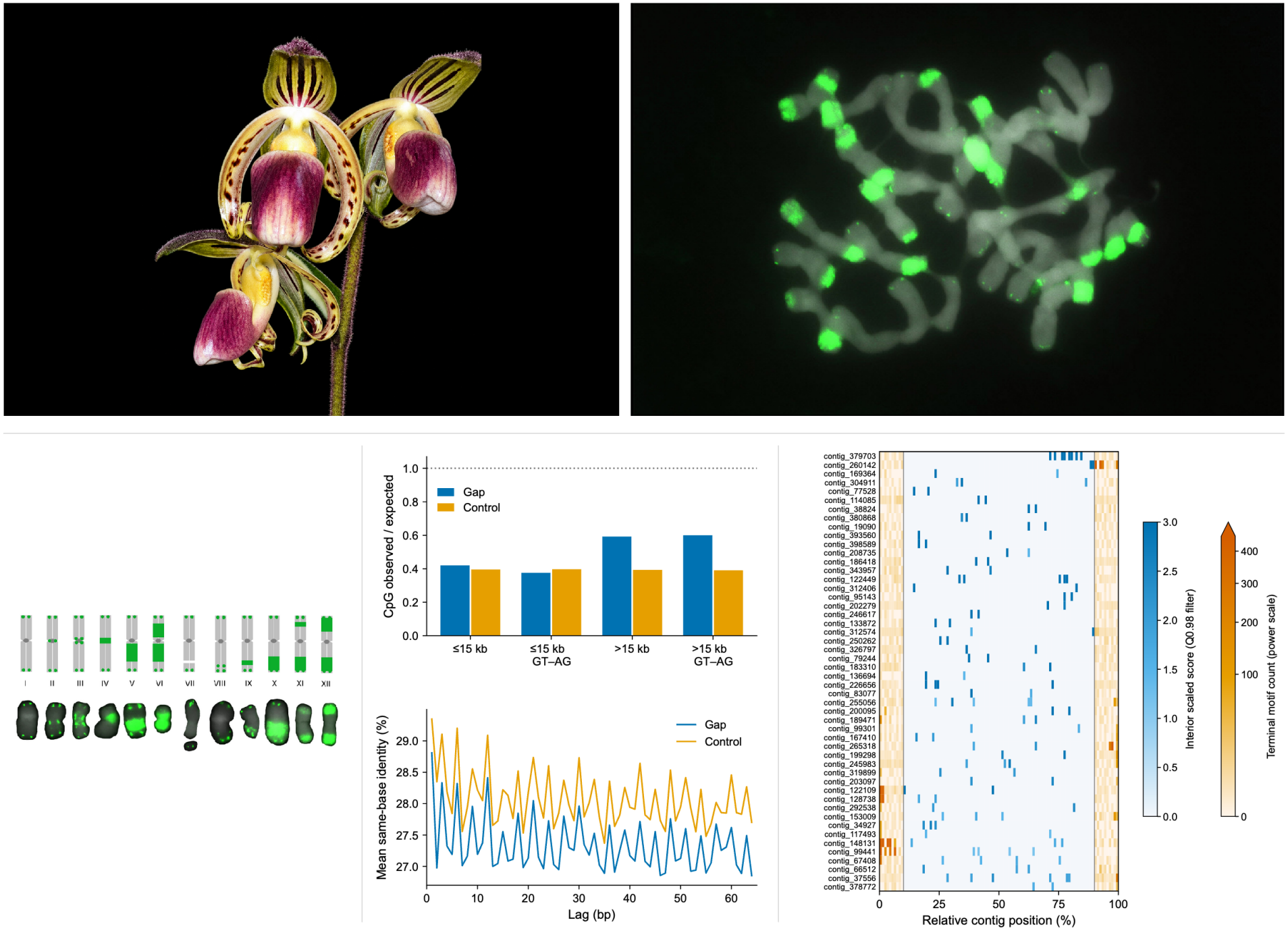

Chromosomal and genomic dimensions of repeat proliferation in *Paphiopedilum*. Clockwise from upper left: flowers of *P. gigantifolium*; metaphase chromosomes of the same species exhibiting multiple, prominent terminal and subtelomeric telomeric FISH signals (green, telomeric probe; gray, DAPI); the distribution of telomeric motifs along 50 selected long contigs of the 19.039-Gb CoGe analytical assembly, revealing both terminal concentrations (orange; not necessarily chromosome ends) and prominent internal peaks (blue, independently scaled); short-range sequence identity across nucleotide lags of 1–64 bp, distinguishing long predicted introns from matched genomic controls (bottom); elevated relative CpG retention in long predicted introns, including those with canonical GT–AG boundaries (top); and twelve chromosomal telomeric signal classes with representative chromosomes from the comparative 41-species FISH survey. Together, these observations illuminate the extraordinary diversity of repetitive sequence architectures in slipper orchids, extending from chromosome-scale evolutionary restructuring to the distinctive molecular organization of predicted gene regions.

## Introduction

Chromosome-number changes and the expansion of repetitive DNA are two of the most conspicuous features of plant genome evolution. Yet the relationships between these processes are not straightforward: genomes can acquire profoundly different chromosome architectures without a change in chromosome number, and changes in chromosome number need not be accompanied by extensive accumulation of particular DNA repeats. Slipper orchids provide an especially informative comparative system in which to examine these relationships. *Paphiopedilum*, together with *Phragmipedium* and *Mexipedium*, comprise the conduplicate, strap-leaved members of the slipper orchid subfamily Cypripedioideae, a lineage long recognized for extraordinary diversity in chromosome number and karyotype structure (Karasawa and Tanaka 1980; Leitch et al. 2009; Karasawa 1980; Karasawa 1979; Karasawa 1986). Early-branching sections of the paleotropical genus *Paphiopedilum* are typically characterized by diploid chromosome numbers of 2*n* = 26 (*x* = 13), whereas more phylogenetically derived sections exhibit a wide range of chromosome numbers forming an extended dysploid series (Karasawa 1979). These patterns are not readily explained by progressive gain or loss of individual chromosomes in a classical aneuploid sense, but instead are most parsimoniously interpreted as the outcome of repeated structural chromosome rearrangements, including centric fission and, likely, additional fusion- and translocation-associated changes (cf. (Stebbins 1971)). A broader cypripedioid perspective reinforces the significance of this pattern: multiple molecular phylogenetic studies support *Mexipedium* as sister to the neotropical genus *Phragmipedium*, with that pair together sister to *Paphiopedilum* (Lan and Albert 2011; Guo et al. 2012; Tsai et al. 2020; Górniak et al. 2021; Lee et al. 2017b; Guo et al. 2015; Górniak et al. 2025; Albert and Chase 1992), and cytological work indicates that *Phragmipedium* also spans a broad dysploid range (Karasawa 1980), albeit from a different fundamental chromosome number of *x* = 9, whereas *Mexipedium* is 2*n* = 26 but has a karyotype distinct from that of *Paphiopedilum* (Leitch et al. 2009). Thus, extensive chromosome structural repatterning is not unique to *Paphiopedilum* among slipper orchids, but *Paphiopedilum* provides an especially striking case in which dysploid diversification has unfolded repeatedly within a well-resolved phylogenetic framework. Despite this long-standing cytological context, the chromosomal mechanisms responsible for *Paphiopedilum*’s extraordinary karyotypic diversity remain incompletely resolved. This unresolved mechanistic question also bears on the evolutionary significance of dysploidy more generally. As emphasized by Stebbins, dysploid chromosome series can contribute to speciation by generating structural heterozygosity and partial reproductive barriers (Stebbins 1971; Jones 1998), a perspective especially relevant to *Paphiopedilum* given its frequent hybridization, fragmented distributions, and small population sizes (Averyanov et al. 2003). Because chromosome rearrangements often entail chromosome breakage, end stabilization, and rejoining, telomeric DNA provides a key molecular perspective through which structural change can be interpreted. Telomeric DNA protects chromosome ends and facilitates proper replication and segregation (Fuchs et al. 1995). In most flowering plants, telomeric DNA consists of tandem arrays of the Arabidopsis-type repeat (TTTAGGG)*n* localized at chromosome termini (Watson and Riha 2010). However, telomeric repeats are also frequently detected at interstitial chromosomal positions in diverse taxa (Fuchs et al. 1995; Uchida et al. 2002; Tek and Jiang 2004). Such interstitial telomeric repeats (ITRs) have often been interpreted as remnants of historical chromosome fusion events, though alternative mechanisms including repeat amplification and repair-associated insertion have also been proposed (Gaspin et al. 2010). At the molecular level, studies in model plant systems have demonstrated that interstitial telomeric repeats are dynamic genomic elements closely linked to DNA breakage and repair pathways (Richards et al. 1991; Watson and Riha 2010). Telomeric repeats can be inserted at double-strand break (DSB) sites through telomerase-mediated healing or nonhomologous end joining, particularly in subtelomeric regions, and may subsequently undergo rapid amplification or dispersal through recombination-mediated processes (Gaspin et al. 2010; Nergadze et al. 2004; Richards et al. 1991). Although genomic resources for Cypripedioideae remain limited, available genome size data (Cox et al. 1998) and repeat analyses indicate that slipper orchid genomes are exceptionally repeat-rich (Lee et al. 2018). This genomic architecture provides a plausible substrate for recurrent breakage, rearrangement, and repeat amplification, suggesting that telomeric repeat dynamics are tightly linked to broader patterns of genome evolution in the group.

Distinguishing among these mechanisms requires relating the chromosomal distribution of telomeric repeats to their underlying molecular organization. Although fluorescence in situ hybridization (FISH) reveals the chromosomal localization and relative extent of repeat accumulations, it cannot distinguish the sequence architectures or evolutionary processes responsible for individual signals. This distinction is particularly important in *Paphiopedilum*, where similar karyotypes and telomeric-repeat distributions may arise through different chromosome-remodeling routes. A fusion-remnant model predicts that internal telomeric repeats should primarily behave as vestiges of past chromosome joining events. A repair-insertion model instead predicts that telomere-like tracts can be seeded at double-strand break sites and then follow different evolutionary trajectories depending on chromosomal context (Azzalin et al. 2001; Nergadze et al. 2004). A context-dependent amplification model further predicts that once such tracts are established, their subsequent persistence and cytological visibility should differ between centromeric/pericentromeric and subtelomeric environments, where repeat turnover, recombination, and fitness consequences are unlikely to be equivalent. In particular, rearrangements that disrupt centromere function may impose greater fitness costs than telomere remodeling, reducing their likelihood of evolutionary persistence (Schubert and Lysak 2011).

These mechanistic possibilities are reinforced by recent syntheses of plant telomere and subtelomere biology, which emphasize that chromosome ends and their adjacent repeat-rich neighborhoods are not passive structures, but dynamic genomic compartments in which double-strand break repair, recombination, repeat exchange, and local chromatin state can interact to shape repeat retention and spread (Aguilar and Prieto 2021; Jenner et al. 2022). Comparative cytogenetics and genome sequencing in other angiosperm groups provide important precedents for interpreting interstitial telomeric repeats in *Paphiopedilum*. In the Brassicaceae, comparative chromosome painting and genome-scale synteny have shown that modern karyotypes with reduced chromosome numbers can retain clear signatures of ancestral chromosomes fused into composite chromosomes, and these signatures can be resolved as mosaics of conserved genomic blocks spanning inferred fusion junctions (Lysak et al. 2005; Lysak et al. 2003; Schranz et al. 2006; Lysak et al. 2009). These studies illustrate how cytological and genome-level evidence can be integrated to reconstruct chromosome remodeling and why ITRs cannot be treated as uniquely diagnostic of any single rearrangement pathway. Taken together, these considerations raise a central question in *Paphiopedilum*: whether the phylogenetically structured diversity of telomeric-repeat patterns reflects a single generic process or multiple distinct remodeling regimes. Addressing this question requires combining broad comparative cytology, which reveals the chromosomal distribution of telomeric repeats across lineages, with genome-based analysis in a representative species with a draft genome assembly, which can identify the sequence contexts underlying one major cytological pattern. Cytological diversity of ribosomal DNA (rDNA) repeat patterns, already studied in *Paphiopedilum* by the present authors (Lan and Albert 2011), provides a complementary record of chromosome evolution that can also be studied at the sequence level in a draft genome assembly. Comparing the distributions of these different repeat families, telomeric and ribosomal, can help distinguish shared chromosomal remodeling processes from repeat-family-specific amplification and dispersal.

Here we combine comparative fluorescence in situ hybridization (FISH) across 41 *Paphiopedilum* species with a new draft genome of *Paphiopedilum gigantifolium* (Braem et al. 1997), a species with strikingly numerous terminal and subtelomeric signals. At the chromosome (cytological) scale, we ask how the distribution of interstitial telomeric repeats (ITRs) relates to dysploid evolution. At the genomic sequence scale, we examine the concentration and organization of telomeric motifs, their relationship to coding sequence and duplicated neighborhoods, and the wider repeat landscape. We also investigate whether genome expansion is reflected in the length and composition of sequences intervening between conserved coding segments. We extend these investigations to ribosomal and satellite-like DNA, asking whether different classes of repetitive DNA exhibit shared or independent patterns of amplification and spatial organization, and whether particular repeat families preferentially accumulate within or outside genic regions. Of particular interest is whether the sequence organization and diversification of ribosomal DNA-associated repeats can help explain the remarkable diversity of rDNA FISH patterns observed across slipper orchids (e.g., (Lan and Albert 2011)). Together, the comparative cytological and genomic investigations provide a framework for exploring the molecular processes underlying chromosomal architectural diversity in *Paphiopedilum* and, more generally, the role of telomeric DNA remodeling in plant dysploid evolution.

## Materials and Methods

### Plant material and comparative cytogenetics

Forty-one species of *Paphiopedilum* (sensu stricto), representing all sections recognized in the senior author’s classification of the genus (Albert and Pettersson 1994), were analyzed. Chromosome preparation, probe labeling and fluorescence in situ hybridization (FISH) followed the protocol of the previous rDNA study (Lan and Albert 2011), except for the probe and post-hybridization washing conditions. Arabidopsis-type telomeric DNA was synthesized by PCR using primers (5′-TTTAGGG-3′)₅ and (5′-CCCTAAA-3′)₅. Slides were washed in 2× SSC at room temperature for 5 min, followed by three 5-min washes in 2× SSC, 0.1% SDS at room temperature and three 5-min washes in 0.1× SSC, 0.1% SDS at 37 °C.

Telomeric FISH patterns were characterized according to the chromosomal position and extent of detectable signals. For comparative analyses, ITRs were scored as present when ectopic telomeric signals occurred in centromeric, pericentromeric or subtelomeric regions. Amplification confined to terminal sites was not scored as an ITR. Dysploid status was defined as an ordinary, diploid somatic chromosome number greater than 26, excluding putative supernumerary chromosomes. The present FISH survey was matched by species and taxonomic section to our previously published 5S and 25S rDNA survey (Lan and Albert 2011). Chromosome preparations for taxa shared between the surveys were obtained from the same individual plants. We compared ITR occurrence with nine traits: the presence of more than two 25S signals (25S rDNA serving as a marker of 45S rDNA loci), 25S signal count, minimum visible 5S signal count, major 5S signal count, the difference between visible and major 5S counts, the number of colocalized 5S and 25S signals as defined in the earlier study, the presence of subtelomeric 25S sites, 5S non-transcribed spacer (NTS) polymorphic sites and dysploid status. Because the telomeric and rDNA surveys involved separate hybridizations, comparisons between these repeat systems were made at the species/individual level, not at the level of corresponding chromosomes.

Binary traits were evaluated using two-sided Fisher exact tests and quantitative or ordinal traits using two-sided Mann–Whitney tests with tie-corrected asymptotic probabilities. To account for taxonomic structure, we also enumerated all possible assignments of ITR status, preserving the observed number of ITR-positive taxa within each section. For each trait, the test statistic was the sum of trait values centered on their respective section means among ITR-positive taxa. Two-sided exact probabilities were calculated from the proportion of assignments with absolute statistics at least as large as observed. Holm correction was applied separately to the nine pooled and nine section-conditioned tests. Section conditioning was used as a sensitivity analysis for shared ancestry, not as a substitute for a phylogenetic comparative model.

### DNA sequencing, genome assembly and assembly assessment

High-molecular-weight DNA of *P. gigantifolium* was extracted following the PacBio protocol developed for *Arabidopsis* (Carlson lysis and genomic DNA purification), as in our previously published plant genome workflow **(Fleck et al. 2024)**. The Circulomics Short Read Eliminator kit was used to reduce the proportion of short fragments. Oxford Nanopore Technologies (ONT) PromethION 2 sequencing was performed across seven flow cells. The ligation-library protocol used SQK-LSK114 (V14; R10.4.1 chemistry). SUP basecalling used Dorado 7.3.9. Read lengths and basecall were characterized with NanoStat **(De Coster et al. 2018)** and Nanoq (Steinig and Coin 2022). Detailed sequencing statistics are provided in Supplementary File S1.

Nanopore long reads were assembled de novo using Flye **(Kolmogorov et al. 2019)** v2.9.3 with high-quality Nanopore reads (--nano-hq), automatic minimum-overlap selection and one internal polishing iteration. Assembly length and Nx, Lx and auN statistics were calculated from the full FASTA index, and nucleotide composition was assessed using BlobToolKit v4.5.3 **(Challis et al. 2020)**. The full assembly comprised 19,212,224,477 bp in 294,358 contigs (N50 = 249,485 bp).

The full Flye assembly was used for assembly assessment, genome-mode BUSCO and initial repeat annotation. To accommodate the CoGe platform limit, the 200,000 longest contigs were uploaded as genome ID 69464 (version 1.0; sequence dataset 157015; annotation dataset 157019; also archived at ENA as PRJEB132110 [ERP210933]). This subset comprised 19,039,288,796 bp (99.10% of the full assembly), with a minimum contig length of 3,532 bp and an N50 of 252,356 bp. All retained contig identifiers and lengths matched those of the original assembly. CoGe 69464 served as the reference for downstream coordinate-based genomic analyses, with repeat annotations, sequence searches and exact motif censuses restricted to its contig inventory before aggregation.

Conserved gene-space recovery was assessed using BUSCO v5.4.3 **(Manni et al. 2021)** with the embryophyta_odb10 and liliopsida_odb10 lineage datasets (10 September 2020 release). Genome-mode analyses used MetaEuk **(Levy Karin et al. 2020)** with a maximum intron parameter of 90 kb and a maximum sequence length of 120 kb. Protein-mode analyses assessed 51,002 predicted proteins comprising 11,884,102 amino-acid residues. BUSCO group assignments were reconciled between genome and protein modes separately for embryophyta_odb10 and liliopsida_odb10. Retention of genome-mode hits in the CoGe subset was determined by contig identity rather than by a separate BUSCO run. Assembly composition, contiguity and BUSCO results were used to summarize assembly quality.

### Genome-wide repeat annotation

Repetitive DNA in the full Flye assembly was annotated using Earl Grey **(Baril et al. 2024)** with default settings. The pipeline combines de novo repeat-family discovery using RepeatModeler2 **(Flynn et al. 2020)** with iterative consensus refinement through BLAST-based identification, extraction, alignment and trimming (BEAT). The workflow incorporates LTR retrotransposon identification using LTR_FINDER, genome-wide repeat annotation using RepeatMasker, and post-processing involving RepeatCraft to consolidate fragmented annotations and subsequent overlap resolution. The resulting repeat consensus library and genomic annotations were used to characterize repeat abundance, distribution and molecular organization. For the full-assembly family-level summary, terminal numerical instance identifiers preceding the classification delimiter were removed while retaining family identifiers and classifications. All repeat annotations on CoGe reference genome contigs were grouped by repeat-family identifier and classification. Annotated lengths, annotation counts and segment-length distributions were calculated directly from the retained coordinates. Overlapping intervals were merged separately by family, classification and across all repeats.

Repeat coordinates were represented as zero-based half-open intervals. We distinguished summed annotation length from nonredundant genomic coverage, using the full assembly length (19,212,224,477 bp) for full-assembly summed annotation lengths and the CoGe assembly length (19,039,288,796 bp) for coordinate-restricted CoGe estimates. Class-specific and family-specific unions can overlap and are not additive.

### Telomeric motif distribution and tandem arrays

The distribution of canonical Arabidopsis-type telomeric repeats was quantified throughout the full Flye assembly using the search module of TIDK v0.2.65 (Brown et al. 2025), specifying the heptamer TTTAGGG and retaining the default window size of 10,000 bp. TIDK counted exact, nonoverlapping occurrences of the specified motif and its reverse complement (CCCTAAA) separately in consecutive, nonoverlapping windows, including shorter final windows. The two orientation-specific counts were summed for each window. Thus, counts represent individual complete heptamer occurrences, irrespective of their tandem organization, rather than the number of tandem arrays or the length of telomeric DNA. For downstream analyses, the original output was restricted to the CoGe 69464 contig inventory, and physical window coordinates were reconciled with the FASTA index.

For visualization, contigs represented by at least 50 TIDK windows were ranked by their maximum window count, and the 50 highest-ranked contigs were selected. Source-window indices i (zero-based) were projected onto 100 relative-position bins using NumPy np.rint((i/(n−1))*99), where n is the number of windows on the contig. The maximum count among source windows mapping to each bin was retained, and unmapped bins were assigned zero. For each contig, motif counts were scaled relative to the median and 90th percentile of its 80 internal bins, with the 99th percentile specified as a fallback upper scaling reference. Scaled values were clipped to the interval 0–3, and positive internal values at or above their within-contig 98th percentile (Q0.98) were retained. Raw counts in the outer ten bins at each end were displayed separately using a power scale. Contigs were ordered for display by their maximum internal motif count. Sensitivity to alternative quantile thresholds (Q0.95, Q0.97 and Q0.99) was examined. Relative-position normalization and quantile filtering were used for visualization and candidate identification; statistical inference was based on physical source windows. Further computational details are provided in Supplementary File S1, section 4.2.

Window midpoint positions defined terminal zones (the outer 10% at each end) and the internal 80% of each contig. Absolute motif-count thresholds of 10, 25, 50 and 100 were evaluated using 9,999 within-contig circular shifts, 3,000 contig bootstrap resamples and Holm correction across eight primary tests. Shorter contigs were examined separately by length class.

An independent sequence census counted exact heptamers and maximal uninterrupted same-orientation tandem arrays across entire contigs. Whole-contig arrays could cross window boundaries, whereas window motif counts included only complete heptamers within the window. Arrays were intersected with the physical windows and repeat annotations. Terminal-zone widths of 5%, 10% and 20% at each end were evaluated for complete windows using 49,999 within-contig randomizations, 5,000 contig bootstrap resamples and Holm correction across 12 tests. Targeted sequence extraction also included high-count windows, matched controls and stratified samples of shorter contigs, with sampling strata defined by contig length, relative position, window completeness and motif count.

### Repeat-family sequence architecture

Selected abundant or telomeric motif-associated repeat families were characterized using their consensus sequences and genomic sequence extracts. Tandem periodicity was assessed by lag-specific nucleotide identity in the consensus and in sampled genomic windows at least 5 kb long with at least 95% coverage by the focal repeat family. Seeded local alignments were used to identify elementary repeat units and monomer-like segments, and sequence identity was compared between adjacent monomers and those separated by two repeat-unit positions. Stop-free segments of at least 40 amino acids identified by six-frame translation were screened for coding homology against named repeat consensuses in the Earl Grey library, including representatives of the Chlamys clade of Penelope-like retroelements **(Craig et al. 2021)**, using low-complexity masking and local amino acid alignments. To investigate possible sequence homology with the previously characterized *Paphiopedilum* satellite SatA, we compared the published SatA-specific FISH oligonucleotide and PCR primer sequences **(Lee et al. 2018)** with the repeat consensus and recovered monomer sequences. The local alignment score of the FISH oligonucleotide against the consensus was evaluated against a null distribution generated from 999 nucleotide-composition-preserving randomizations of the oligonucleotide sequence. Maximal uninterrupted telomeric arrays of at least five copies were intersected with the merged annotation intervals of the focal telomere-associated repeat family. Exact window-level motif densities were calculated by family coverage. The original stratified probability sample of genomic windows, defined by contig length, relative position, window completeness and motif count, was used for a design-based estimate of the total number of exact telomeric motifs contained within annotated family intervals in CoGe. The original inclusion probabilities were retained and contributions from omitted contigs set to zero. This Horvitz–Thompson domain estimate was divided by the exact CoGe in-window motif count. Motif containment was determined directly from individual motif coordinates.

To examine LTR-like sequence organization, genomic regions containing near-full-length repeat annotations were screened for paired direct repeats in the same orientation using non-low-complexity 13-mer seeds and local affine-gap alignments. Candidate direct repeats were required to span at least 500 bp at ≥75% identity, with pairs separated by 10–60 kb. Internal sequence homology to the repeat consensus was required to extend over at least 1,500 bp at ≥75% identity in the corresponding orientation. Six-frame translations were examined for coding-like segments and interruptions. These targeted analyses were designed to characterize the molecular architecture of individual repeat copies rather than to estimate their genome-wide structural frequencies.

### Ribosomal DNA sequence organization and repeat neighborhoods

External 5S, 18S, 5.8S and 25S sequences and native sequence seeds were used in staged BLAST searches against the source assembly, retaining alignments on CoGe contigs. The query set included externally sourced ribosomal DNA sequences from Arabidopsis (GenBank M65137.1, X16077.1 and X52320.1; RefSeq NR_139969.1), *Phalaenopsis japonica* (MN221419), and *Paphiopedilum gigantifolium* (EF156103 and previously published 5S-NTS sequences; (Lan and Albert 2011)), together with reconstructed repeat units and fragment-associated structural intervals derived from the *P. gigantifolium* assembly. Alignments were filtered and redundant hits collapsed by query family and genomic overlap; the resulting representatives were treated as alignment intervals rather than gene counts. Distances between consecutive nonoverlapping same-strand 5S-like hits were calculated both by query and after redundancy reduction. Anchor-to-anchor sequences were extracted and oriented for comparison with a native 5S repeat reference. A stratified probability sample with inclusion weights and a separate targeted sample were used to characterize repeat-unit variation. Targeted 5S-associated sequences were also compared with 17 published Cassandra references; retained alignments were mapped to their CoGe target contigs.

Linked 45S intervals were defined by near-full 18S, 5.8S and 25S alignments in the expected order on the same strand, with intervening distances no greater than 1,500 bp. Coverage of structural queries was calculated from the union of aligned intervals. Local associations between rDNA-like fragments and telomeric motifs were evaluated using oriented 5-kb flanks and matched 10-kb windows. Windows were matched within contigs using GC-content and nearest-contig-end distance, with tolerances of 0.025 and 100 kb, respectively; contrasts were aggregated by contig. Exceptional fragment-associated intervals were also excluded in sensitivity analyses. Native rDNA repeat-unit sequences and extended fragment-associated sequences were compared with the deduplicated Earl Grey consensus library using shared exact 15-mers followed by local alignments in both orientations. Seed-guided cyclic rotation of consensus representations was used where appropriate to evaluate sequence correspondence across consensus boundaries. Alignments were cross-checked against independent repeat GFF intervals.

Spatial relationships among focal satellite-like, telomeric and rDNA-associated repeat families were examined by intersecting their nonredundant annotation intervals, exact tandem telomeric arrays and nonredundant rDNA-hit midpoints. Repeat coverage in exterior bands (0–1 and 1–10 kb from merged focal-family boundaries) was compared with sequence outside the focal family on the same contigs. Whole-contig comparisons were used as sensitivity analyses. Coverage ratios and differences were evaluated using 1,999 contig bootstrap resamples. Motif counts were additionally compared between near and distant complete exterior windows excluding the focal telomere-associated family.

Selected repeat junctions were independently extracted from the indexed assembly. For each junction, 350 bp of each annotated flank was aligned locally in both orientations to the expected repeat consensuses (match +2, mismatch −3, gap opening −5, gap extension −1). A junction was supported when each expected alignment spanned at least 70% of the query at ≥70% identity including gaps, with a score at least 50 above the alternative family; stricter criteria were 80%, 75% and 100, respectively. The selected junctions were used to examine local sequence organization rather than to estimate genome-wide junction frequencies.

### Gene prediction and annotation assessment

Homology-based gene prediction used GeMoMa v1.9 (Keilwagen et al. 2016, 2018) with evidence from Arabidopsis and several orchid species. CDSs of Arabidopsis, *Apostasia* and *Vanilla* (genome IDs 16911, 59995 and 62196, respectively) were obtained from CoGe. The *Mexipedium* and *Phragmipedium kovachii* data are unpublished, from the lab of the senior author. The four remaining reference taxa were represented by publicly available transcriptome-derived CDSs. GeMoMa used homology-only prediction with synteny enabled and a 15,000-bp intron-search parameter; this setting is not a hard upper limit on gaps between CDSs in the resulting annotation. The *Mexipedium* reference annotation was generated with Helixer **(Stiehler et al. 2021)**. For the transcriptome-derived reference taxa, the public RNA-seq runs were SRR6127587 (*Cypripedium acaule*), SRR6127593 (*Paphiopedilum callosum*), SRR6127594 (*Phragmipedium lindleyanum*) and SRR6127595 (*Selenipedium aequinoctiale*). Reads were trimmed with Trimmomatic **(Bolger et al. 2014)** using TruSeq3-PE.fa:2:30:10, LEADING:3, TRAILING:3, SLIDINGWINDOW:4:10 and MINLEN:20. The transcriptome preparation workflow used Trinity v2.8.5 **(Haas et al. 2013)**, with the trimmed mate files supplied to the single-read input option, and TransDecoder v5.5.0 (https://github.com/TransDecoder/TransDecoder) to identify candidate coding sequences. For coding-sequence prediction, candidate ORFs were searched against Swiss-Prot (UniProt Consortium 2023) using BLASTP (BLAST+ v2.12.0; **(Camacho et al. 2009)**; E-value threshold 10⁻⁵, maximum one target per query) and against Pfam-A **(Mistry et al. 2021)** using HMMER v3.3.2 (Eddy 2011); the resulting similarity and domain hits were supplied to TransDecoder.Predict.

Gene-space analyses used the CoGe 69464 CDS annotation (dataset 157019), uploaded there as *Paphiopedilum*_gigantifolium_3_00_isofree_renamed.gff3. Its 124,082 CDS features were grouped by parent alias into 51,002 coding models (the CoGe record separately reports 50,997 gene features). The strict translated comparative set of 50,995 models is distinct from the 51,002-protein input to the historical BUSCO runs.

### Conserved gene reconstruction and predicted introns

Complete single-copy genome-mode BUSCO hits were matched to MetaEuk predictions by contig, strand and reported boundaries, allowing a one-base boundary discrepancy. Unmatched or ambiguous records were excluded. Predicted inter-exon gaps were measured between consecutive explicit coding-segment coordinates. Because MetaEuk does not require splice-site signatures **(Levy Karin et al. 2020)**, these gaps were treated as putative introns rather than experimentally validated introns. Strand-oriented boundary dinucleotides and archived CDS translations were checked against independently extracted genomic sequences. Analyses were repeated for gaps with canonical GT–AG boundaries and for the combined GT–AG, GC–AG and AT–AC subset.

For each gap, a predicted coding flank was considered supported when an annotation model recovered at least 50% of the segment. A bridge required one model supporting both flanks; complementary predictions required distinct nonoverlapping models supporting the two flanks without a bridge. Recovery was assessed using same-strand CDS overlap. Locus-level logistic models evaluated associations of maximum gap length with protein-mode BUSCO failure and split-model status, adjusting for protein length, exon number, contig length and distance from the nearest contig end. Contig-clustered sandwich standard errors were used, with conservative Holm adjustment across the family of related tests.

Gap-level comparisons distinguished gaps of at most 15 kb from longer gaps, corresponding to the intron parameter configuration used with GeMoMa. The junction counts were independently summarized at 50% flank recovery and for canonical GT–AG boundaries; an alternative bridge definition required coding coverage immediately adjacent to both boundaries. The two BUSCO reference datasets were analyzed separately because they contain overlapping sets of conserved genes. The Embryophyta dataset is shown in the main gene-reconstruction plot; the Liliopsida results are reported in the supplementary tables and accompanying analyses.

### Sequence composition and repeat content of predicted introns

Predicted coding-segment gaps were deduplicated across BUSCO lineage datasets by exact genomic coordinates. For each interval, up to three same-length controls were sampled from eligible positions within 100 kb on the same contig, excluding predicted BUSCO model envelopes. Thus, the controls are nearby stretches of DNA of the same length, sampled outside the predicted BUSCO gene-model spans; they are not necessarily intergenic. Exact sequence extracts, including all gap and control intervals used in the analysis, were retained.

We counted nucleotide and overlapping dinucleotide frequencies, exact telomeric motifs and uninterrupted motif arrays, and calculated Shannon entropy and conditional dinucleotide entropy. CpG observed/expected was calculated as f(CG)/[f(C)f(G)]. Standardized central 1,024-bp tiles were used to quantify canonical 5-, 8- and 15-mer diversity, recurrent-word fractions and lag-specific nucleotide identity (lags 1–64 and selected longer lags). Short exact periodic tracts were evaluated over periods of 1–12 bp, requiring at least three units.

Control measurements were averaged within gaps, and gap contrasts within contigs, with contigs weighted equally. Pointwise 95% percentile intervals were estimated from 5,000 contig bootstrap resamples. Holm-adjusted sign tests evaluated contrasts across 120 combinations of metrics, length cutoffs and boundary classes. Within-locus contrasts were calculated separately for each BUSCO lineage. Exact canonical 15- and 21-mer set Jaccard networks were constructed from one matched gap/control tile pair per contig in each of 200 draws. Paired label swaps (9,999, first draw) assessed endpoint-count contrasts at Jaccard thresholds of 0.10, 0.20 and 0.50, with Holm correction across six tests. Largest-component exclusion assessed sensitivity to clustered sequences. Single-control, approximate-sketch, GC-adjusted and narrow-bandwidth analyses were retained as sensitivity comparisons.

For matched long gaps and their controls, repeat coverage was calculated from the union of annotated intervals separately by class and family and across all repeats. Contrasts were averaged within gaps and contigs as above, with 5,000 contig bootstrap resamples. Individual family comparisons used Holm correction across observed labels and a sign-flip maximum-statistic sensitivity analysis. The consensuses of selected enriched families were compared by nucleotide alignment, terminal-repeat alignment and six-frame translation. Central tiles were also partitioned into annotated and unannotated sequence to examine composition contrasts within these categories.

### Telomeric motifs in relation to coding regions

CDS overlap and distance to gene-model spans were calculated for physical telomeric-motif windows. Gene spans were reconstructed from grouped CDS intervals where necessary. Overlap was calculated from the CDS union across both strands; distances were the minimum intervening base counts to CDS intervals or gene-model spans on the same contig, with zero assigned to overlapping or directly abutting features. Distance was undefined on contigs lacking the corresponding feature.

For inference, relative-position bin maxima were traced back to their physical source windows, including tied maxima. Internal complete windows were also evaluated independently at the absolute motif thresholds described above. Noncandidate complete windows in the same contig and midpoint decile served as controls. Contrasts were weighted equally across informative contigs. Within-stratum circular shifts, contig bootstrap intervals and conservative Holm–Bonferroni adjustment across 80 related tests were used to evaluate context associations.

### Self-synteny and synonymous divergence

A CoGe SynMap self-comparison **(Tang et al. 2011; Albert and Krabbenhoft 2023)** for *P. gigantifolium* was analyzed to examine associations of telomeric motifs with detectable duplicated coding regions. Numeric CDS-feature identifiers were reconciled with annotated segments, contigs, strands and parent models. Reciprocal and repeated matches were collapsed to unordered feature pairs. Multiple feature matches between the same parent models were grouped. Partial coding segments were eligible as anchors at all annotated lengths.

Synonymous divergence (Ks) estimates, including zero, were retained, and parent-model summaries used medians of feature-pair medians. Sensitivity to divergent pairs was assessed by excluding pairs with any Ks value greater than 2, with alternative upper cutoffs of 1, 3, 5 and 10. The archived estimates were analyzed as supplied, without re-estimating Ks from the original alignments.

Complete 10-kb windows overlapping the union of matched CDS intervals were compared with windows outside that union, using equal-contig-weighted contrasts, 3,000 contig bootstrap resamples, 9,999 circular shifts and Holm correction across 45 tests. Sensitivity analyses restricted comparisons to internal windows containing CDSs and accounted for relative contig position, log(1 + CDS bp) and contig fixed effects. To examine associations at a broader genomic scale, the analyses were also performed using the full genomic spans of reported syntenic blocks rather than just their coding anchors. Reported block support was examined at feature and parent-model levels; the multi-parent criterion required at least three distinct parent models on each side of a block.

### Computational reproducibility and AI assistance

Computational analyses were implemented primarily in Python using custom scripts for genomic sequence analysis, coordinate reconciliation, statistical testing and visualization. Numerical results were validated through independent parsing of source files, recalculation of summary statistics, reconciliation of genomic coordinates and cross-checking of reported values against underlying datasets. Statistical robustness was evaluated, where appropriate, through alternative analytical thresholds, matched-control comparisons, resampling procedures and sensitivity analyses. Detailed computational methods, software parameters, reference sequences, sampling designs, intermediate datasets, numerical results and figure-generation scripts are provided in the supplementary materials and associated reproducibility archive. Generative artificial intelligence (ChatGPT, OpenAI) assisted with computational workflow development, implementation and debugging of analytical scripts, statistical analysis, data visualization, interpretation of results and manuscript preparation. The authors directed the scientific investigations, evaluated the analytical approaches and biological interpretations, reviewed the resulting outputs, and assume full responsibility for the accuracy, reproducibility and conclusions of the study.

## Results

### Variation in chromosomal telomeric-repeat distribution across taxonomic sections

#### Section Parvisepalum

Section *Parvisepalum* (all species of which are 2*n* = 26) represents the sister lineage to all other species of *Paphiopedilum*. All six species of *Parvisepalum* studied show a considerable number of interstitial telomeric repeat (ITR) signals, including both small dot-like signals and strong band-like signals (Figure 1). Most of the dot-like signals were found in centromeric regions, whereas band-like signals were located in pericentromeric regions, the latter in some cases almost covering the entire chromosome arms. The most extensive distribution was observed in *Paphiopedilum micranthum*, which has four band-like signals and numerous ITRs on every chromosome (Figure 1A). Similar patterns were observed in *P. malipoense*, *P. emersonii*, and *P. hangianum*, but two to four chromosomes in these species lacked ITRs altogether. However, *P. armeniacum* shows many fewer ITRs and only two band-like signals. Interestingly, in *P. delenatii* there are twelve chromosomes harboring band-like signals, but no dot-like ITR signals were observed. Thus, despite a shared chromosome number, the species differ substantially in the extent and organization of telomeric repeats near centromeres.

**Figure 1.**
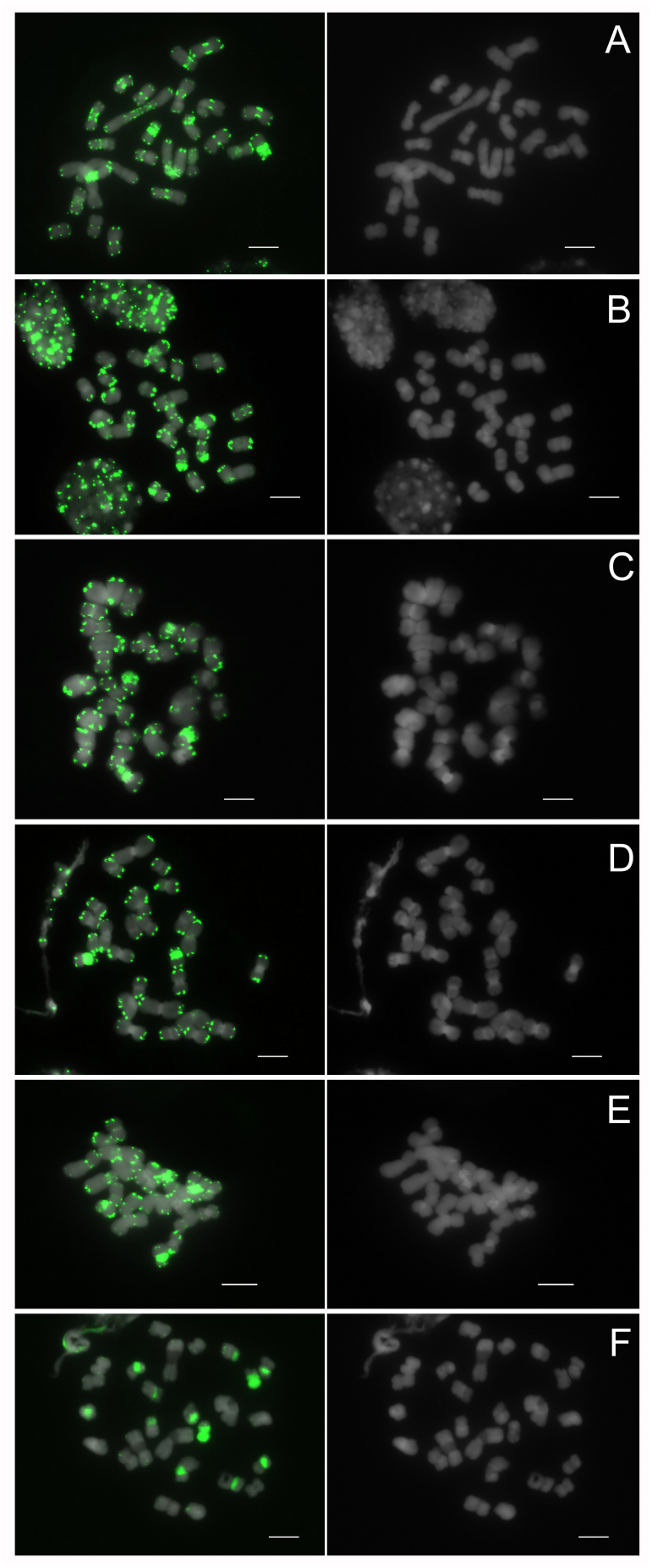
Centromeric and pericentromeric telomeric-repeat accumulation in the early-diverging section *Parvisepalum* of *Paphiopedilum*. The images show fluorescence in situ hybridization (FISH) of telomeric sequences on metaphase chromosomes. (A) *Paphiopedilum micranthum*, (B) *P. malipoense*, (C) *P. emersonii*, (D) *P. armeniacum*, (E) *P. hangianum*, (F) *P. delenatii*. Telomeric sequences (green) were detected using FISH; chromosomes were counterstained with DAPI (gray). Scale bars = 10 µm. Paired panels show the telomeric-probe/DAPI overlay and DAPI-only image. Centromeric dots and extensive pericentromeric bands distinguish this early-branching section.

#### Section Concoloria

Based on current phylogenetic information, after the branching off of *Parvisepalum*, section *Concoloria* (all 2*n* = 26) is the sister group of the remaining *Paphiopedilum* species. Both species of section *Concoloria* studied, *P. niveum* and *P. bellatulum*, display dot-like signals on the chromosome termini, representing a conventional telomere localization pattern, and no ITRs were observed (Figure 2). Neither species shows the extensive centromeric or pericentromeric signals characteristic of *Parvisepalum*.

**Figure 2.**
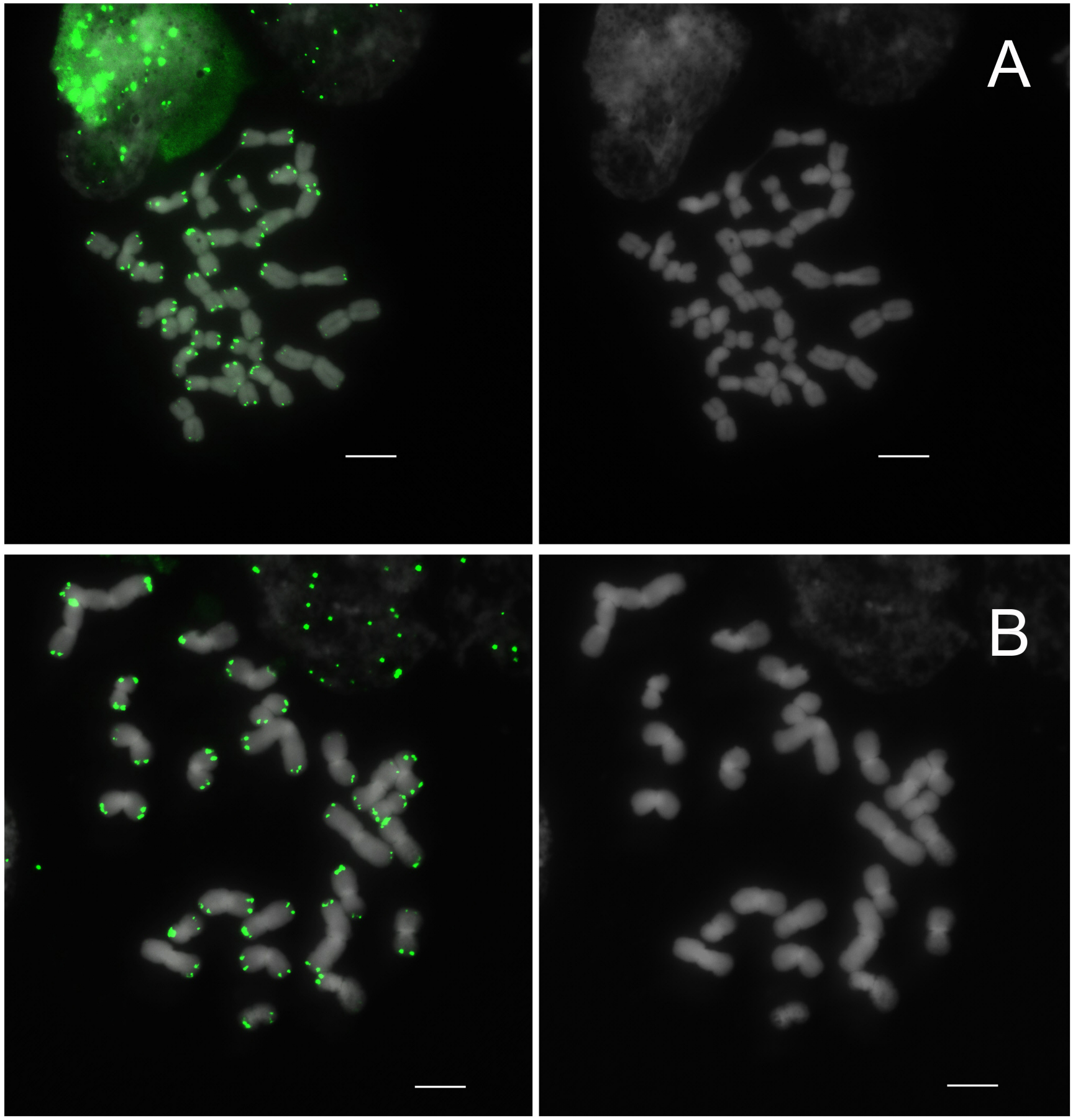
Conventional terminal telomeric-repeat localization in *Paphiopedilum* section *Concoloria*. The images show fluorescence in situ hybridization (FISH) of telomeric sequences on metaphase chromosomes. (A) *Paphiopedilum niveum*, (B) *P. bellatulum*. Telomeric sequences are shown in green; chromosomes were counterstained with DAPI (gray). Scale bars = 10 µm. Paired panels show the telomeric-probe/DAPI overlay and DAPI-only image. Signals are restricted to chromosome termini in both species.

#### Section Cochlopetalum

As in section *Concoloria*, in section *Cochlopetalum* (where a dysploid series occurs (Karasawa 1979)), only conventional telomere localization patterns were observed in all five species studied (Figure 3). The five species have chromosome numbers of 2*n* = 32 or 34 (Table 1), showing that increased chromosome number is not necessarily accompanied by detectable interstitial telomeric repeats.

**Figure 3.**
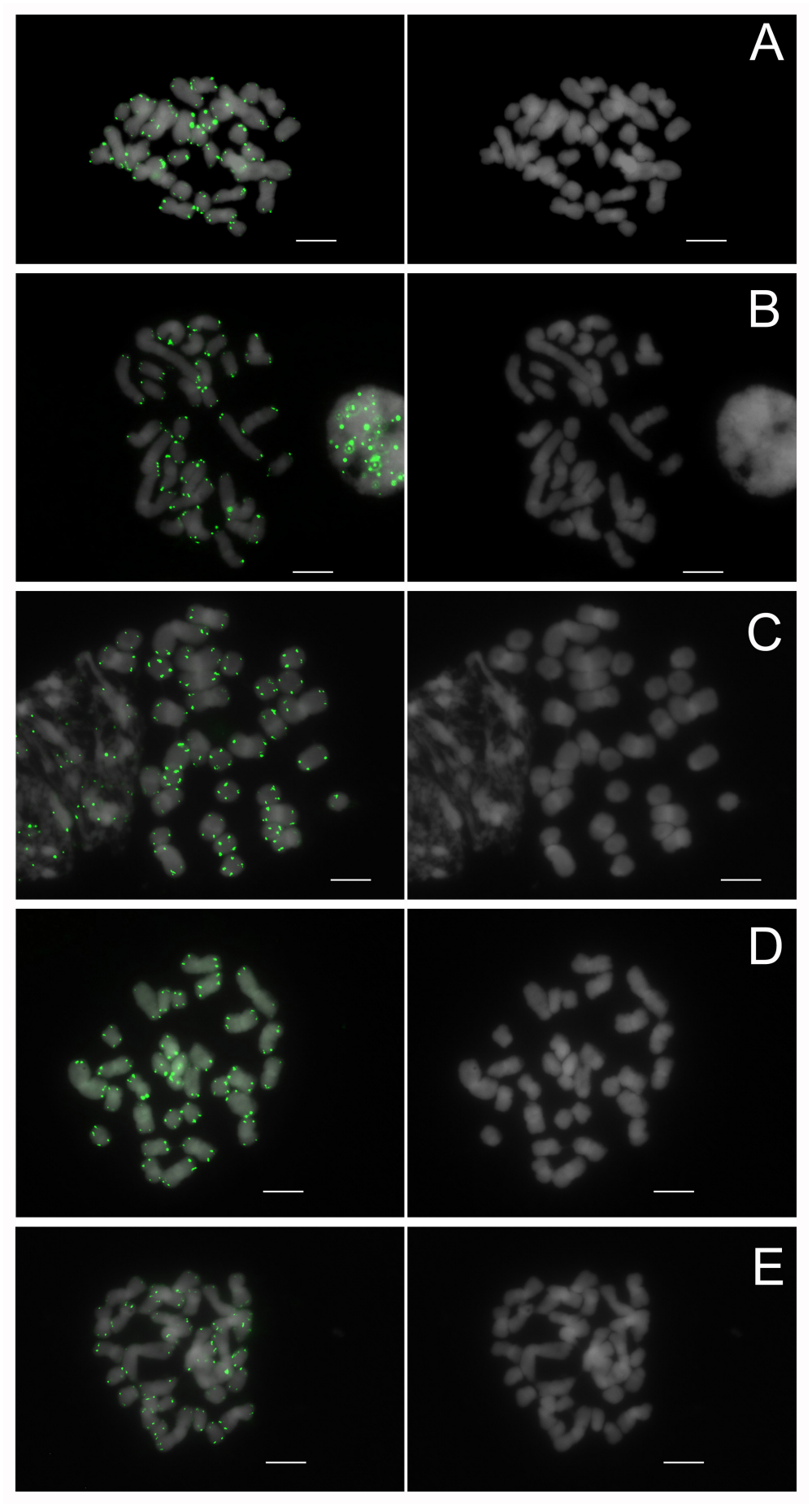
Dysploid chromosomes with conventional terminal telomeric signals in *Paphiopedilum* section *Cochlopetalum*. The images show fluorescence in situ hybridization (FISH) of telomeric sequences on metaphase chromosomes. (A) *Paphiopedilum liemianum*, (B) *P. moquetteanum*, (C) *P. victoria-regina*, (D) *P. primulinum*, (E) *P. victoria-mariae*. Telomeric sequences are shown in green; chromosomes were counterstained with DAPI (gray). Scale bars = 10 µm. Paired panels show the telomeric-probe/DAPI overlay and DAPI-only image. The sampled dysploid species exhibit terminal signals.

**Table 1.** *Paphiopedilum* species studied, chromosome numbers, and telomeric repeat distribution types. Ordinary diploid chromosome numbers are given; for *P. henryanum*, +2? denotes two putative supernumerary elements, not confirmed B chromosomes.

| **Taxon** | **Diploid Chromosome Number** | **Telomere Distribution Types** |
|---|---|---|
| ***Paphiopedilum*** |  |  |
| **Subg. *Parvisepalum*** |  |  |
| **Sect. *Parvisepalum*** |  |  |
| ***armeniacum*** | 26 | I, II, V |
| ***delenatii*** | 26 | I, IV, V, VI |
| ***emersonii*** | 26 | I, II, III, V |
| ***hangianum*** | 26 | I, II, III, V |
| ***malipoense*** | 26 | I, II, III, V |
| ***micranthum*** | 26 | I, II, III, V |
| **Subg. *Brachypetalum*** |  |  |
| **Sect. *Concoloria*** |  |  |
| ***bellatulum*** | 26 | I |
| ***niveum*** | 26 | I |
| **Subg. *Paphiopedilum*** |  |  |
| **Sect. *Cochlopetalum*** |  |  |
| ***liemianum*** | 32 | I |
| ***moquetteanum*** | **34** | I |
| ***primulinum*** | 32 | I |
| ***victoria-mariae*** | 34 | I |
| victoria-regina | 34 | I |
| **Sect. *Paphiopedilum*** |  |  |
| ***druryi*** | 30 | I |
| ***fairrieanum*** | 26 | I, VIII, IX |
| ***henryanum*** | **26 (+2?)** | I, VII |
| ***hirsutissimum*** | 26 | I |
| ***tigrinum*** | 26 | I, IV, V, VIII, X |
| ***villosum*** | 26 | I |
| **Sect. *Coryopedilum*** |  |  |
| ***adductum*** | 26 | I, IX, X, XI, XII |
| ***gigantifolium*** | 26 | I, IX, X, XI, XII |
| ***glanduliferum*** | 26 | I |
| ***kolopakingii*** | 26 | I |
| ***randsii*** | 26 | I, IX, X, XI, XII |
| ***rothschildianum*** | 26 | I |
| ***sanderianum*** | 26 | I |
| ***stonei*** | 26 | I |
| ***supardii*** | 26 | I, IX, X, XI, XII |
| **Sect. *Pardalopetalum*** |  |  |
| ***dianthum*** | 26 | I, IX, X, XI |
| ***haynaldianum*** | 26 | I, X |
| ***parishii*** | 26 | I, IX, X, XI |
| **Sect. *Barbata*** |  |  |
| ***acmodontum*** | 38 | I |
| ***curtisii*** | 36 | I |
| ***callosum*** | 32 | I |
| ***dayanum*** | 36 | I |
| ***hennisianum*** | 34 | I |
| ***purpuratum*** | 40 | I |
| ***sangii*** | 28 | I |
| ***sukhakulii*** | 40 | I |
| ***venustum*** | 40 | I |
| ***wardii*** | 42 | I, IX, X |

#### Section Paphiopedilum

Diverse telomeric distribution patterns were observed in section *Paphiopedilum* (mostly 2*n* = 26, with *P. druryi* having 2*n* = 30 in Table 1) (Figure 4). In *Paphiopedilum druryi*, *P. hirsutissimum*, and *P. villosum*, no ectopic telomeric signals were detected. In contrast, in *P. tigrinum*, fourteen band-like signals (one band on each of fourteen chromosomes) were observed, located either in subtelomeric or pericentromeric regions. In *P. fairrieanum*, four weak band-like signals were detected in subtelomeric regions. Notably, apparently broken chromosome ends lacking detectable telomeric repeats were observed in *P. henryanum* (Figure 4A, arrowheads); this state was observed in four independent cells. This section therefore encompasses conventional terminal signals, ectopic telomeric signals in different chromosomal regions, and chromosome ends lacking detectable signals.

**Figure 4.**
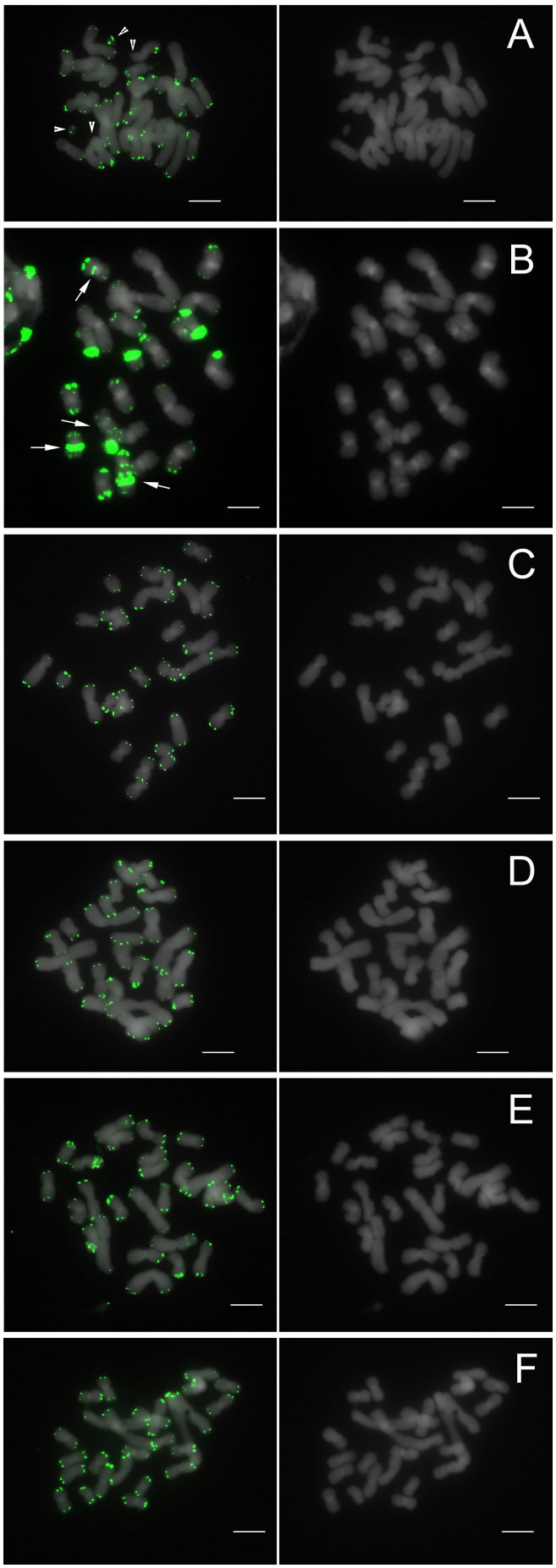
Contrasting patterns of chromosome remodeling in *Paphiopedilum* section *Paphiopedilum*. The images show fluorescence in situ hybridization (FISH) of telomeric sequences on metaphase chromosomes. (A) *Paphiopedilum henryanum*, (B) *P. tigrinum*, (C) *P. druryi*, (D) *P. hirsutissimum*, (E) *P. fairrieanum*, (F) *P. villosum*. Arrows indicate pericentromeric or centromeric interstitial telomeric repeats (ITRs) in *P. tigrinum*. Arrowheads indicate chromosome ends lacking detectable telomeric signals in *P. henryanum*. Scale bars = 10 µm. Telomeric-probe signals are green and DAPI-counterstained chromosomes are gray; paired images show the overlay and DAPI-only view. The absence of a detectable signal defines the Type VII phenotype.

#### Sections Coryopedilum and Pardalopetalum

In sections *Coryopedilum* (Figure 5) and *Pardalopetalum* (Figure 6), both characterized by 2*n* = 26, the conventional telomere distribution pattern was observed in five species, whereas numerous strong band-like signals, all located in telomeric and subtelomeric regions, were present in the remaining seven species studied. The number of chromosomes harboring ectopic signals varies from eight in *Paphiopedilum haynaldianum* to sixteen in *P. dianthum*, *P. adductum*, and *P. supardii*. On some chromosomes, the large subtelomeric bands are clearly separated from the terminal signals (Figures 5, 6), demonstrating that the large signals are not simply enlarged terminal telomeres.

**Figure 5.**
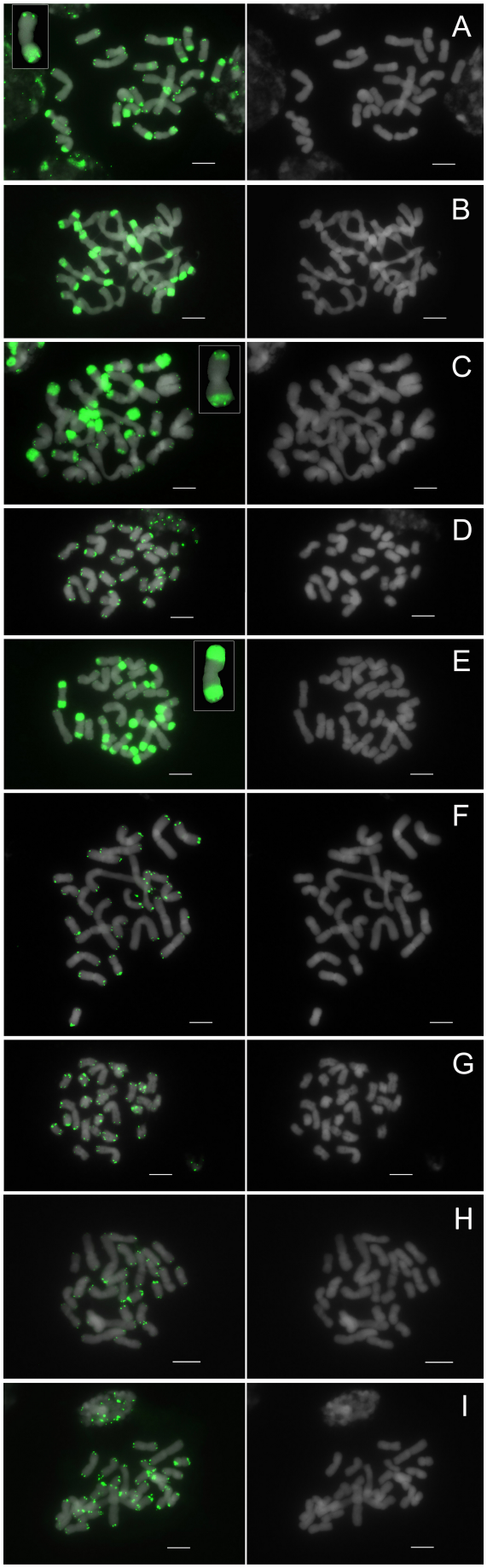
Subtelomeric repeat proliferation in *Paphiopedilum* section *Coryopedilum*. The images show fluorescence in situ hybridization (FISH) of telomeric sequences on metaphase chromosomes. (A) *Paphiopedilum randsii*, (B) *P. gigantifolium*, (C) *P. adductum*, (D) *P. stonei*, (E) *P. supardii*, (F) *P. glanduliferum*, (G) *P. sanderianum*, (H) *P. kolopakingii*, (I) *P. rothschildianum*. Enlarged chromosomes in (A), (C), and (E) show representative chromosomes bearing physically separated subtelomeric telomeric bands and terminal telomeric signals. Scale bars = 10 µm. Telomeric-probe signals are green and DAPI-counterstained chromosomes are gray. Paired images show the overlay and DAPI-only view; the separated bands distinguish subtelomeric repeat accumulations from terminal signals.

**Figure 6.**
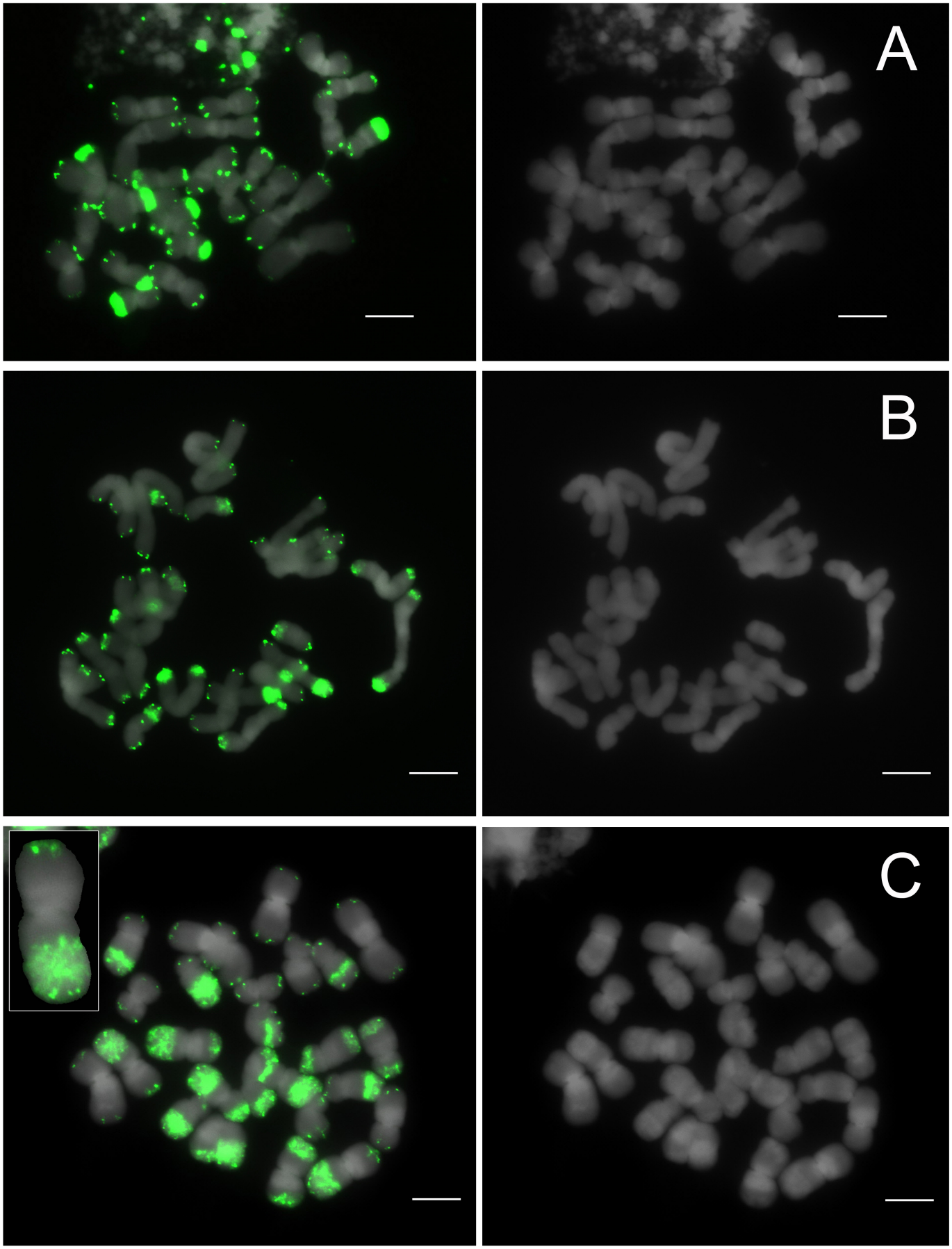
Subtelomeric repeat accumulation in *Paphiopedilum* section *Pardalopetalum*. The images show fluorescence in situ hybridization (FISH) of telomeric sequences on metaphase chromosomes. (A) *Paphiopedilum haynaldianum*, (B) *P. parishii*, (C) *P. dianthum*. The enlarged chromosome in (C) illustrates a representative chromosome bearing physically separated subtelomeric telomeric bands and terminal telomeric signals. Scale bars = 10 µm. Telomeric-probe signals are green and DAPI-counterstained chromosomes are gray; paired images show the overlay and DAPI-only view.

#### Section Barbata

All species in section *Barbata* (where a dysploid series occurs (Karasawa 1979)), except for *Paphiopedilum wardii*, exhibit the conventional terminal localization pattern (Figure 7). In *P. wardii*, eight chromosomes harbor strong band-like signals in telomeric and subtelomeric regions. Subtelomeric repeat accumulation is thus exceptional among the sampled Barbata species, despite their considerable chromosome-number variation (2*n* = 28–42).

**Figure 7.**
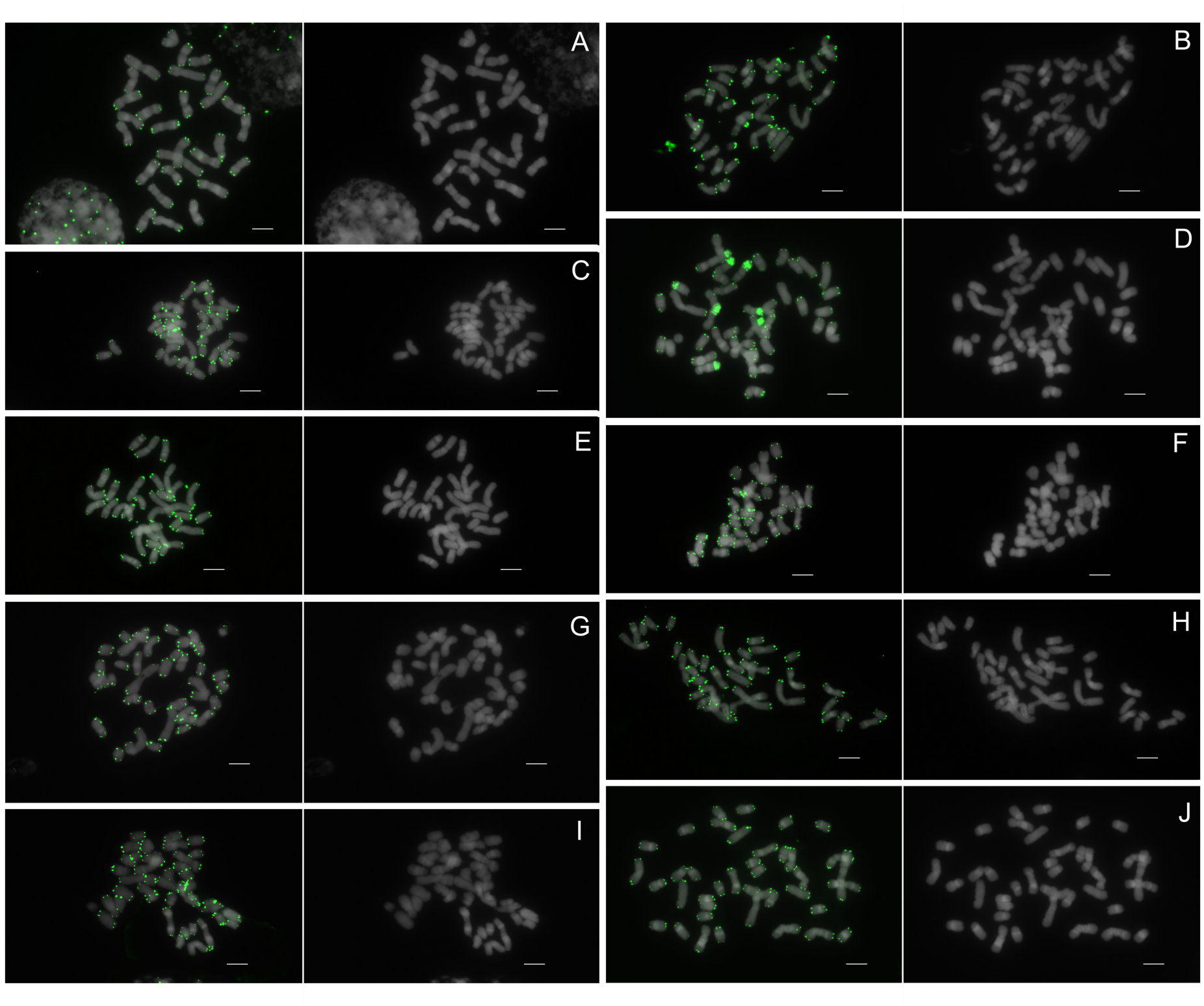
Dysploid diversification with predominantly conventional terminal signals in *Paphiopedilum* section *Barbata*. The images show fluorescence in situ hybridization (FISH) of telomeric sequences on metaphase chromosomes. (A) *Paphiopedilum sangii*, (B) *P. curtisii*, (C) *P. purpuratum*, (D) *P. wardii*, (E) *P. callosum*, (F) *P. hennisianum*, (G) *P. dayanum*, (H) *P. acmodontum*, (I) *P. venustum*, (J) *P. sukhakulii*. Telomeric sequences are shown in green; chromosomes were counterstained with DAPI (gray). Scale bars = 10 µm. Paired panels show the telomeric-probe/DAPI overlay and DAPI-only image. The exceptional subtelomeric bands of P. *wardii* contrast with conventional terminal signals in the other sampled species.

### Chromosomal telomeric-repeat phenotypes and their relationship to chromosome number

According to the positions and relative signal strength observed in the FISH experiments, the general distribution patterns of telomeric repeats are classified into twelve chromosomal types (Figure 8). The types exhibited in the various species are summarized in Table 1. The twelve types can be grouped by signal location: conventional terminal signals (type I), centromeric and pericentromeric signals (types II–VI), chromosome ends without detectable signals (type VII), and subtelomeric signals (types VIII–XII). The classification definitions are provided in Table 2.

**Figure 8.**
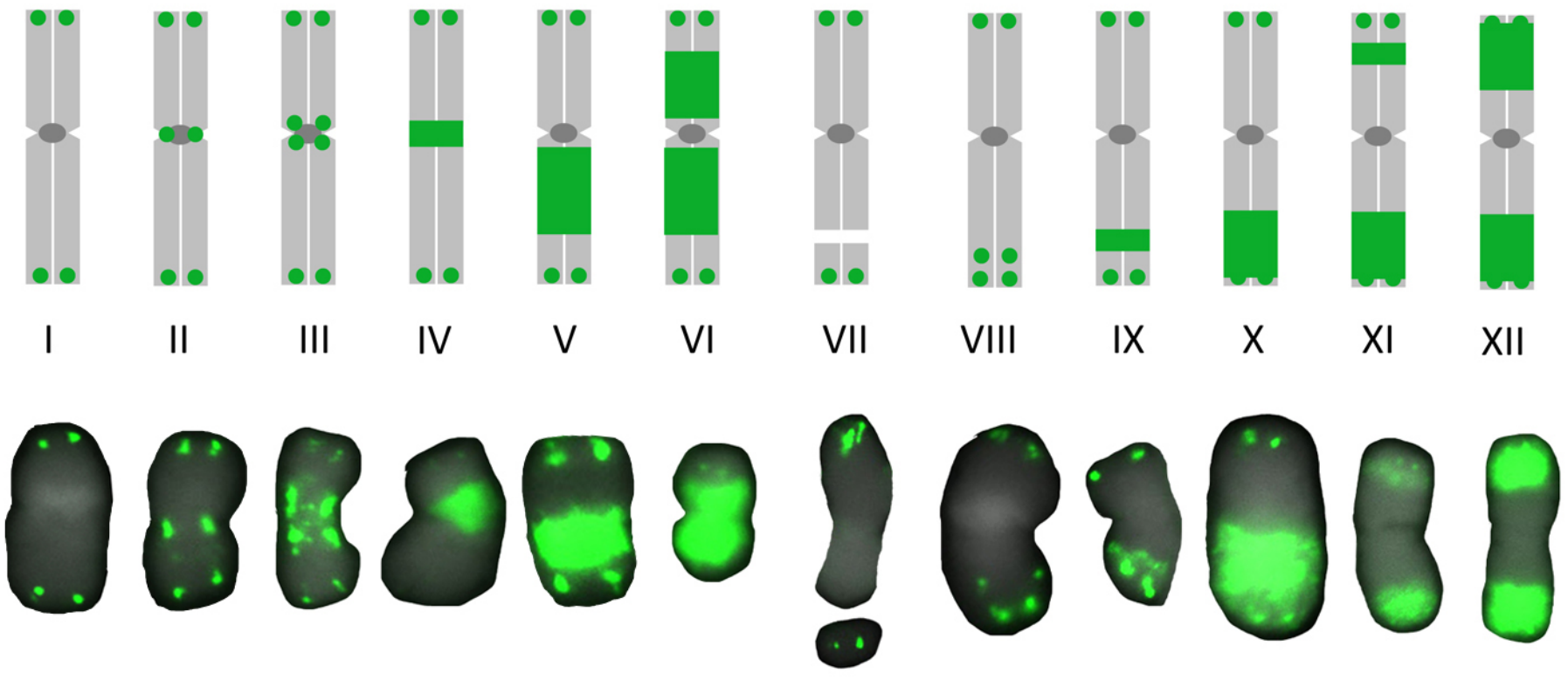
Twelve chromosomal phenotypes distinguish different modes of telomeric-repeat redistribution. Schematic chromosomes (top) and representative FISH images (bottom) illustrate the twelve patterns: I, conventional terminal; II–VI, centromeric/pericentromeric dots or bands; VII, ends lacking detectable signal; VIII–XII, subtelomeric dots or bands of varying intensity and symmetry. Green denotes telomeric sequence signal, gray denotes chromosomal DNA. Table 2 defines the individual types; Supplementary File S1 develops their proposed mechanisms. The classes describe cytological phenotypes; their proposed evolutionary transitions remain hypotheses.

**Table 2.** Chromosomal telomeric-repeat distribution classes. Proposed mechanisms of repeat seeding, amplification, persistence and loss are described in Supplementary File S1.

| **Type** | **Classification definition** |
|---|---|
| Type I | conventional chromosomes with dot-like telomeric signals at both ends |
| Type II | a single dot-like telomeric signal at the centromeric region of each sister chromatid |
| Type III | two or more discrete dot-like signals in centromeric and pericentromeric regions |
| Type IV | a band-like signal at the centromeric region |
| Type V | a strong band-like signal at the pericentromeric region |
| Type VI | two strong band-like signals in the pericentromeric regions of both arms |
| Type VII | absence of detectable telomeric signals at chromosome ends |
| Type VIII | dot-like signals in the subtelomeric region |
| Type IX | a small band-like signal in the subtelomeric region |
| Type X | a strong band-like signal in the subtelomeric region of one chromosome arm |
| Type XI | a small band-like signal at one end and a strong band-like signal at the opposite end |
| Type XII | strong band-like signals in the subtelomeric regions of both arms |

Ectopic signals occur primarily in two distinct chromosomal domains: the centromeric/pericentromeric domain, especially prominent in *Parvisepalum*, and the subtelomeric domain, especially prominent in *Coryopedilum* and *Pardalopetalum*. The contrast is striking because some of the most elaborate ITR-bearing karyotypes retain 2*n* = 26, whereas dysploid *Cochlopetalum* species exhibit only conventional terminal signals. The apparently broken ends in *P. henryanum* add a further state to this spectrum. The survey therefore separates the extent of telomeric-repeat redistribution from changes in chromosome number. Across the 41 species, seven have centromeric/pericentromeric ITRs and ten subtelomeric ITRs (one species has both). Fifteen of 25 species with baseline 2*n* = 26 versus one of 16 with other baseline numbers show ectopic signals (Table S1; Figure 9). Although these counts are descriptive given the shared evolutionary history of the species, the sectional patterns suggest that extensive telomeric-repeat amplification and redistribution can occur without changes in chromosome number, and that dysploid evolution need not leave conspicuous interstitial telomeric-repeat signatures.

**Figure 9.**
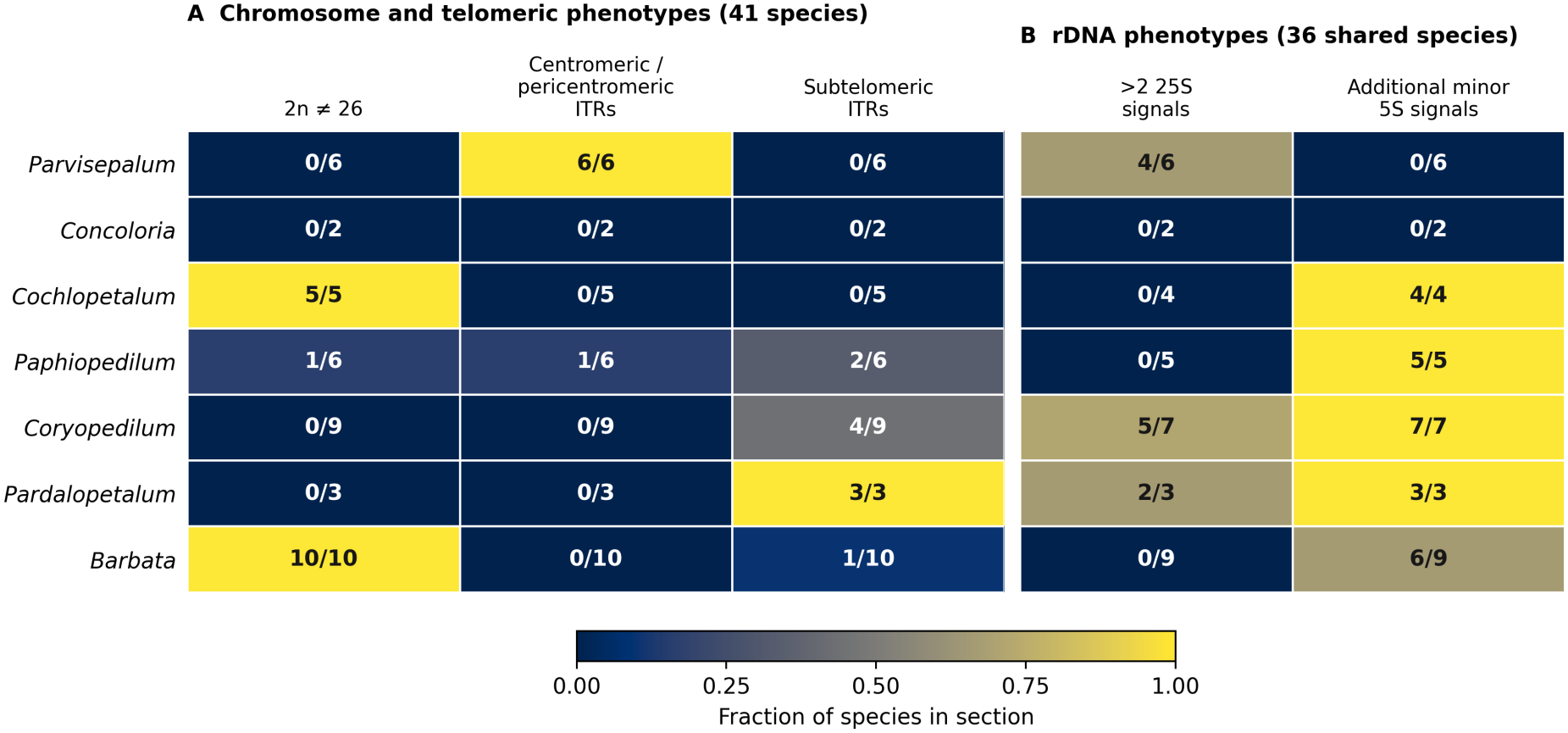
Chromosome-number variation and chromosomal repeat redistribution are partly independent across slipper orchids. (A) The fraction of species in each section with a standard diploid chromosome number other than 26, centromeric/pericentromeric interstitial telomeric repeats (ITRs), or subtelomeric ITRs, based on the 41-species telomeric FISH survey. A species can have both ITR categories; the possible additional chromosomes of *P. henryanum* are not included in the standard chromosome-number contrast. (B) The fraction of species with more than two 25S rDNA signals or with additional minor 5S rDNA signals in the 36 species shared with the published rDNA survey (Tables S2, S3). Numbers within cells give the number of species exhibiting the phenotype and the number assessed. Sectional sample sizes differ between panels. The independent FISH experiments establish species-level associations, not physical colocalization of repeats.

### Comparison with ribosomal DNA distribution

To determine whether different repetitive DNAs exhibit similar patterns of chromosomal redistribution in *Paphiopedilum*, we compared telomeric and rDNA signals in the 36 species common to both surveys. Among these species, 10 of 16 with detectable ITRs had more than two 25S rDNA signals, compared with one of 20 without ITRs (Fisher’s exact P = 0.000274; Tables S2, S3). In contrast, the mean minimum numbers of visible 5S signals were similar (14.56 and 14.05, respectively). The association between additional 25S signals and ITRs was not significant after conditioning on taxonomic section: the section-conditioned exact permutation test yielded P = 0.143 for more than two 25S signals and P = 0.086 for the 25S signal count. In *Parvisepalum*, all six species had centromeric/pericentromeric ITRs but only two subtelomeric 5S signals; in *Cochlopetalum*, all four shared species had 20–25 visible 5S signals but no detectable ITRs. In *Coryopedilum*, all four ITR-positive species had additional 25S signals, compared with one of three ITR-negative species. Two of these ITR-positive species, *P. adductum* and *P. randsii*, also possessed subtelomeric 25S signals. The contrasting repeat distributions show that extensive rDNA and telomeric-repeat remodeling can co-occur but are not obligatorily coupled. No individual chromosome-level association between ITR and rDNA signals was inferred from the separate hybridizations. The joint distribution of chromosome numbers and repeat phenotypes is summarized in Figure 9.

### A giant genome dominated by repetitive DNA

The draft genome of *Paphiopedilum gigantifolium* spans 19.21 Gb in 294,358 contigs, with a contig N50 of 249,485 bp, a contig N90 of 47,926 bp, a maximum contig length of 2.65 Mb and an overall GC content of 35.33%. Assembly characteristics are summarized in Table 3; the contiguity and composition of the CoGe subset are shown in the snail plot (Figure S1; Table S4), interpreted following established guidelines (Challis and Blaxter 2026). Despite the fragmentation of the assembly, genome-mode BUSCO recovered 76.3% and 69.9% of the conserved ortholog groups in the Embryophyta and Liliopsida datasets, respectively, as complete, compared with 46.3% and 41.0% in protein mode (Table S5). The discrepancy suggests that a substantial proportion of the conserved coding sequence is present in the assembly but is incompletely represented in the predicted proteome. The CoGe subset, comprising the 200,000 longest contigs, retains 99.10% of the assembled sequence and all contigs bearing reported genome-mode BUSCO hits. CoGe genome ID 69464 is the *P. gigantifolium* reference for subsequent coordinate-based genomic analyses (19,039,288,796 bp; N50 = 252,356 bp; GC = 35.30%). Of the full assembly, 56,999 contigs at least 100 kb long account for 15.202 Gb (79.13%). Across seven flow cells, sequencing generated 222,986,056,035 bases (222.99 Gb) in 54,817,249 reads, with a mean read length of 4,068 bp and an approximate read-count-weighted mean quality score of 11.02. The yield corresponds to 11.61-fold nominal coverage of the full Flye assembly. The pooled read N50 was 11,992 bp for the initial four flow cells and 14,868 bp for three additional flow cells (48.60 Gb; Supplementary File S1, section 3).

**Table 3.** Draft assembly and conserved-gene-space metrics. GC values are rounded to two decimals; the full-assembly value is independently confirmed by the complete sequence census; all four BUSCO runs are reported separately.

| **Metric** | **Full Flye** | **CoGe subset** |  |  |  |  |
|---|---|---|---|---|---|---|
| **Assembly span (bp)** | **19,212,224,477** | **19,039,288,796** |  |  |  |  |
| **Contigs** | **294,358** | **200,000** |  |  |  |  |
| **N50 (bp)** | **249,485** | **252,356** |  |  |  |  |
| **L50** | **22,287** | **21,942** |  |  |  |  |
| **Median (bp)** | **10,244** | **33,191** |  |  |  |  |
| **Longest (bp)** | **2,652,015** | **2,652,015** |  |  |  |  |
| **Approx. GC** | **35.33%** | **35.30%** |  |  |  |  |
| **N bases** | **0** | **0** |  |  |  |  |
| **Reported genome BUSCO hits** | **4,448** | **4,448** |  |  |  |  |
| **Lineage / mode** | **C** | **S** | **D** | **F** | **M** | **n** |
| **Embryophyta / genome** | **76.3** | **73.1** | **3.2** | **13.7** | **10.0** | **1,614** |
| **Embryophyta / protein** | **46.3** | **43.0** | **3.3** | **25.8** | **27.9** | **1,614** |
| **Liliopsida / genome** | **69.9** | **66.8** | **3.1** | **15.6** | **14.5** | **3,236** |
| **Liliopsida / protein** | **41.0** | **38.4** | **2.6** | **24.1** | **34.9** | **3,236** |

BUSCO values are percentages; C = complete, S = single-copy, D = duplicated, F = fragmented, M = missing.

Across the full 19,212,224,477-bp Flye assembly, 9,380,676 repeat records representing 1,311 family labels have a summed annotated length of 18,489,626,433 bp (96.24% of assembled sequence). This sum includes overlapping annotations and is not a nonredundant coverage estimate. Family RND-5_FAMILY-875 accounts for 934,545,769 bp of summed annotations (4.86% of the full assembly).

Repetitive DNA dominates the CoGe assembly of *P. gigantifolium*. Earl Grey identified 9,240,744 annotation records representing 1,311 repeat-family labels. Together, the annotated repeats cover 17.783 Gb (93.40%) of assembled sequence. Before merging overlapping annotations, their summed length is 18.321 Gb (96.23%). Gypsy, Copia and unclassified repeats occupy 60.07%, 7.64% and 16.19%, respectively, after merging overlaps within each class (Figure 10; Tables S6, S7, S8). Remarkably, a single family, RND-5_FAMILY-875, which was provisionally classified as PLE/*Chlamys*, occupies 918.00 Mb (4.82%) on 29,170 contigs. Its coverage is more than three times that of the next-largest family (Figures S2, S3). This exceptional concentration of genomic DNA in a single repeat family prompted further investigation of its molecular organization (see below).

**Figure 10.**
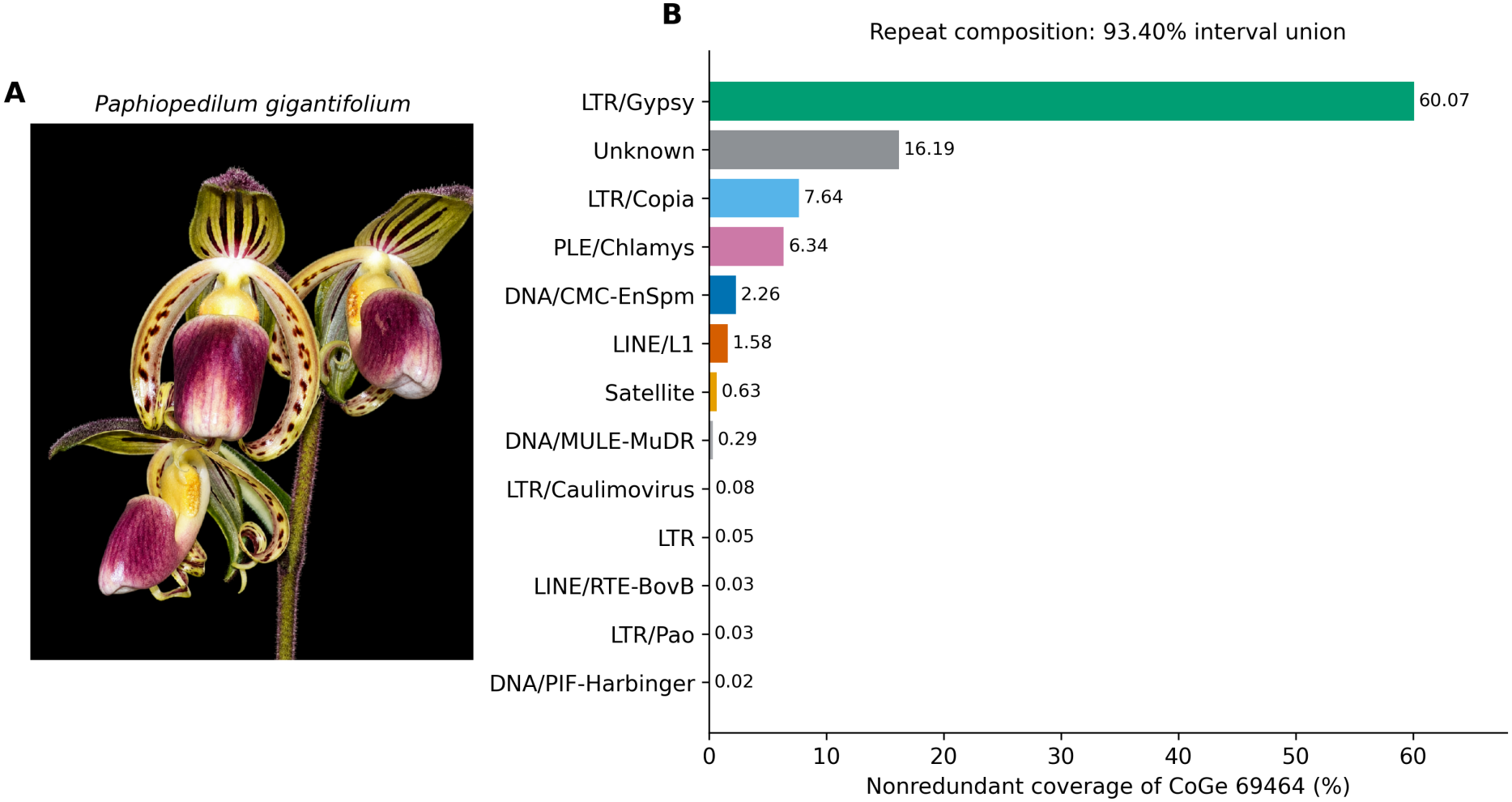
Repetitive DNA dominates the giant genome of *Paphiopedilum gigantifolium*. (A) Flowers of the species. (B) Nonredundant coverage by individual Earl Grey repeat classes in the 19.039-Gb CoGe assembly. Classes may overlap. The union of all repeat annotations covers 93.40% of the assembly; summed annotation lengths equal 96.23%.

### Genomic distribution and molecular organization of telomeric repeats

To investigate the molecular basis of the striking terminal and subtelomeric FISH signals in *P. gigantifolium*, we examined the abundance, tandem organization and spatial distribution of canonical telomeric motifs (TTTAGGG and its reverse complement CCCTAAA) throughout the assembled genome. The greatest concentrations of telomeric motifs occur preferentially near the ends of long contigs, although conspicuous internal peaks are also present (Figure 11). To quantify this positional bias, we divided contigs into consecutive, nonoverlapping 10-kb windows, retaining shorter final windows, and compared the proportions meeting each motif-count threshold in the outer 10% at either end with those in the central 80%. Windows were assigned to these regions according to their midpoints. Among the 5,900 contigs represented by at least 50 windows, windows containing at least ten motifs were similarly frequent in end-proximal and internal regions. By contrast, windows containing at least 25, 50 or 100 motifs were approximately fourfold, 15-fold and 15-fold more frequent, respectively, in terminal regions (Holm-adjusted *P* = 0.0008 for the three higher thresholds; Figure S4). Restricting the comparisons to full-length 10-kb windows revealed that the enrichment was particularly pronounced on longer contigs: windows containing at least 25, 50 and 100 motifs were approximately 3-, 13- and 15-fold more frequent near the ends of contigs represented by at least 50 windows (Figure 12A). The enrichment of the strongest motif concentrations persisted under alternative definitions of end-proximal regions (Figure S6; Tables S9–S11), and prominent internal peaks remained evident under alternative visualization thresholds (Figure S5). Because contig ends need not correspond to chromosome ends, preferential assembly breakage in repeat-rich regions may contribute to this pattern.

**Figure 11.**
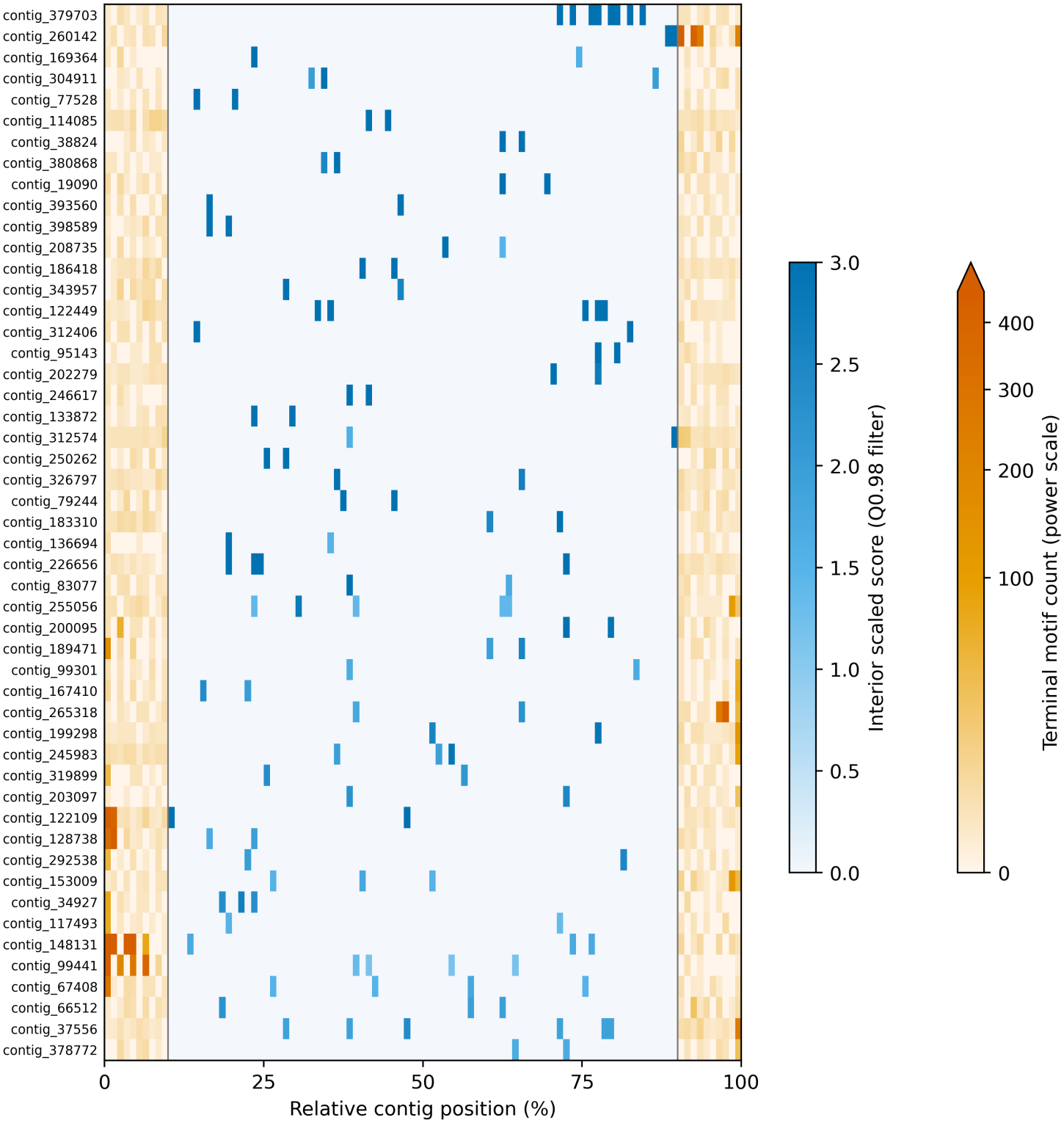
Localization of the strongest telomeric-motif concentrations within assembled DNA sequences. Each row represents one of the 50 highest-ranked contigs with at least 50 physical TIDK windows, and the horizontal axis represents relative position along the contig. Each of the 100 normalized display bins records the maximum combined TTTAGGG and CCCTAAA count among mapped physical windows, not their sum. In the central 80%, blue indicates positive within-contig scaled scores (clipped to 0–3) at or above the within-contig 98th percentile (Q0.98). This is a visualization filter, not a significance threshold. In the outer 10% at each end, orange indicates unscaled motif counts on a separate power scale (exponent 0.45), saturated above 452.045 motifs (99.5th percentile; observed maximum 549). The two color scales represent different quantities and should not be compared directly. The contigs were selected by motif abundance and are not a random assembly sample. Strong end-proximal and local internal concentrations are visible; contig ends are not necessarily chromosome ends.

**Figure 12.**
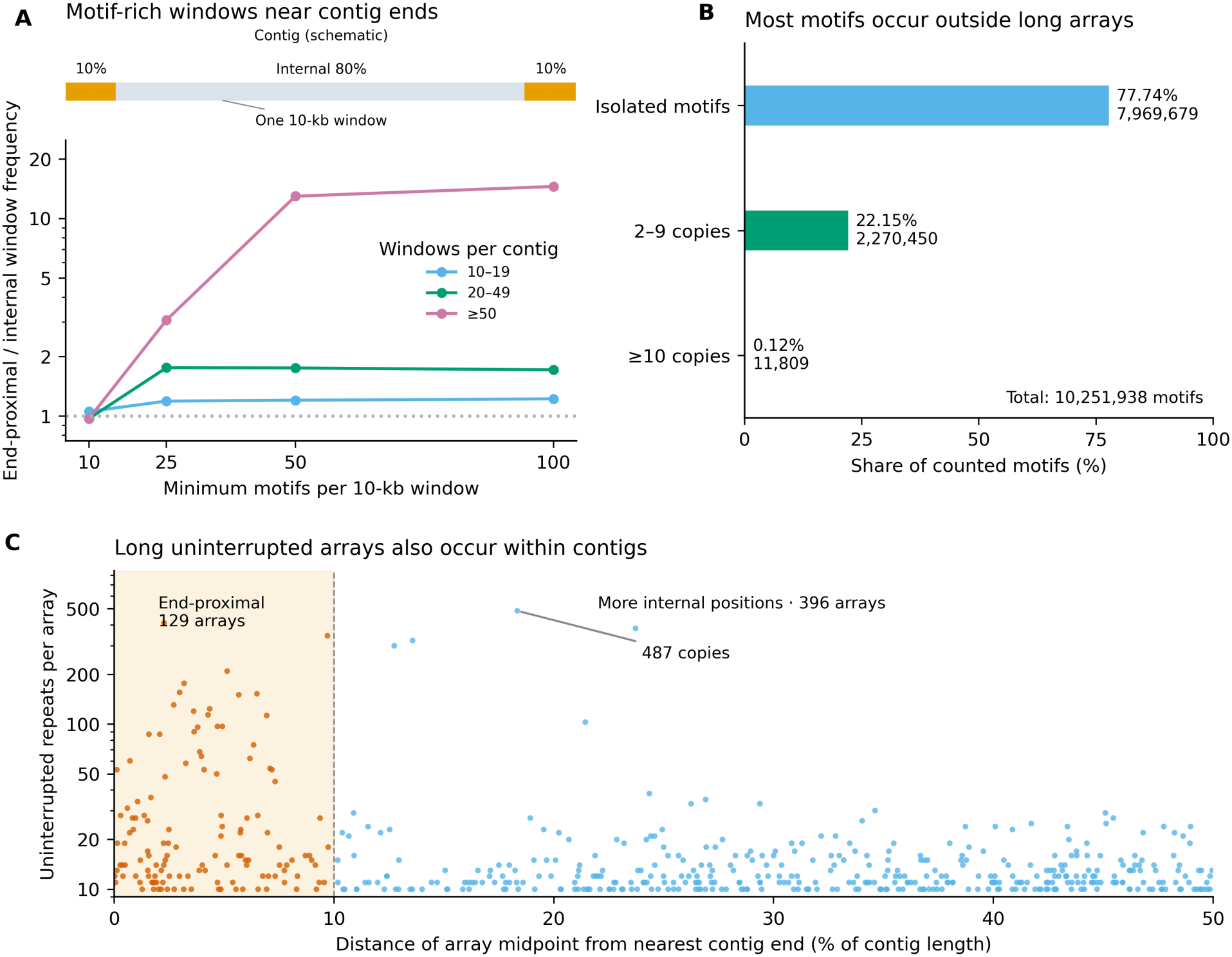
The strongest telomeric-motif concentrations preferentially occur near contig ends, but long uninterrupted arrays are rare. (A) Enrichment of motif-rich windows near contig ends. Contigs were divided into consecutive 10-kb windows (schematic); windows were classified by midpoint as end-proximal (outer 10% at each end) or internal (central 80%). For each minimum motif count, the proportion of full-length windows meeting the threshold in end-proximal regions was divided by the corresponding proportion in internal regions. A ratio of one indicates equal frequencies. Contig classes refer to the total number of windows per contig, including any shorter final window. (B) Proportions and absolute counts of the 10,251,938 in-window telomeric motifs according to uninterrupted tandem-array length. (C) Copy numbers and midpoint positions of all 525 whole-contig arrays with at least ten uninterrupted repeats. The shaded region marks the outer 10% at either end of a contig; the distance to the nearest end is expressed as a percentage of contig length. Contig ends need not correspond to chromosome ends (Tables S9–S12).

High local concentrations of telomeric motifs do not necessarily correspond to long, uninterrupted tandem arrays. The two strongest internal concentrations on long contigs, containing 509 and 468 motifs per 10 kb, each had a longest uninterrupted array of only five repeats. Of the 10,251,938 telomeric motifs counted within windows across the assembly, 77.74% were isolated motifs, 22.15% belonged to uninterrupted arrays of two to nine copies, and only 0.12% belonged to arrays of ten or more copies (Figure 12B; Table S12). Thus, the great majority of telomeric motifs occur individually or in short tandem arrays interspersed with other sequences.

Nevertheless, examination of entire contig sequences revealed 525 uninterrupted arrays of at least ten copies, including 34 containing at least 50 copies. Of these 525 arrays, 129 had their midpoints within the outer 10% at either end of a contig, whereas 396 occurred further inward (Figure 12C; Table S12). The longest uninterrupted array comprised 487 copies (3,409 bp) and occurred internally on a contig approximately 60 kb in length. Remarkably, 524 of the 525 arrays of ten or more copies occurred on contigs represented by fewer than 50 windows (Figure S7; Table S12). These findings demonstrate that high local motif abundance, extensive uninterrupted tandem organization and proximity to contig ends are distinct properties of telomeric-repeat distribution in the assembled genome.

Strikingly, extended telomeric arrays are almost entirely associated with a single repeat family, RND-5_FAMILY-2740, provisionally classified as Gypsy, which occupies 115.25 Mb (0.61%) of the assembly (Figure 13). Of the assembled sequence comprising uninterrupted telomeric arrays of five or more copies, 98.57% overlaps annotations of this family, and every array of at least 50 copies is entirely contained within its annotated intervals. Telomeric motif density increases from approximately 0.27 motifs per kb in windows lacking this family to 46.5 motifs per kb in windows with greater than 95% family coverage (Figure 13B). Although family 2740 occupies less than 1% of the assembly, stratified random sampling of genomic windows, with correction for unequal sampling probabilities, indicates that its annotated sequences contain approximately 46.6% of all telomeric motifs counted within windows (95% confidence interval: 44.2–48.9%; Table S13).

**Figure 13.**
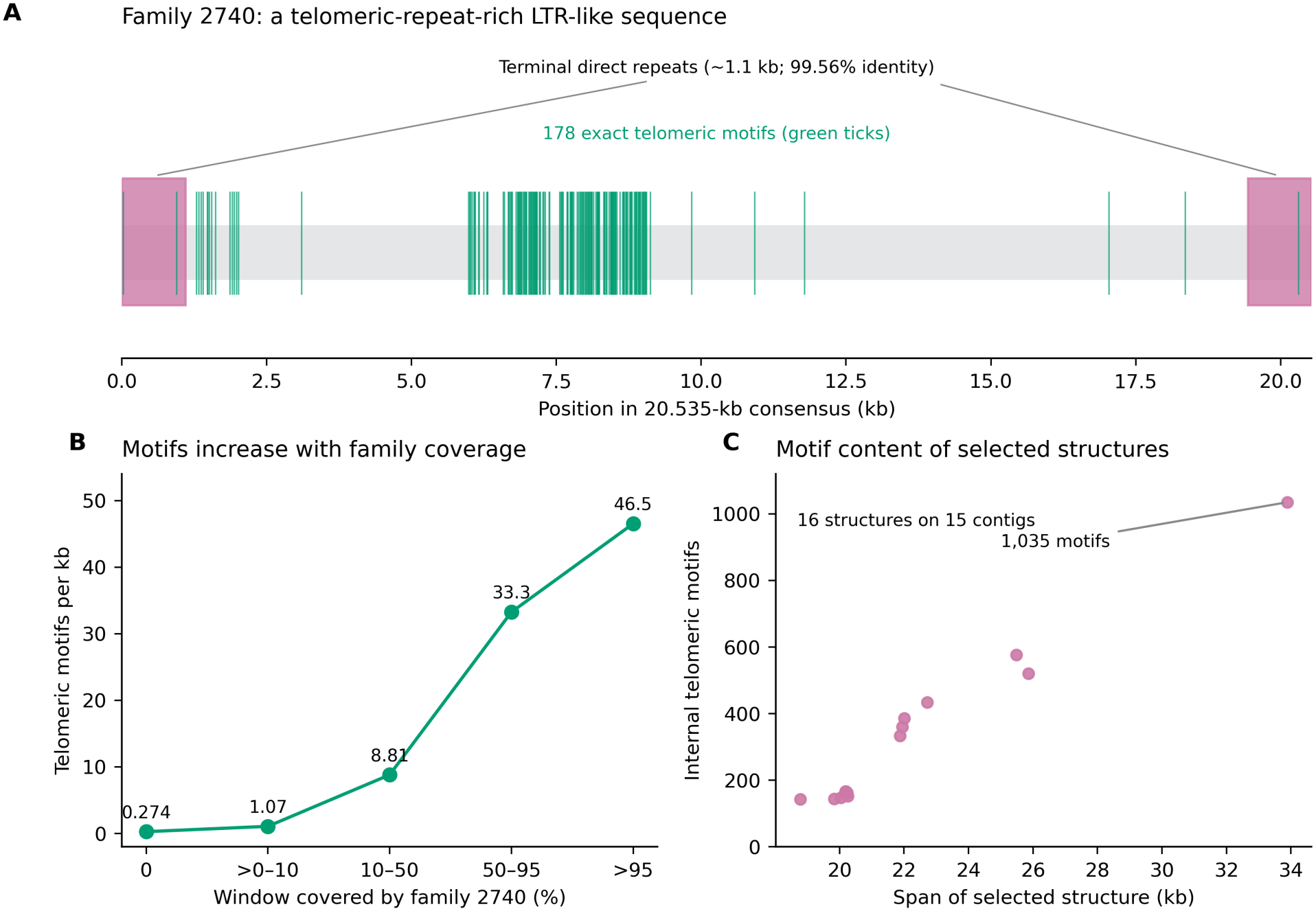
A single LTR-like repeat family contains extensive telomeric-repeat sequence. Family 2740 occupies 0.61% of the assembly but overlaps 98.57% of the sequence comprising uninterrupted telomeric arrays of at least five copies. (A) Molecular organization of the 20,535-bp consensus of RND-5_FAMILY-2740. Pink blocks mark the two highly similar terminal direct repeats; green ticks locate all 178 exact occurrences of TTTAGGG or CCCTAAA. The motifs are concentrated in the internal portion of the consensus. (B) Telomeric motif density in windows grouped by the percentage of sequence covered by family-2740 annotations. Densities are total motif counts divided by total window length within each coverage class. (C) Span and internal telomeric motif count for 16 selected genomic structures on 15 contigs with paired direct repeats flanking homologous internal sequence. The variation in size and motif abundance is consistent with amplification of telomeric sequence within a recurrent LTR-like architecture, but the targeted selection does not establish genome-wide structural frequencies or autonomous retrotransposition (Tables S13, S14).

The molecular architecture of this repeat family provides insight into a possible route of telomeric-repeat amplification. Its 20.5-kb consensus contains 178 canonical telomeric motifs, concentrated predominantly within a 4-kb internal region flanked by longer sequences, and highly similar direct repeats at either end spanning approximately 1.1 kb (99.56% sequence identity; Figure 13A). Corresponding structures were recovered in 16 targeted genomic regions on 15 contigs, with paired direct repeats flanking homologous internal sequence containing 143–1,035 telomeric motifs (Figure 13C; Tables S13, S14). These structures span 18.8–33.9 kb; the longer structures generally contain more telomeric motifs. Their organization is consistent with differential amplification of telomeric repeats within a recurrent LTR-like architecture. The corresponding coding-like segments are interrupted in all 16 genomic structures, however, and their protein-domain identities and insertion boundaries remain unresolved. Consequently, the data do not establish autonomous retrotransposition.

We also examined whether telomeric motif concentrations are associated with predicted coding regions. None of the 128 physical windows underlying the highlighted internal peaks in Figure 11, nor any of the eight internal long-contig windows with at least 50 motifs, overlapped coding sequences (CDSs) in CoGe. The candidate-window comparison did not survive multiple-testing correction. However, the broader set of internal windows containing at least ten motifs had significantly lower CDS occurrence than matched controls (contig-weighted means 0.83% and 2.16%, respectively; conservatively adjusted *P* = 0.008). These patterns and the greater distances to predicted gene models indicate an association of telomeric motif concentrations with regions containing little recognized coding sequence (Figure S8; Tables S15–S17).

### Telomeric repeats and duplicated coding regions

The association between telomeric motifs and coding-poor sequence raised the question of whether regions containing detectable duplicated genes are similarly depleted in telomeric motifs. The CoGe self-synteny analysis recovered 8,997 distinct pairs of CDS features, corresponding to 2,845 pairs of homologous parent gene models. Many reported syntenic blocks comprised only a single pair of parent gene models; multiple homologous coding segments do not necessarily represent multiple duplicated genes. Nevertheless, 303 blocks retained at least three parent models on each side. Partial CDSs contributed syntenic anchors over a wide range of annotated lengths, and restricting Ks to values of 0–2.0 retained 2,916 feature pairs representing 1,855 parent-model pairs (Figures S9, S10, S11; Table S18).

Telomeric motifs were less frequent in windows overlapping recovered syntenic coding anchors than in other windows on the same contigs (equal-contig-weighted difference of −1.17 motifs per 10-kb window; 95% confidence interval: −1.24 to −1.10; Holm-adjusted P = 0.0045). The difference was substantially smaller when comparisons were restricted to internal windows containing CDSs (−0.25 motifs per window), and was no longer significant after accounting for local CDS abundance, relative contig position and multiple testing (Figures S12, S13; Tables S19, S20). Thus, the lower abundance of telomeric motifs in windows containing duplicated coding sequences appears to be substantially attributable to their association with coding-poor DNA. However, when the full genomic spans of syntenic blocks, including intervening DNA, were considered rather than just their coding anchors, telomeric-motif depletion persisted after adjustment for local coding density and position (−0.402 motifs per window; Holm-adjusted P < 0.001). This association also persisted when comparisons were restricted to internal windows containing CDSs (−0.223 motifs per window; Holm-adjusted P = 0.018; Table S20). Thus, there was no consistent additional adjusted association at coding anchors, whereas whole-block spans retained an adjusted association.

### A massively amplified repeat family with higher-order tandem organization

The exceptional abundance of RND-5_FAMILY-875 prompted us to investigate whether its sequence architecture supports its original classification as a Penelope-like retroelement. The 21-kb consensus is dominated by periodic sequence rather than a recognizable retroelement coding region; its longest stop-free translated segment comprises only 119 amino acids. Comparisons with named Chlamys reference consensuses provided little support for coding homology after low-complexity masking.

Comparison of nucleotides separated by different distances along the family-875 consensus reveals prominent peaks in sequence identity at multiples of approximately 349 bp, including 698 bp (Figure 14A). A reconstructed 349-bp elementary repeat unit also recurs in 34 selected genomic windows dominated by this family. Among 865 recovered monomer-like sequences, the median distance between successive monomer starts was 348 bp (Figure 14B). In all 34 windows, monomers separated by one intervening monomer were more similar to one another than were adjacent monomers (mean sequence identities of 72.8% and 64.6%, respectively; Figure 14C). This repeated pattern of alternate-monomer similarity is consistent with a dimeric higher-order repeat of approximately 698 bp (Table S21). Comparisons with published *Paphiopedilum* SatA-specific oligonucleotides **(Lee et al. 2018)** did not reveal exact sequence matches; the FISH oligonucleotide alignment score was not greater than expected under the shuffled-sequence null model. The short oligonucleotides cannot exclude more divergent homology to SatA. Taken together, the sequence architecture supports a provisional interpretation of this highly abundant family as satellite-like or tandem-rich DNA, although a transposable-element origin is not excluded. Its chromosomal localization remains unknown.

**Figure 14.**
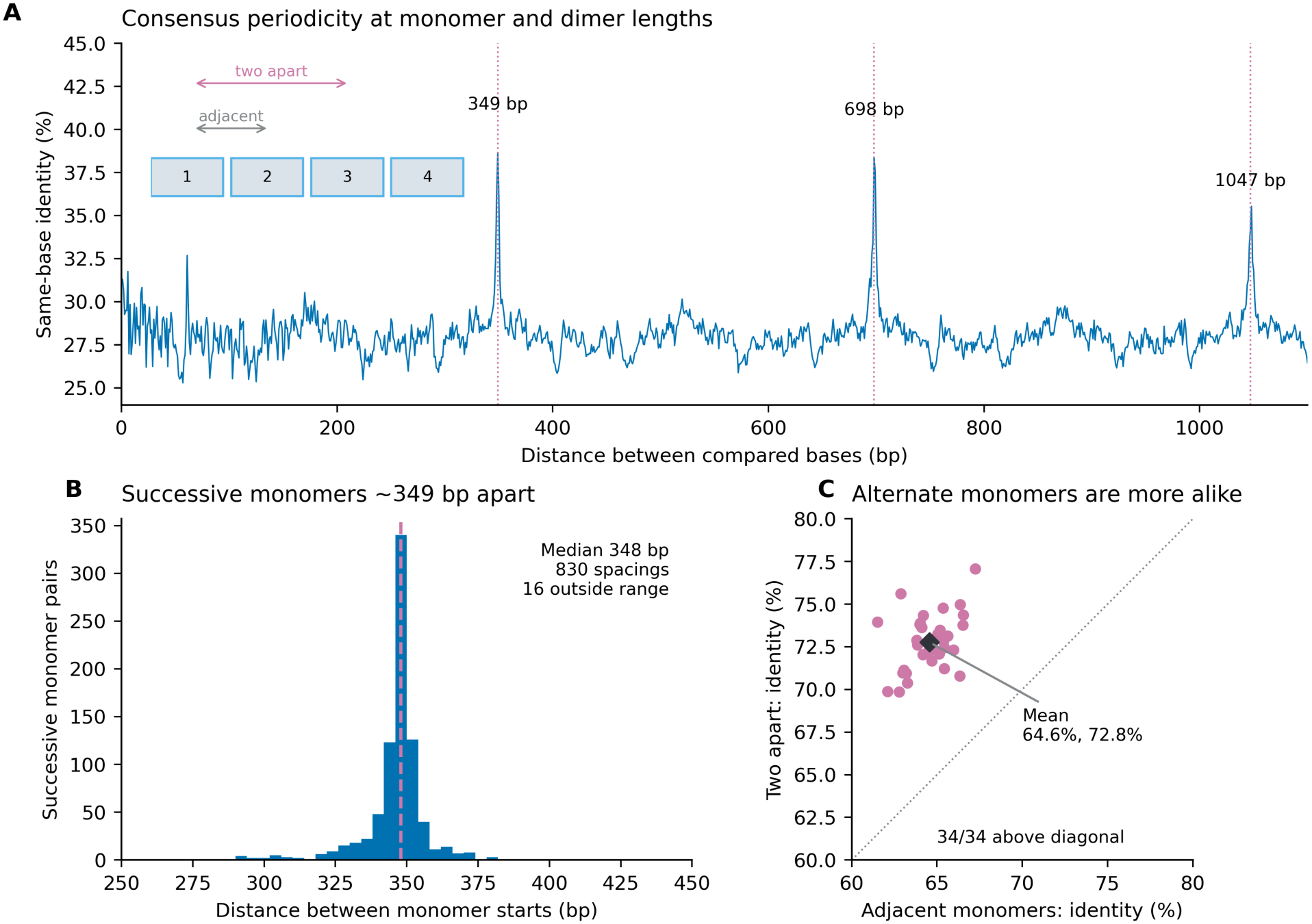
A massively amplified satellite-like family exhibits higher-order tandem organization. Family RND-5_FAMILY-875 occupies 918.00 Mb of assembled sequence. (A) Nucleotide identity between positions separated by successive distances along the family consensus, with peaks near 349, 698 and 1,047 bp. The inset illustrates comparisons between adjacent monomers and between monomers separated by one intervening monomer; it does not assign monomers to discrete sequence classes. (B) Distances between successive monomer starts in 34 selected genomic windows (830 spacings; median 348 bp; 16 spacings outside the displayed range of 250–450 bp). (C) Mean nucleotide identities of adjacent and alternate monomers within each of the 34 windows; the black diamond marks the mean across windows and the diagonal denotes equal identities. The higher identity of alternate monomers in every window supports an approximately 698-bp dimeric higher-order repeat (Table S21).

### Diversification of ribosomal DNA-associated repeats

The diversity of rDNA FISH patterns observed across *Paphiopedilum* motivated an examination of ribosomal DNA-associated sequences in *P. gigantifolium*. Although a native 638-bp tandem repeat containing 5S-related sequence was recovered, the predominant distance between consecutive nonoverlapping 5S-like alignments in the same orientation was approximately 524 bp (Figure 15A). All eleven native 5S queries independently recovered this spacing, and 42,951 runs of three or more similarly spaced alignments were detected on 6,167 contigs. The shorter repeat units retain extensive sequence homology to the 638-bp repeat (weighted mean alignment coverage of the shorter units, 99.18%; mean identity, 81.89%), with an estimated 41.2% of the shorter repeat units having a largest reference-only alignment gap of 100–130 bp (Figure 15B). In such alignments, a stretch of sequence in the 638-bp reference corresponds to a gap in the shorter repeat. The range encompasses the 114-bp difference in the two repeat-unit lengths. A secondary spacing peak near 1,047 bp is consistent with successive detected 5S-like sequences separated by two 524-bp repeat units. The widespread occurrence of related but divergent repeats points to extensive diversification of 5S-associated DNA, without establishing the evolutionary direction of the length difference or the number of functional 5S genes (Tables S22, S23; Figure S14). To investigate whether these repeats are related to Cassandra retrotransposons, we compared targeted 5S-associated sequences with 17 published Cassandra references. The 10,132 retained local alignments represented 13 reference identifiers and were all 83 bp or shorter; none established extended sequence homology to a Cassandra element (Figure S14; Table S23).

**Figure 15.**
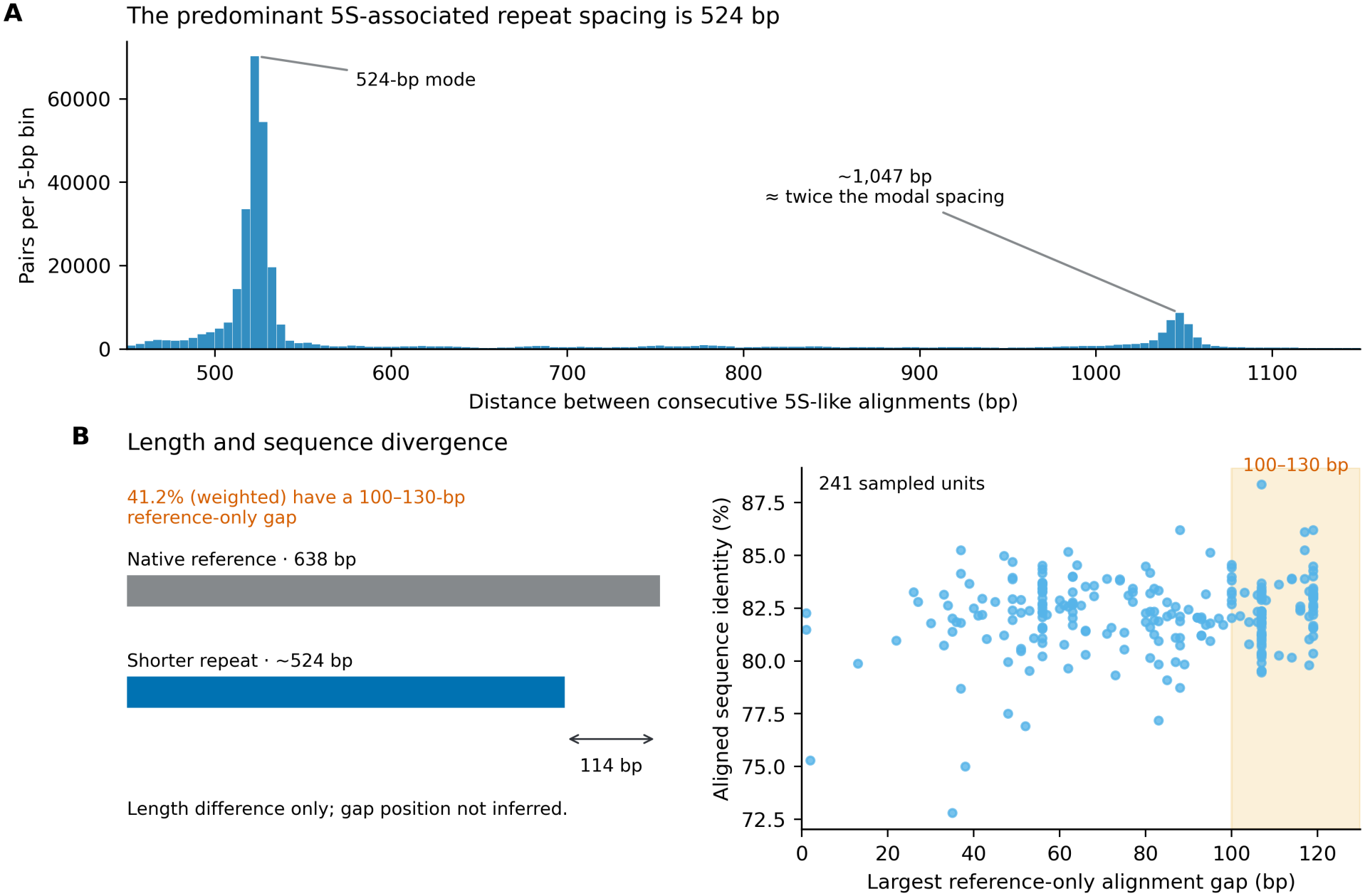
Diversification of tandem repeats containing 5S rDNA-related sequences. (A) Distances between consecutive nonoverlapping same-strand 5S-like alignments on contigs (5-bp bins; 450–1,150 bp shown). The predominant spacing of 524 bp and a secondary peak near 1,047 bp are consistent with one- and two-unit spacings of a 524-bp repeat. (B) Comparison of repeat-unit lengths and sequence variation. The schematic compares the length of the shorter repeat with that of the native 638-bp reference, without implying a particular insertion or deletion position. Each point represents one of 241 sampled shorter units aligned to the reference; the horizontal axis gives the largest contiguous stretch of reference sequence aligned to a gap in the shorter unit, and the vertical axis gives aligned sequence identity. Shading indicates 100–130-bp reference-only gaps, encompassing the 114-bp difference between repeat-unit lengths. An estimated 41.2% of shorter units meet this criterion after adjustment for sampling probabilities. The alignments do not necessarily represent functional 5S rRNA genes (Tables S22, S23).

In contrast to the widespread 5S-associated repeats, linked sequences representing the three coding regions of conventional 45S rDNA units were rarely recovered in the assembly. Twelve linked 18S–5.8S–25S coding spans were identified on eleven contigs, and two independently recovered ITS-to-ITS repeat intervals of approximately 13.9 kb lacked canonical telomeric motifs (Figure S15). In contrast, several extended repeat structures contain partial 5.8S-like sequences, in some instances in close association with concentrations of telomeric motifs. Five exceptional fragments accounted for 1,171 of the 1,341 telomeric motifs recovered in the downstream 5-kb flanks of partial 5.8S hits. More generally, matched-window comparisons did not indicate enrichment of telomeric motifs around partial 5.8S sequences; windows containing 5S-like sequences tended to contain fewer motifs than their matched controls (Figures S16, S17; Tables S24, S25, S26, S27). Thus, the juxtaposition of partial 5.8S sequences and abundant telomeric motifs is a feature of particular repeat structures rather than a general property of rDNA-associated DNA.

Comparisons with the genome-wide repeat library revealed that several of these ribosomal DNA-associated sequences are components of much larger repeat architectures. The 524-bp repeat consensus shares nearly full-length homology with portions of several larger repeat consensuses provisionally classified as Gypsy or rRNA. Three extended structures of approximately 18 kb containing partial 5.8S-like sequences overlap annotations of RND-1_FAMILY-200 across 93.6–99.6% of their lengths. A fourth, 12.3-kb structure overlaps RND-1_FAMILY-168 across 98.6% of its length and shares extensive sequence homology with the Gypsy-labelled family RND-1_FAMILY-342 (12,146 bp aligned at 93.1% identity; Figure S18). Thus, short rDNA-related fragments can occur within much larger families of repetitive DNA; these extended sequences should not themselves be interpreted as complete ribosomal genes.

To determine whether the satellite-like, telomeric and rDNA-associated repeats form shared genomic domains, we examined their spatial relationships on assembled contigs. Although the satellite-like family 875 and telomere-associated family 2740 occur together on 644 contigs, their annotated intervals do not overlap. Family 2740 and both sets of rDNA-associated families were depleted within 1 kb of family-875 boundaries relative to the surrounding sequence on the same contigs. No uninterrupted telomeric array of at least five copies or nonredundant rDNA alignment had its midpoint within family-875 annotations. Nevertheless, direct sequence comparisons supported the close proximity of distinct repeat families, confirming both expected families at 124 of 144 selected close junctions (Figures S19, S20; Tables S28, S29, S30). These findings, which complement the cytological observations of different patterns of telomeric and rDNA redistribution across *Paphiopedilum*, show that distinct repeat systems can occur in close proximity without evidence of obligatory co-amplification.

### Conserved coding segments are separated by exceptionally long genomic intervals

The discrepancy between genome-mode and protein-mode BUSCO recovery prompted us to examine the organization of conserved coding segments in the CoGe assembly. Among loci not recovered as complete in protein mode, the median fraction of coding sequence recovered by individual CoGe models was 52.5% and 57.8% in the Embryophyta and Liliopsida datasets, respectively; the combined coverage of overlapping predictions was 73.8% and 77.2%. Thus, a single conserved gene can be represented by multiple partial coding predictions even when its complete protein is not recovered (Figures S21, S22).

Incomplete gene reconstruction was strongly associated with the distance between conserved coding segments. In the Embryophyta and Liliopsida BUSCO datasets, loci containing predicted inter-exon gaps longer than 15 kb had approximately elevenfold and seventeenfold higher adjusted odds of protein-mode BUSCO failure, respectively (Figures S23, S24; Tables S31, S32). A single gene model recovered both flanking coding segments for 74.0% and 76.0% of gaps of 15 kb or less in the two datasets, but only 2.0% and 1.8% of longer gaps (Figure 16A shows Embryophyta; Table S33 includes both reference datasets). The abrupt decline in the recovery of consecutive coding segments within individual gene models corresponds to the intron-length parameter specified for GeMoMa, indicating a computational constraint rather than an inferred biological threshold. The decline also occurs among gaps with conventional GT–AG boundaries (Figure S25; Table S34). More restrictive boundary-based bridging criteria reproduced the pattern (Figure S26). The physical separation of conserved coding segments by unusually long stretches of DNA therefore presents a substantial obstacle to reconstructing complete genes. Although the intervening sequences are present in the assembly, their identification as introns requires independent transcript evidence.

**Figure 16.**
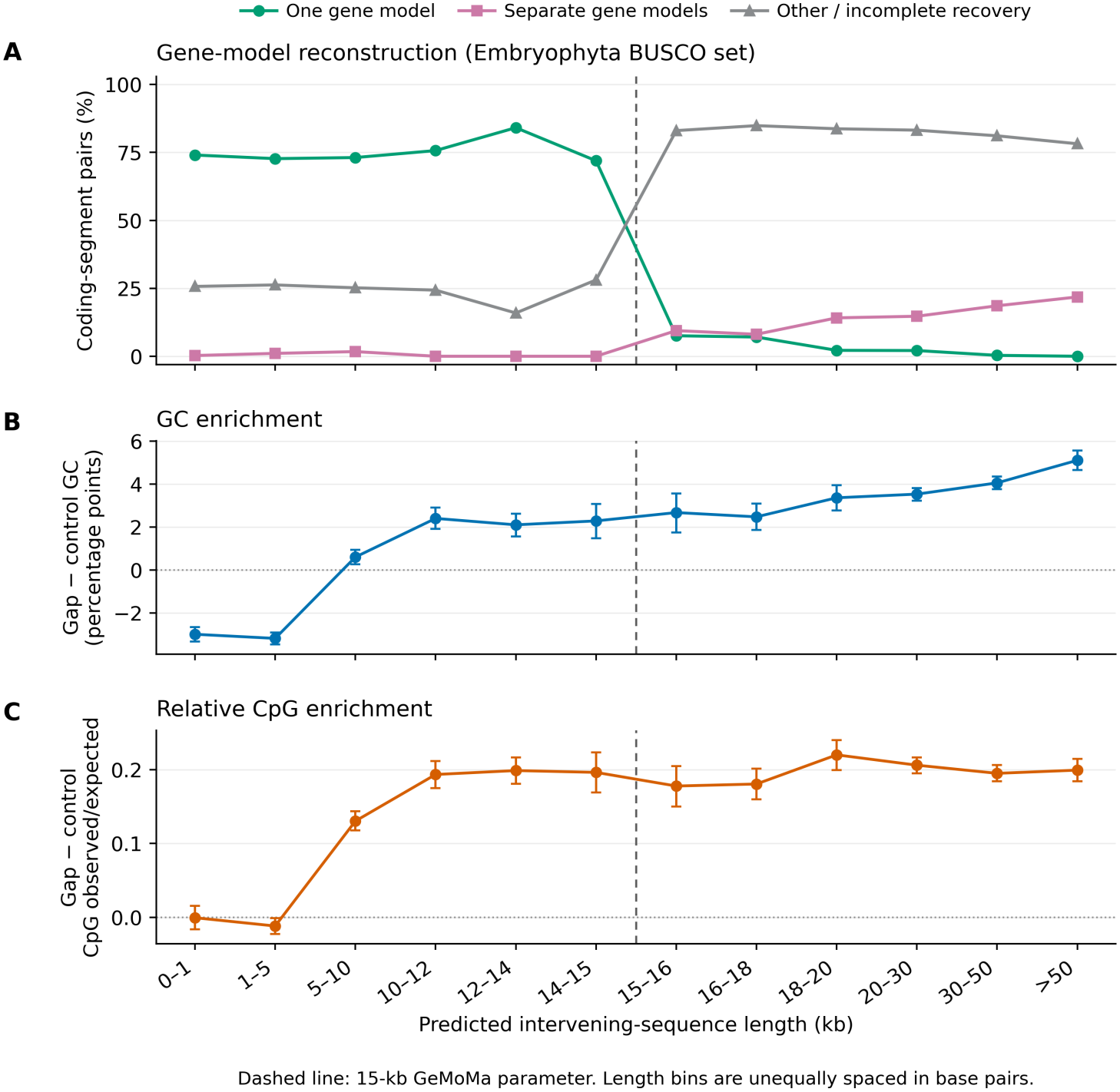
Gene reconstruction and length-associated molecular differentiation of putative introns in *Paphiopedilum gigantifolium*. (A) Recovery of 7,223 pairs of consecutive conserved coding segments identified using the Embryophyta (land-plant) BUSCO reference dataset. Green indicates recovery within a single GeMoMa gene model, pink indicates recovery in separate nonoverlapping gene models, and gray indicates other or incomplete recovery. (B) GC-content differences between predicted intervening sequences and length-matched local genomic controls. (C) Corresponding differences in CpG observed/expected ratios. Positive values indicate enrichment in putative introns. Panels B and C use nonredundant intervals identified with both the Embryophyta and Liliopsida (monocot) BUSCO reference datasets; controls were averaged within each interval and contrasts averaged within contigs, with equal weighting of contigs within length classes. Error bars indicate pointwise 95% confidence intervals from 5,000 contig bootstrap resamples. Length bins are unequally spaced in base pairs. The dashed line marks the 15-kb intron-length parameter specified for GeMoMa, not an inferred biological threshold. Splicing of these putative introns has not been experimentally confirmed.

### Distinctive sequence composition in expanded putative introns

We next examined whether the unusually long intervals between conserved coding segments differ in molecular composition from nearby genomic DNA. In contrast to the abrupt decline in gene reconstruction, the molecular composition of the intervening sequences exhibited no obvious discontinuity at 15 kb. GC enrichment relative to matched genomic controls became apparent among intervals of 5–10 kb and generally increased with interval length, reaching approximately five percentage points among intervals exceeding 50 kb (Figure 16B). Among 1,651 matched predicted gaps longer than 15 kb on 1,103 contigs, mean GC content was 40.05%, compared with 36.47% in length-matched local controls (equal-contig-weighted difference of 3.57 percentage points; 95% confidence interval: 3.38–3.76). The difference persisted among gaps with conventional GT–AG boundaries. Within individual predicted loci, long gaps were also substantially more GC-rich than short gaps (Figures S27–S31; Tables S35–S37). Elevated CpG observed/expected ratios likewise became apparent among intervals of 5–10 kb but remained relatively stable across longer length classes (Figure 16C). The observed/expected CpG ratio was markedly higher in long gaps than in their controls (0.593 versus 0.393), indicating greater relative representation of CpG dinucleotides after accounting for the overall frequencies of C and G; both sets of sequences nevertheless remain CpG-depleted relative to the independent-nucleotide expectation. Long gaps also exhibited greater short-word diversity, fewer recurrent short words and lower short-range nucleotide identity than nearby DNA, indicating greater local sequence complexity. Together, these results reveal length-associated molecular differentiation of putative introns that extends across the 15-kb annotation threshold.

Despite their greater local sequence complexity, these expanded intervals exhibited greater recurrence of shared sequences across contigs than did their matched controls. Across repeated samples of matched intervals from different contigs, long-gap sequences were more frequently connected by shared canonical 15- and 21-mers at a Jaccard similarity threshold of 0.20 (Holm-adjusted permutation *P* = 0.0024 and 0.0006, respectively, in the first sampling draw). The contrasts persisted after removal of the five largest sequence clusters, although they were less robust at a higher similarity threshold (Figure S31; Tables S38, S39). Canonical telomeric repeats, however, do not appear to contribute substantially to this expansion: none of the 14,079 distinct predicted gaps contained an uninterrupted array of more than two telomeric repeats, and telomeric motif density in long gaps was lower than in their local controls.

We next asked whether the greater similarity among long putative introns reflected preferential representation of particular repeat families rather than a general increase in repeat content. Long predicted gaps have substantially lower total annotated repeat coverage than nearby, length-matched DNA sampled outside the predicted BUSCO gene-model spans (75.12% versus 93.56%). Even Gypsy-labelled repeats, the predominant class of repetitive DNA in the genome, occupy a smaller proportion of these intervals than of their controls (52.58% versus 65.09%; Figure 17A). Nevertheless, the five strongest positive family-specific coverage contrasts involve Gypsy-labelled repeats, each accounting for 1.80–3.88% of gap sequence compared with 0.04–0.16% of control sequence. All five pass both multiple-testing correction and a contig-level sensitivity analysis, as do 47 additional positively associated families (Figure 17B; Table S40). The five illustrated families’ approximately 9-kb consensus sequences share related internal regions, extended stop-free translated segments and terminal direct repeats consistent with LTR-like architectures. GC enrichment also persists when comparisons are restricted to the repeat-annotated portions of matched central sequence tiles. Thus, the exceptionally long putative introns of *P. gigantifolium* are distinguished not simply by the amount of repetitive DNA they contain, but by their molecular composition and the preferential representation of particular repeat families. Whether these expanded intervals correspond to actual spliced introns remains to be established.

**Figure 17.**
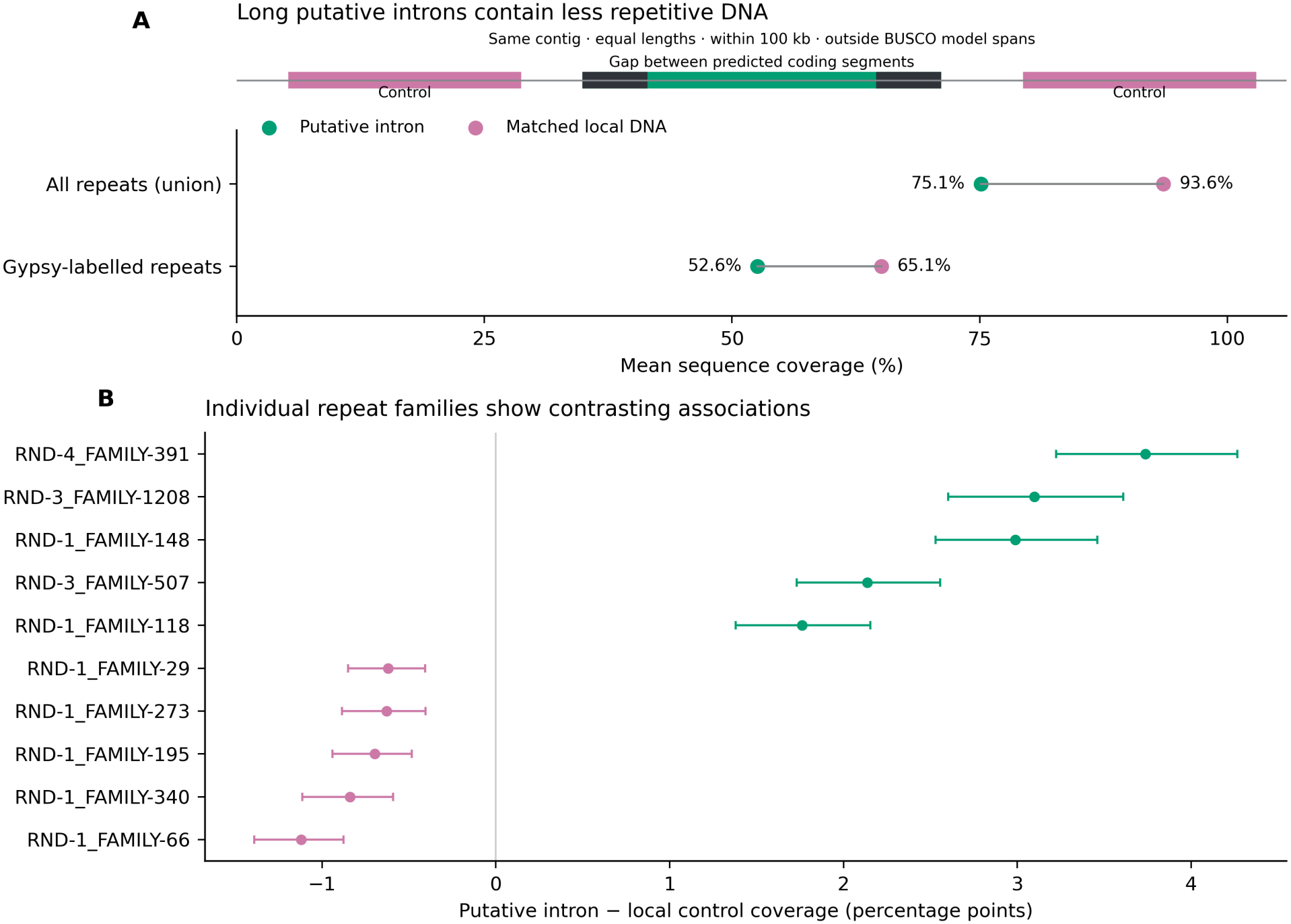
Long putative introns have lower overall repeat coverage but are enriched in particular repeat families. (A) Mean nonredundant coverage by all annotated repeats and by Gypsy-labelled repeats in 1,651 predicted gaps longer than 15 kb and their length-matched controls on 1,103 contigs. The schematic shows the comparison: controls were drawn from eligible positions on the same contig within 100 kb, outside predicted BUSCO gene-model spans; up to three control intervals were sampled per gap. These are nearby genomic sequences, not necessarily intergenic DNA. Control means were calculated per gap and then within contigs, weighting contigs equally. (B) Coverage contrasts for the five repeat families with the largest positive and the five with the largest negative differences. Points and bars show mean differences and 95% contig-bootstrap intervals; positive values denote higher coverage in putative introns. All five displayed positively associated families are provisionally classified as Gypsy and remain significant after multiple-testing correction (Table S40).

## Discussion

### Chromosome remodeling and dysploid evolution

The most striking feature of *Paphiopedilum* chromosome evolution is the diversity of routes by which similar karyotypes can emerge, and the different telomeric-repeat landscapes that accompany them. The comparative FISH evidence reveals a pronounced contrast between centromere-associated and subtelomere-associated ITRs, together with dysploid lineages in which chromosomes have conventional terminal signals. Increasing chromosome number with approximate conservation of chromosome arm number is consistent with centric fission (Stebbins 1971; Jones 1998). Fusion, translocation, inversion and local repeat amplification offer complementary routes for redistributing telomeric DNA. We interpret the patterns as outcomes of a dynamic interaction between the creation of new chromosome ends, the spread of telomeric sequences and the transmission of structurally altered chromosomes.

Interpreting these cytological patterns requires distinguishing between telomeric sequence presence and telomere function. Telomeric FISH probes detect sequence homology rather than end-protection function. In plants, functional telomeres are typically constrained to the chromosome termini, and while they may vary in length, they rarely extend to encompass megabase-scale subtelomeric domains (Wang et al. 2010; Fuchs et al. 1995; Watson and Riha 2010). Consequently, the very large, band-like signals that span substantial portions of terminal chromosome regions in some *Paphiopedilum* species are most parsimoniously interpreted as expanded telomere-like repeat arrays embedded within subtelomeric DNA rather than intact telomere tracts that directly serve end-protection roles. This distinction matters mechanistically: potentially non-functional telomere-like arrays can behave as recombinogenic repeats that promote ectopic exchanges (Azzalin et al. 2001; Gaspin et al. 2010; Linardopoulou et al. 2005), while true telomeres are generally protected by specialized chromatin and telomere-binding proteins that suppress end-to-end fusions and inappropriate repair (Watson and Riha 2010). When viewed in a phylogenetic context, this distinction between functional and non-functional telomeric arrays becomes especially informative. The phylogenetic co-occurrence of species having abundant interstitial telomeric repeats with closely related species lacking such signals implies that telomeric repeat amplification and dispersal can proceed rapidly once initiated. Differences between pericentromeric and subtelomeric interstitial repeat distributions suggest strong chromosomal context effects, with subtelomeric regions known to undergo frequent nonhomologous end joining-mediated translocations and subsequent homologous recombination (Louis and Haber 1990; Pluta and Zakian 1989; Linardopoulou et al. 2005; Gaspin et al. 2010). These mechanisms provide a plausible explanation for the phylogenetically radiative spread of subtelomeric interstitial telomeric repeats observed in derived *Paphiopedilum* sections.

Notably, this subtelomeric-biased pattern is not universal across the genus. In the early-branching *Parvisepalum* lineage, strong ITR bands are often few in number and concentrated near centromeric/pericentromeric regions. One possible explanation is differential survival of rearranged chromosomes: rearrangements and unequal exchanges in centromere-adjacent regions are more likely to compromise centromere function and be eliminated, whereas analogous events in subtelomeric regions can be tolerated provided chromosome ends remain capped or are efficiently re-capped. This lineage-specific contrast mirrors broader principles of chromosome survivorship observed across eukaryotes.

Subtelomeric regions are widely recognized among diverse phyla as fast-evolving domains marked by segmental duplication, ectopic recombination, and frequent sequence exchange among nonhomologous chromosome ends. In Arabidopsis, subtelomeric regions show evidence of complex similarity patterns consistent with recurrent nonhomologous exchanges, providing a model for how telomere-proximal repeats can spread without requiring full chromosome fusions (Kuo et al. 2006). More generally, reviews of telomere and subtelomere dynamics emphasize that somatic double-strand break repair in plants and other eukaryotes often proceeds via non-homologous end joining (NHEJ), while homologous recombination (HR) can act on duplicated segments and repeat arrays (Puchta 2004; Riha et al. 2006; Shen and Li 2022); the interplay of these pathways provides multiple routes by which telomere-like repeats can be inserted, amplified, and redistributed.

The evolutionary lifetime of a telomeric-repeat signal is itself a variable. Fusion may leave an internal remnant of telomeric DNA, break repair may seed a new tract, and amplification may subsequently make a small insertion cytologically conspicuous. Erosion, dispersal or replacement can return a rearranged chromosome to a terminal-only FISH pattern. Thus, *Cochlopetalum* is particularly informative: its dysploid series offers an example of karyotype diversification decoupled from the persistence of conspicuous ITRs. The contrasting distribution in *Parvisepalum* and *Coryopedilum* suggests that both the chromosomal neighborhood in which a tract originates and its subsequent turnover shape the history recorded by FISH.

Within this framework, *Paphiopedilum* becomes a system in which the evolutionary consequences of telomeric-repeat redistribution can be tested more explicitly. One prediction is that chromosomes bearing abundant ITRs may differ from ITR-poor chromosomes in local rearrangement dynamics or meiotic behavior, potentially feeding back into karyotype diversification.

### Contrasting evolutionary trajectories of telomeric and ribosomal repeats

Comparison of the same plant individuals using rDNA FISH (Lan and Albert 2011) reveals contrasting evolutionary relationships between telomeric and ribosomal repeat families. The concentration of extra 25S sites and ITRs in *Parvisepalum* and the *Coryopedilum*–*Pardalopetalum* group is consistent with lineage-specific regimes of repetitive DNA remodeling, including extensive restructuring without a change in chromosome number. However, in *Parvisepalum* the 25S sites are terminal whereas the ITRs are centromeric/pericentromeric, making direct co-dispersal an unlikely general explanation. The reciprocal contrast with *Cochlopetalum*, where 5S repeats are dispersed but ITRs are undetectable, suggests that ectopic repeat seeding, local amplification and persistence can evolve independently. This distinction is reinforced by *P. wardii*, which has conspicuous subtelomeric ITRs but only two 25S and four 5S signals. The different repeat families therefore provide complementary markers of chromosomal remodeling rather than interchangeable measures of genome instability.

A more direct mechanistic relationship is plausible in *Coryopedilum* and *Pardalopetalum*, where 45S rDNA loci and telomeric-repeat accumulations frequently occupy chromosome-end neighborhoods. Large rDNA arrays can undergo unequal exchange and gene conversion (Eickbush and Eickbush 2007), and 45S rDNA loci tend to occupy terminal or subterminal positions in many plants (Roa and Guerra 2012). Their replication- and transcription-associated fragility (Huang et al. 2012) could generate breaks near telomeres, with subsequent healing, rearrangement or amplification of adjacent repeats. Direct precedents include interspersed telomeric and 45S rDNA sequences in *Chrysanthemum segetum* (Li et al. 2012) and a fragile nucleolar organizer bearing both repeat types in *Phleum echinatum* (Grabowska-Joachimiak et al. 2015). In *Anacyclus*, internal 45S sites were close to ITRs, although most ITRs were not associated with 45S-bearing chromosomes (Rosato et al. 2018). The subtelomeric 25S signals in *P. adductum* and *P. randsii* identify particularly informative future targets for testing such relationships with sequential or multicolor FISH on the same metaphases. Conversely, 5S-derived sequences can be dispersed by Cassandra retrotransposons (Kalendar et al. 2008), and co-occurrence of 5S repeats with telomeric vestiges and transposable elements at fusion sites in armored catfish (Glugoski et al. 2018) illustrates a possible, but nonobligate, alternative route. The extensive variation in 5S-NTS-related repeats documented independently in *Paphiopedilum* (Lee et al. 2017a) reinforces the need for sequence-resolved analysis to distinguish true rDNA arrays from dispersed rDNA-derived fragments and determine whether the orchid ITRs arose through shared breakage-repair processes, physical co-mobilization, or independent amplification in similar chromosomal environments.

Genome size evolution provides a complementary, integrative axis for evaluating these processes. Massive amplification of ITRs, like amplification of other tandem repeats, can be expected to contribute to genome expansion, and species with exceptionally abundant ITRs plausibly accumulate substantial repeat mass in subtelomeric domains. At the same time, centric fission can increase the number of chromosome ends and may be associated with the creation of new telomeric tracts at healed breaks; depending on how breaks are processed, fission could also promote local repeat turnover and expansion. These ideas predict that genome size, chromosome number, rDNA abundance, and ITR burden need not be tightly linked in a single monotonic trend, but can instead show lineage-specific correlations depending on the prevailing restructuring routes. Such decoupling sets the stage for considering how chromosomal restructuring feeds into evolutionary divergence.

### Molecular substrates for repeat proliferation

The telomeric-motif data also open a new question about the molecular organization of cytologically visible repeats. The bright subtelomeric FISH signals of *P. gigantifolium* motivate a sequence-level explanation for the extreme motif concentrations near long-contig ends, although the chromosomal positions of these contigs are unresolved. Yet the striking internal peaks on contig_379703 and contig_260142 contain mostly interrupted or separated exact motifs. A large telomeric-like domain may therefore grow through expansion of motif-bearing satellite or mobile-repeat sequences, local rearrangement of degenerate arrays, or a combination of these processes, alongside amplification of canonical repeats. The centromeric satellite DNA described in *Parvisepalum* (Lee et al. 2018) makes the distinction between repeat-family expansion and extension of a functional telomere especially relevant. The *P. gigantifolium* draft genome provides local sequence examples; chromosome-scale positioning and sequence-resolved FISH targets will distinguish the alternatives. The lower abundance of telomeric motifs in coding-rich DNA and the additional depletion across the spans of syntenic blocks suggest that repeat distribution and the organization of duplicated genomic regions should be considered together when reconstructing chromosome remodeling. Family 2740 provides a specific molecular candidate: its LTR-like architecture encloses an internal telomere-rich segment. Its association with nearly all long uninterrupted telomeric arrays and an estimated 46.6% of the exact motifs counted within windows provides a potential sequence-level explanation for repeat amplification: dispersal of motif-bearing repeat structures and subsequent local amplification could generate substantial FISH signals without requiring each tract to be a fusion vestige. Conversely, the absence of conspicuous ITRs in dysploid lineages remains consistent with end healing followed by limited amplification or loss. Contig-end bias may reflect repeat-associated assembly breakage; the modest nominal sequencing depth (11.6-fold) and predominance of repetitive DNA are likely contributors to the limited contiguity of this draft genome. The centromeric/pericentromeric patterns in *Parvisepalum* and the subtelomeric patterns in *Coryopedilum* and *Pardalopetalum* need not have the same molecular substrate; family-specific multicolor FISH across sections could provide future tests of whether family 2740, or related but distinct repeats, contribute to those patterns.

The differentiation of the 5S-associated sequences offers a further route by which large repetitive domains might arise without the expansion of functional ribosomal gene arrays. In plants, Cassandra retrotransposons incorporate 5S-related sequences and may themselves form tandem arrays (Kalendar et al. 2008; Kalendar et al. 2020). The abundant 524-bp 5S-associated repeat family may instead have arisen through tandem amplification and subsequent sequence divergence, with unequal crossing-over and differential evolution of the non-transcribed spacers contributing to its diversification. Alternatively, a divergent mobile element may have contributed to its origin. Repeat-specific FISH probes for the 524- and 638-bp units, including their spacer sequences, could test whether the remarkable 5S signal diversity observed among slipper orchids partly reflects nonfunctional or divergent repeat families rather than changes in the number of active rRNA gene loci. We previously suggested that some dispersed rDNA FISH signals might reflect retroelement-mediated movement of rDNA-derived sequences (Lan and Albert 2011). A recent synthesis specifically proposed Cassandra as a candidate for the unusually numerous 5S FISH sites in *Paphiopedilum* (Garcia et al. 2024); our sequence evidence motivates testing this proposal with repeat-specific rather than generic 5S probes. Extended homology of the 524-bp repeat to larger consensuses and of the fragment-associated structures to specific Gypsy-labelled families now makes incorporation of rDNA-related components into complex repeats a concrete hypothesis. However, the Earl Grey repeat classifications and short Cassandra alignments do not establish a retrotransposon origin for the 524-bp repeat. The absence of extensive spatial association with family 875 or of generalized telomeric-repeat enrichment near rDNA-related sequences is consistent with the partly independent evolutionary dynamics of 5S, 25S and telomeric FISH signals across sections.

The unusual junctions between partial 5.8S rDNA sequences and telomeric repeats raise the possibility that dispersed rDNA fragments may provide sites for the initiation and subsequent amplification of telomeric-repeat arrays. Their repeated orientation and shared surrounding sequence make this a testable possibility, but the absence of a generalized association, together with the conventional 45S arrays lacking telomeric motifs, argues against an obligatory relationship. Local repeat-family expansion, ectopic exchange and repair-associated insertion are alternatives that chromosome-resolved sequence and multicolor FISH could distinguish. In particular, the distribution of the 524-bp 5S-associated repeat and of the specific 5.8S-associated junction sequences might differ markedly across *Paphiopedilum* sections, creating an opportunity to separate independent repeat proliferation from genuine chromosome-end remodeling.

### Giant genomes and the evolution of gene architecture

Genome expansion can also alter the architecture of individual genes, particularly the length and composition of their introns. Long introns are a recurring feature of large plant genomes, notably in conifers (Nystedt et al. 2013; Stival Sena et al. 2014) and giant-genome lilies. In the 35.6-Gb royal lily genome, transposable elements account for 72.5% of total intronic sequence, with Copia and Gypsy contributing similar intronic fractions despite their unequal genomic abundance (Sun et al. 2025). This establishes an important comparative context for *Paphiopedilum*: accumulation of DNA between conserved coding segments may be a consequence of the same evolutionary balance of insertion, deletion and retention that expands intergenic space, modified by the constraints of transcription and splicing. The unexpectedly long intervals in *Paphiopedilum* expose a computational consequence of this expanded gene architecture: algorithms tuned to the gene architectures of smaller genomes can recover homologous coding segments while failing to join them. The sharp decline in coding sequence bridging near 15 kb is consistent with the specified annotation search constraint, while the gradual change in sequence composition suggests a separate biological continuum. Orthologous gene structures from smaller-genome orchids and full-length RNA sequences could allow the magnitude and history of true intron expansion to be measured.

The repeat landscape in *Paphiopedilum* raises complementary evolutionary questions concerning the proliferation, persistence and genomic distribution of different repeat families. The giant *Fritillaria* genomes have been interpreted in terms of slow DNA removal and retention of many heterogeneous repeat families (Kelly et al. 2015). *Paphiopedilum gigantifolium* likewise exhibits a broad family-abundance spectrum, together with one exceptional satellite-like family originally labelled PLE/Chlamys approaching a gigabase in total length. Its unusually long annotated segments and high representation suggest fruitful tests regarding whether amplification, differential deletion, or the retention of composite repeat structures accounts for its success. The preferential representation of particular repeat families in long putative introns of *P. gigantifolium* suggests that the accumulation and retention of repeats may differ between genomic compartments. Comparisons of repeat-to-consensus divergence and sequence organization could help distinguish these processes. The long putative introns show that relatively complex DNA can recur across the genome without extensive local tandem repetition. The higher-order repeat organization of family 875, for example, motivates a centromeric or ancestral-centromeric satellite hypothesis: fusion and centromere inactivation, translocations or centromere repositioning could leave related arrays at interstitial positions, and local amplification might further alter their extent. Our comparisons with the published SatA oligonucleotides do not establish homology, and relationships to other characterized orchid satellites remain unresolved. Nor do the sequence data establish a centromeric function. Repeat-specific FISH and CENH3 mapping could directly test whether these satellite-like arrays mark active, inactive or unrelated chromosomal domains.

The greater relative representation of CpG dinucleotides in the long putative introns raises the possibility that these regions differ in epigenetic history as well as sequence composition. In plants, DNA methylation silences transposable elements in CG, CHG and CHH sequence contexts, whereas conventional gene-body methylation is predominantly CG and can coexist with transcription **(Takuno and Gaut 2013; Le et al. 2015)**. Intronic insertions create a particularly interesting regulatory conflict: repressive chromatin must constrain potentially harmful repeat activity while allowing the host transcription unit to be completed. In Arabidopsis, IBM2-dependent RNA processing permits transcriptional completion across intragenic heterochromatin, and CHG methylation of intronic elements is associated with proper transcription of affected genes **(Saze et al. 2013; Le et al. 2015)**. Comparable mechanisms could permit the persistence of repeat-expanded introns in giant orchid genomes. Their evolution could alter transcriptional costs, splice-site choice and the chromatin organization of long genes.

There are several ways in which such a history might generate the CpG pattern. Methylated cytosines are susceptible to deamination, contributing to C-to-T substitutions over evolutionary time **(Ossowski et al. 2010)**; elevated observed/expected CpG could consequently reflect younger insertions, reduced cumulative methylation-associated CpG loss in gene-associated sequence, or enrichment for intrinsically CpG-rich repeat families. Both our long gaps and controls remain CpG-depleted relative to an independent-nucleotide expectation, making the result one of relative preservation. Greater CpG availability could provide additional substrates for CG methylation, and its realized consequences will depend on chromatin and non-CG methylation. A repeat-family-specific comparison of intronic and intergenic copies, controlling for divergence and GC composition, could discriminate family composition from positional effects. Native Nanopore methylation calls (if retained signal data permit), bisulfite or enzymatic methyl-sequencing and long-read RNA profiling could then test whether long intervals carry heterochromatic islands traversed by intact transcripts. These experiments could distinguish repeat-associated methylation from conventional gene-body methylation and establish the extent of genuine intron expansion in *P. gigantifolium*. The elevated GC content and CpG observed/expected ratios of long putative introns, together with the preferential representation of particular repeat families, provide a basis for selecting candidate loci for these investigations.

### Chromosome restructuring and evolutionary diversification

Incorporating Stebbins’ perspective (Stebbins 1971), *Paphiopedilum* becomes a candidate system in which dysploid series and chromosomal repatterning may contribute to speciation by creating structural heterozygosity and reducing gene flow between karyotypic variants. This possibility is strengthened by the genus’ ecological and evolutionary context. Natural hybridization both ancient and recent is broadly documented in *Paphiopedilum* (Jiang et al. 2025; Górniak et al. 2025; Wei et al. 2025; Vu et al. 2020), and hybridization between lineages with differing chromosome architectures can expose meiotic incompatibilities that impose strong selection for karyotype stabilization or for rearrangements that improve pairing. Meanwhile, many species are local endemics with fragmented distributions (cf. (Averyanov et al. 2003)), conditions under which drift and local selection (Wright 1931) can facilitate the fixation of rearrangements that might be purged in large, well-mixed populations (Lande 1979; King 1993).

Meiotic behavior provides a natural bridge between the origin of a new chromosome arrangement and its evolutionary persistence. Studies of *Paphiopedilum* hybrids have revealed multivalents and autosyndesis, with pairing affinities reflecting relationships among genomes (Lee et al. 2011). A fission or fusion that is tolerated in a homozygote may alter pairing, segregation and fertility in a heterozygote. A second bridge is molecular: plant telomerases differ in substrate requirements (Fitzgerald et al. 2001), and *Arabidopsis* experiments show that telomeric-repeat seeds can facilitate new chromosome ends (Nelson and Lamb 2011). The establishment of a transmissible chromosome also depends on a functional centromere and kinetochore, with CENH3-associated chromatin central to centromere identity (Naish and Henderson 2024). These mechanisms suggest a testable two-stage model: end stabilization permits survival of a rearranged chromosome, while centromere function and meiotic behavior determine its transmission. Comparative analysis of telomerase substrate preferences, CENH3 localization and segregation in hybrids could reveal whether particular *Paphiopedilum* lineages differ in the ease with which such configurations become established.

These considerations unite two spatial scales of repeat evolution. Chromosome-level FISH reveals the position and relative extent of repeat domains, whereas the draft *P. gigantifolium* genome exposes repeat-family diversity and the sequence composition of DNA between recognized coding segments. We envisage a genome in which repeat accumulation, local chromatin states and the selective consequences of structural change interact: repetitive DNA can expand within a gene, in intergenic neighborhoods or near chromosome ends, with different consequences for transcription, repair and transmission. The enrichment of particular LTR-like families in long putative introns, contrasted with telomeric-repeat accumulation in coding-poor regions, illustrates how different repeat families can shape distinct genomic compartments. Chromosome-scale assemblies, repeat-resolved probes, direct measurements of telomere function, meiotic pairing and transcription would permit testing these predictions across the major lineages of *Paphiopedilum*. In this reciprocal framework, our comparative cytogenetic evidence constrains hypotheses of repeat origin and persistence, and the *P. gigantifolium* genome reveals sequence-level proliferation far beyond individual FISH-resolved loci. The draft genome extends a fusion-and-healing model by identifying candidate repeat-mediated amplification mechanisms; it also challenges any requirement that telomeric, rDNA and potential centromere-derived repeats always spread together. Neither this single genome nor comparative FISH alone establishes their causal order. The most interesting and discriminating experiments would combine motif- and family-specific FISH, rDNA probes, CENH3 localization, and long-read chromosome-resolved assemblies across lineages with contrasting karyotypes. More generally, the distinction between the molecular generation of a repeat-rich chromosomal configuration and its evolutionary persistence is central to interpreting the origin of karyotypic diversity. Chromosome-number change, redistribution of repetitive DNA and genome expansion are related but remain partly independent dimensions of that diversity.

Testing these ideas directly is now becoming feasible as genomic resources mature. In Cypripedioideae, emerging genomic datasets provide concrete opportunities for integration, including expanded comparative cytogenetic analyses of *Phragmipedium* and the generation of chromosome-level nuclear assemblies to test whether interstitial telomeric repeats in *Paphiopedilum* coincide with rearrangement junctions, conserved synteny breakpoints, centromere relics, or subtelomeric duplication mosaics. Ongoing genome projects focused on chromosome-level assemblies for *Phragmipedium kovachii* (Atwood et al. 2002) and *Mexipedium xerophyticum* (Albert and Chase 1992) - undertaken by the senior author and collaborators - are well positioned to address these questions.

## Data Availability

The CoGe-equivalent analytical assembly is archived under ENA project PRJEB132110 (study ERP210933), assembly GCA_990212497. The original full Flye assembly (19,212,224,477 bp) will be archived separately in Zenodo. Earl Grey repeat coordinates and the consensus library are included in an associated Zenodo replication archive. The analytical assembly and CDS annotation are also available via CoGe genome 69464 (https://genomevolution.org/coge/GenomeInfo.pl?gid=69464), version 1.0. Supplementary File S1 contains extended methods, results and supplementary figures; the supplementary tables are supplied as CSV files and indexed by table number. The computational archive contains source-derived tables, sequence-validation results and scripts.

## Supporting information

Supplementary tables and data, part 1

Supplementary tables and data, part 2

## Acknowledgments

We acknowledge Michaela Richter for generating the *Paphiopedilum gigantifolium* genome assembly and annotation, and Christopher Page for databasing the genome assembly. ChatGPT (OpenAI) assisted with computational script development, data reconciliation, visualization and manuscript revision. The authors are responsible for checking the analyses, interpretations and final text.

## Author Contributions

The project was conceived and led by VAA. TL generated all cytological data. JM performed BUSCO analyses. CL assisted with plant procurement and provided other materials and financial support. TL and VAA wrote the paper. All authors reviewed the final version of the manuscript.

