## Supplementary materials for "Telomeric repeat remodeling and dysploid evolution in slipper orchids: insights from comparative cytogenetics and a giant genome"

### Supplementary File S1

*Extended methods, results and supporting figures*

This supplementary file provides extended methods and results and Figures S1–S36. Our original Flye assembly assessment is distinguished from sequence analyses of the CoGe ID 69464 reference genome, which is the version archived in ENA (PRJEB132110 and ERP210933).

#### 1. Chromosomal distribution of telomeric repeats

The following descriptions expand the chromosomal phenotypes illustrated in main text Figure 8 and defined in Table 2. The proposed mechanisms describe possible origins and subsequent histories of the signals rather than established evolutionary transitions. Detection of telomeric repeats at a chromosomal site does not establish telomeric or centromeric function.

##### *1.1. Conventional terminal localization*

**Type I — Conventional terminal telomeres.** Dot-like signals are confined to both chromosome ends. This phenotype is consistent with maintenance of an ancestral distribution, stabilization of newly formed ends without extensive internal repeat accumulation, or subsequent loss of internal tracts. It therefore does not exclude historical rearrangement.

##### *1.2. Centromeric and pericentromeric repeat accumulation*

**Type II — Single centromeric dot.** A discrete telomeric signal is localized to the centromeric region, often with one signal on each sister chromatid. A small tract may have arisen by insertion or retention of telomeric DNA near a break, with limited subsequent amplification.

**Type III — Multiple centromeric or pericentromeric dots.** Two or more discrete signals occur in centromeric and pericentromeric regions. Repeated insertion, local duplication or dispersal of motif-bearing sequences could explain the multiplicity of sites.

**Type IV — Centromeric band.** A band-like signal is centered on the cytologically identified centromere. Local expansion of telomere-like DNA within centromere-associated repeats could generate this phenotype; the signal does not identify the functional centromere.

**Type V — Pericentromeric band.** A strong band occurs adjacent to the centromere. Amplification in the flanking repeat-rich DNA could follow local insertion or redistribution of telomeric motifs.

**Type VI — Pericentromeric bands on both arms.** Two strong bands occur on opposite sides of the centromere. Duplication of repeat-bearing blocks or amplification in both pericentromeric regions could generate this pattern.

##### *1.3. Chromosome ends lacking detectable telomeric signals*

**Type VII — Apparent chromosome ends without detectable telomeric repeats.** Recent breakage, delayed healing or telomeric tracts below the detection limit could account for this phenotype. The absence of a detectable signal alone does not establish that a chromosome end is uncapped.

##### *1.4. Subtelomeric repeat accumulation*

**Type VIII — Subtelomeric dots.** Discrete signals occur inward from the chromosome ends. Repair-associated insertion, local sequence exchange or rearrangement could place small tracts of telomeric DNA in these regions.

**Type IX — Small subtelomeric band.** A small band-like signal occurs inward from a chromosome end. Local amplification of a motif-bearing tract could increase its cytological visibility.

**Type X — Strong subtelomeric band on one arm.** One arm carries a large accumulation of telomere-like DNA. This asymmetry may reflect distinct histories of repeat seeding, amplification or loss at the two ends.

**Type XI — Subtelomeric bands of different sizes.** A small band occurs at one end and a strong band at the other. Different levels of local amplification or repeat turnover could produce these unequal signals.

**Type XII — Strong subtelomeric bands on both arms.** Large subtelomeric accumulations occur at both ends. Amplification at both ends, potentially accompanied by exchange among chromosome-end neighborhoods, provides one possible explanation.

#### 2. Comparative cytogenetics of telomeric and ribosomal DNA

##### *2.1. Comparative data and statistical analyses*

We matched the species and sectional assignments in Table 1 of (Lan and Albert 2011) to those of the present study. Thirty-six species were shared between the surveys (37 species in the rDNA study and 41 in the telomeric-repeat survey); *P. lowii* occurred only in the rDNA study and five species only in the telomeric-repeat survey. Historical chromosome-count discrepancies concerned *P. moquetteanum* ($2n = 34$ versus 32) and *P. sangii* ($2n = 38$ versus 28). The count used here for *P. moquetteanum* is $2n = 34$; *P. sangii* retains $2n = 28$. The two additional elements in *P. henryanum* are provisionally interpreted as supernumerary chromosomes. Table S2 preserves the historical telomeric-survey chromosome numbers alongside the corrected counts. Neither correction changes the dysploid classification or ITR status. Exclusion of the two species with historical count discrepancies or of the species with Type VII alone did not alter the qualitative conclusions (Table S3). The same individual plants were examined in both surveys, but the separate hybridizations do not identify corresponding chromosomes across experiments.

We scored ITR occurrence from Types II–VI and VIII–XII and evaluated nine traits: occurrence of more than two 25S signals, 25S signal count, minimum visible 5S count, major 5S count, the difference between visible and major 5S counts, the number of 5S–25S colocalized signals (as defined by (Lan and Albert 2011)), occurrence of subtelomeric 25S sites, 5S-NTS polymorphic sites and dysploid status (ordinary chromosome number greater than 26, excluding putative supernumerary chromosomes). Binary traits were evaluated by two-sided Fisher exact tests and count or ordinal traits by two-sided Mann–Whitney tests with tie-corrected asymptotic probabilities. To assess the influence of shared taxonomic history, we enumerated all 3,150 assignments of ITR status preserving the number of ITR-positive taxa in each section. The statistic was the sum of section-mean-centered trait values among ITR-positive taxa; the two-sided exact probability was the fraction of assignments with an absolute statistic at least as large as observed. Holm correction was applied separately to the nine pooled and nine section-conditioned tests. Sections with invariant ITR status contribute no within-section information.

##### ***2.2. Associations between chromosomal repeat distributions***

The clearest pooled association was between ITR occurrence and 25S signal count (unadjusted $P = 0.000252$; Holm-adjusted $P = 0.00227$). Total visible 5S, major and minor 5S sites and 5S-NTS polymorphism showed no pooled association. The number of colocalized 5S and 25S signals was higher in ITR-positive species (mean 2.75 versus 1.00; unadjusted $P = 0.00586$), but the association did not survive section-conditioned Holm correction. This metric describes proximity of the two rDNA probes, not of rDNA to telomeric DNA. Among ITR-positive species, four of six with exclusively centromeric or pericentromeric ITRs and six of nine with exclusively subtelomeric ITRs had more than two 25S signals; the single mixed-domain species had two. Within the 22 species with ordinary $2n = 26$ (including *P. henryanum*), 10 of 15 ITR-positive and one of seven ITR-negative species had additional 25S signals (unadjusted Fisher $P = 0.0635$). Across the 36 species, the pooled negative association between ITRs and dysploidy (one of 14 dysploid versus 15 of 22 $2n = 26$ species; unadjusted Fisher $P = 0.000431$) also disappeared after conditioning on section. No section-conditioned test was significant after Holm correction. These comparisons reveal contrasting patterns of telomeric and ribosomal repeat redistribution within the genus, with the pooled association between 25S and telomeric signals partly reflecting taxonomic structure (Tables S2, S3).

#### 3. Genome assembly and conserved gene recovery

##### *3.1. Assembly characterization and BUSCO assessment*

Assembly length and contiguity from Flye (Kolmogorov et al. 2019) v2.9.3, using --nano-hq, automatic overlap and one polishing iteration, was checked against sequence-length and composition data from BlobToolKit v4.5.3 (Challis et al. 2020). We calculated Nx, Lx and auN (the sequence-length-weighted mean contig length); GC content was obtained by weighting contig-specific GC fractions by contig length. The 200,000 longest contigs were uploaded to CoGe (genome ID 69464) to accommodate the platform limit, and their identifiers and lengths were reconciled with the original FASTA index. Original assembly characterization and genome-mode BUSCO were performed on the full Flye assembly; the coordinate-based analyses of repetitive DNA and gene architecture use the CoGe contig inventory. Initial Earl Grey annotation (Baril et al. 2024) used the full assembly. Read lengths and quality were characterized with NanoStat (De Coster et al. 2018) and Nanoq (Steinig and Coin 2022).

DNA extraction followed the PacBio Arabidopsis protocol with Short Read Eliminator size selection. The published laboratory procedure (Fleck et al. 2024) uses BioNano NIBuffer nuclei enrichment followed by Carlson lysis, chloroform/isoamyl-alcohol extraction and QIAGEN Genomic-tip purification; Short Read Eliminator cutoff was expected at ~25 kb. The ligation protocol used SQK-was LSK114 (V14, R10.4.1 chemistry). SUP basecalling used Dorado 7.3.9.

We assessed conserved gene recovery with BUSCO v5.4.3 (Manni et al. 2021) using embryophyta_odb10 (1,614 groups, 50 reference genomes) and liliopsida_odb10 (3,236 groups, 15 reference genomes), both released on 10 September 2020. Genome-mode analyses used MetaEuk (Levy Karin et al. 2020); the available configuration specifies a maximum intron parameter of 90 kb and a maximum sequence length of 120 kb. The precise MetaEuk version is not recorded in the available summary. Both protein-mode analyses used 51,002 predicted proteins comprising 11,884,102 amino-acid residues, as recorded in the historical HMMER logs. All four analyses used 16 threads. Ortholog-group statuses were reconciled across genome and protein modes separately for each lineage, and contig identifiers of reported genome-mode hits were compared with the CoGe inventory. BUSCO was not rerun on CoGe. The embryophyta_odb10 and liliopsida_odb10 datasets overlap biologically and are not independent replicates. The snail plot depicts contiguity and base composition of the analytical assembly (Figure S1); genome-mode BUSCO recovery is shown separately (Figures S32, S33).

##### ***3.2. Assembly characteristics and conserved gene recovery***

The CoGe analytical assembly spans 19,039,288,796 bp in 200,000 contigs, with N50 = 252,356 bp and a longest contig of 2,652,015 bp. Length-weighted GC content is approximately 35.30%, and no ambiguous bases were detected in the archived sequence census for these contigs. All reported genome-mode BUSCO hits occur on retained contigs. The corresponding full Flye assembly metrics are provided in Table 3 of the main article (Tables S4, S5, S41). The full assembly N90 and L90 were 47,926 bp and 86,405 contigs, respectively; 56,999 contigs at least 100 kb long comprise 15,201,908,716 bp (79.13%).

The seven Nanopore flow cells generated 222.99 Gb in 54,817,249 reads. Our first four cells contributed 174,388,174,151 bp in 42,324,303 reads, with a pooled read N50 of 11,992 bp, mean read length of 4,120.3 bp, median read length of 1,564 bp, mean Q of 11.3 and median Q of 15.0. Subsequent cells contributed 48,597,881,884 bp in 12,492,946 reads (pooled N50 14,868 bp, mean 3,890 bp, median 1,040 bp, mean Q 10.0, median Q 13.9). Of these later reads, 9,847,962 (78.8%) exceeded Q10, representing 40.0065 Gb; 2,280,660 reads exceeded 5 kb, 1,399,076 exceeded 10 kb, 246,370 exceeded 30 kb, 53,216 exceeded 50 kb, 2,321 exceeded 100 kb and two exceeded 1 Mb. The total nominal sequence yield is 11.61-fold the full assembly span. The combined mean read length calculated from total bases and reads is 4,067.81 bp. Across the seven flow cells, the approximate read-count-weighted mean quality score is 11.02, calculated from the rounded group means.

Genome-mode BUSCO recovered 76.3% complete ortholog groups in the land-plant dataset (73.1% single-copy, 3.2% duplicated, 13.7% fragmented, 10.0% missing) and 69.9% in the monocot dataset (66.8% single-copy, 3.1% duplicated, 15.6% fragmented, 14.5% missing). Protein-mode completeness was appreciably lower, at 46.3% and 41.0%, respectively (Figure S32). Of the groups complete in genome mode, 497 of 1,231 (40.4%) and 998 of 2,262 (44.1%)

were fragmented or missing in protein mode (Figure S33). Because all contigs bearing genome-mode hits are represented in CoGe, these discrepancies motivate further examination of the underlying gene models. Neither BUSCO prediction set is direct evidence of complete, correctly spliced genes; nevertheless, partial predictions can retain informative homologous coding sequence for sequence-based synteny and synonymous-divergence analyses.

#### 4. Genomic abundance and organization of repetitive DNA

##### *4.1. Genome-wide repeat composition*

Across the full 19,212,224,477-bp Flye assembly, Earl Grey (Baril et al. 2024) produced 9,380,676 repeat records representing 1,311 family labels with a summed annotated length of 18,489,626,433 bp (96.24% of assembled sequence). This sum includes overlapping annotations and is not a nonredundant coverage estimate. Full-assembly percentages use 19,212,224,477 bp; the following CoGe estimates use 19,039,288,796 bp. The summed annotated length of family RND-5_FAMILY-875 is 934,545,769 bp (4.86% of the full assembly).

The CoGe reference contains 99.10% of the original assembled sequence, including all 4,448 reported genome-mode BUSCO hit records. Repeat annotations on these contigs comprise 9,240,744 records assigned to 1,311 family labels. Their summed length is 18,320,568,665 bp (96.23% of the CoGe sequence), whereas their union occupies 17,782,850,976 bp (93.40%). Nineteen families individually occupy at least 100 Mb of nonredundant sequence. The largest family, RND-5_FAMILY-875, occupies 918.00 Mb and has 121,043 annotated segments with a median length of 5,395 bp (Figures S2, S3; Tables S6–S8). The longer segment-length distribution of family 875 relative to the other repeat groups is consistent with extensive repeated sequence blocks, although individual annotations do not necessarily correspond to intact elements. The repeat classifications are provisional.

##### *4.2. Telomeric motif abundance and spatial distribution*

Telomeric-repeat identification was performed using TIDK v0.2.65 (Brown et al. 2025). The full Flye assembly was searched using the following command, with the input FASTA and output directories specified locally:

```
tidk search --string TTTAGGG --output paphiopedilum_TTTAGGG --dir ~/tidk_out
~/Downloads/Paphiopedilum_gigantifolium_flye_assembly.fasta
```

The default window size of 10,000 bp was used. The resulting data file contained separate counts of the forward motif (TTTAGGG) and its reverse complement (CCCTAAA). Their sum was used as the telomeric motif count for each physical window. The original full-assembly search yielded 2,097,027 window records on 294,358 contigs, comprising 5,339,814 forward and 5,406,254 reverse-complement motifs. All downstream coordinate-based telomeric-repeat analyses were restricted to the contigs represented in CoGe 69464.

The minimum contig-length criterion for positional visualization was defined operationally as at least 50 TIDK windows, including any shorter final window, corresponding to contigs longer than 490 kb. Of the 5,900 eligible contigs, the 50 with the highest maximum motif counts in individual physical windows were selected for visualization. The selected contigs were represented by 3,767 physical windows in total.

For relative-position normalization, each physical window i was assigned to display bin $b_i$ = np.rint((i/(n−1))*99), where n denotes the number of windows on the contig and i ranges from zero to n−1. Division preceded multiplication in the numerical implementation. The maximum motif count among windows assigned to each display bin was retained, with zero assigned to bins lacking source windows. Display bins 0–9 and 90–99 were designated end-proximal and bins 10–89 internal. These display-based definitions were distinguished from the physical-window midpoint definitions used for statistical inference.

Within each contig, scaling parameters were calculated exclusively from the 80 internal display bins. For a raw bin count x, the scaled value was calculated as $z = \text{clip}[(x-m)/(Q_{0.90}-m), 0, 3]$, where m and $Q_{0.90}$ denote the median and 90th percentile of the internal raw counts, respectively. If $Q_{0.90}$ did not exceed the median, the 99th percentile was specified as the alternative scaling reference; this fallback was not required for the selected contigs.

The internal retention threshold was calculated as the 98th percentile of the 80 clipped and scaled internal values. Internal bins were retained when their scaled values were positive and greater than or equal to this threshold. Because clipping can generate tied extreme values, the procedure can retain more than 2% of the internal bins. Q0.98 is therefore a within-contig visualization threshold, not a statistical significance threshold or false-discovery-rate criterion.

The outer ten display bins at each end were visualized using raw motif counts on a separate power scale with an exponent of 0.45 and an upper saturation limit corresponding to the 99.5th percentile (452.045 motifs). This scale is independent of the internal scaled values. Contigs were ordered in the heatmap by their maximum raw internal motif count.

Sensitivity analyses retained the same contig set, positional projection, scaling procedure and clipping limits while varying only the internal retention threshold. The numbers of retained internal bins were 256, 196, 128 and 83 at Q0.95, Q0.97, Q0.98 and Q0.99, respectively. At every threshold, all 38 internal display bins containing at least 25 motifs, all eight containing at least 50 motifs and all six containing at least 100 motifs were retained. Thus, identification of the strongest internal concentrations was insensitive to the choice of relative visualization threshold (Figure S5; Table S16).

The original TIDK window counts, relative-position matrices, physical source-window mappings and analytical scripts are included in the associated reproducibility archive.

The CoGe-wide motif census comprises 2,002,669 nonoverlapping physical windows, retaining shorter final windows, with 10,251,938 complete canonical telomeric motifs (5,095,689 TTTAGGG and 5,156,249 CCCTAAA). Of these motifs, 2,282,259 belong to uninterrupted runs of at least two copies and 11,809 to runs of at least ten copies within windows. The independent whole-contig census, which permits arrays to cross window boundaries, identifies 11,925 maximal arrays of at least five copies, 525 of at least ten and 34 of at least 50; the longest comprises 487 repeats. Of the 525 arrays, 524 occur on contigs represented by fewer than 50 windows and 396 have midpoints outside the outer 10% at either end (Figure S7; Table S12). Thus, motif abundance in a window and the presence of a long uninterrupted array need not coincide.

The 5,900 contigs represented by at least 50 windows and their 403,258 source windows are all included in CoGe. The strongest end-proximal enrichments persist when only complete 10-kb windows are compared and when the width of the end-proximal regions varies (Figures S4, S6; Tables S9–S11). The 50 long contigs selected for the heatmap show prominent internal peaks under all tested visualization thresholds for bins containing at least 25 motifs (Figure S5; Table S16). The two strongest internal windows contain 509 and 468 motifs but no annotated CDSs, and each has a longest uninterrupted run of five copies (Figure S34; Tables S12, S17). These patterns establish contig-scale organization, not chromosome-end localization.

##### *4.3. Molecular architecture of telomere-associated family 2740*

Family 2740 occupies 115,253,160 bp (0.61% of CoGe). It overlaps 98.57% of the sequence comprising uninterrupted arrays of at least five copies, including the entirety of all 34 arrays of at least 50 copies. Motif density increases from 0.274 to 46.530 motifs/kb between windows without family-2740 annotations and those with greater than 95% coverage. In the stratified probability sample of genomic windows, individual motifs within annotated family intervals were counted and weighted by the inverse of their original inclusion probabilities. Contributions from omitted contigs were set to zero when estimating the CoGe total. Dividing this design-based (Horvitz–Thompson) estimate by the exact in-window motif count gives 46.58% (95% sampling interval 44.22–48.93%). Thus, nearly half the counted telomeric motifs occur in a repeat family covering less than 1% of the assembly (Figure 13; Table S13).

The 16 selected structures on 15 contigs span 18.8–33.9 kb and contain 143–1,035 internal motifs, bounded by paired direct repeats. The best-frame translations of their homologous internal regions are interrupted; the sequence organization is consistent with LTR-like structures but does not establish autonomous mobility or the genome-wide frequency of intact elements (Table S14).

##### *4.4. Telomeric repeats in relation to coding regions and duplicated genes*

The strongest internal concentrations of telomeric motifs are associated with regions containing little recognized coding sequence. The 128 source windows corresponding to the selected internal heatmap peaks contain no annotated CDSs; the candidate-window contrast, however, was not significant after multiple-testing correction. Across the broader set of internal windows containing at least ten motifs, CDS occurrence averaged 0.83% compared with 2.16% among matched windows (equal-contig weighting; Holm-adjusted $P = 0.008$). Contrasts in distances to predicted gene models were consistent with this association (Figure S8; Tables S15–S17).

CoGe self-SynMap (Tang et al. 2011) recovered 8,997 distinct CDS-feature pairs corresponding to 2,845 parent-model pairs. Multiple anchors can therefore belong to the same gene pair; 303 blocks contain at least three parent models on each side. At *Ks* 0–2, including zero, 2,916 feature pairs and 1,855 parent-model pairs remain (Figures S9–S11; Table S18).

The depletion of telomeric motifs in internal anchor-containing windows is substantially attenuated when comparisons are restricted to CDS-positive windows (Figure S12; Table S19). After adjustment for coding occupancy and relative contig position, the all-anchor difference is −0.132 motifs per window (Holm-adjusted $P = 0.273$). When the entire spans of syntenic blocks are considered, depletion persists both across internal windows (−0.402 motifs per window; Holm-adjusted $P < 0.001$) and within internal CDS-positive windows (−0.223; Holm-adjusted $P = 0.018$; Figure S13; Table S20). These comparisons distinguish the association with coding segments from that with the larger genomic regions containing them.

##### *4.5. Higher-order tandem organization of family 875*

The satellite-like family 875 contains a reconstructed repeat unit of approximately 349 bp. In 34 selected genomic windows, 865 monomer-like sequences were recovered; successive monomer starts were separated by a median of 348 bp. Mean identities of adjacent and alternate monomers were 64.6% and 72.8%, respectively, with alternate monomers more similar in every window. These observations support an approximately 698-bp higher-order repeat (Figure 14; Table S21). Comparisons with the published SatA oligonucleotides do not establish sequence homology; they cannot exclude more divergent relationships.

##### *4.6. Diversification of ribosomal DNA-associated repeats*

Among 422,713 consecutive nonoverlapping same-strand 5S-like alignment pairs, 213,012 have spacings of 500–550 bp. All eleven native queries recover a modal spacing of 524 bp; 42,951 similarly spaced runs occur on 6,167 contigs. The 241 shorter repeat units in the probability sample have weighted mean alignment coverage of 99.18% and identity of 81.89% to the 638-bp native reference (Figure 15; Tables S22, S23). An estimated 41.2% contain a reference-only alignment gap of 100–130 bp, consistent with the difference in unit length but not establishing its evolutionary direction. Screening against 17 reported published Cassandra references yielded 10,132 accepted local alignments involving 13 reference identifiers, all at most 83 bp; extended element-wide homology was not detected (Figure S14; Table S23).

Twelve ordered, same-strand 18S–5.8S–25S coding-region spans occur on eleven contigs (Figure S15; Table S27), and the two independently reconstructed ITS-to-ITS repeat intervals of approximately 13.9 kb contain no exact telomeric motifs (Table S24). In contrast, five partial 5.8S-like fragments account for 1,171 of 1,341 downstream motifs within the 5-kb flanks (Figures S17, S35; Table S25). More broadly, matched-window comparisons show depletion around 5S-related sequences (−1.32 motifs per 10 kb; 3,039 contigs; 95% interval −1.50 to −1.19) and no clear enrichment around partial 5.8S-like sequences (−0.92; 86 contigs; −8.25 to 5.55; Figure S16; Table S26). The four extended fragment-associated repeat structures show substantial correspondence with larger repeat families in both the annotation coordinates and sequence alignments (Figure S18; Table S42). These results distinguish the extensive diversification of 5S-associated repeats from the localized juxtaposition of telomeric motifs and particular 5.8S-related fragments.

##### *4.7. Spatial differentiation of repeat families*

The satellite-like family 875 and telomere-associated family 2740 occur together on 644 contigs, but their annotated intervals do not overlap. For family 2740, the observed/expected coverage ratio outside family-875 boundaries is 0.52 within 1 kb and 1.14 at distances of 1–10 kb (95% contig-bootstrap interval 0.97–1.31 for the latter). Ratios within 1 kb are 0.24 for the 524-bp rDNA-associated repeat families and 0.36 for the larger rDNA-associated families. No uninterrupted telomeric array of at least five copies or nonredundant rDNA-hit midpoint falls within family-875 annotations, and no array of at least 50 copies occurs on a family-875-bearing contig. Nevertheless, direct sequence comparisons confirm both expected repeat families at 124 of 144 selected close junctions (Figures S19, S20; Tables S28–S30). Distinct repeat systems can therefore occur close together on assembled contigs without obligatory co-amplification. The selected junctions establish local sequence relationships rather than their genome-wide frequency.

#### 5. Gene architecture in a giant genome

##### *5.1. Reconstruction of conserved coding sequences*

All 3,332 matched complete single-copy genome-mode BUSCO loci and their 19,781 consecutive coding-segment junctions occur on CoGe contigs. Protein-mode recovered BUSCO sequences are consistent with the CoGe proteome. A single gene model recovering at least half of each flanking coding segment bridges 4,569 of 6,174 gaps of 15 kb or less and 21 of 1,049 longer gaps in Embryophyta; the corresponding Liliopsida counts are 8,235 of 10,834 and 31 of 1,724. When restricted to GT–AG boundaries, the counts are 401 of 550 and two of 72, and 714 of 951 and two of 126, respectively (Figures 16A, S25; Tables S33, S34).

Locus-level adjusted odds of protein-mode BUSCO failure are approximately 10.92 and 17.35 times higher in loci with a maximum gap exceeding 15 kb. Complementary partial predictions are also more frequent among loci not recovered as complete in protein mode, and stricter criteria for recovery immediately adjacent to the two boundaries reproduce the decline (Figures S21–S26; Tables S31–S34). The abrupt change in bridging near 15 kb corresponds to the intron-length parameter recorded for GeMoMa; this is a computational constraint rather than an inferred biological threshold or a strict limit on CDS gaps in the resulting annotation. Only a minority of

MetaEuk-predicted gaps have conventional GT–AG boundaries (Figure S36), and homology-derived boundaries do not establish splicing.

##### *5.2. Nucleotide composition of expanded putative introns*

The sequence analysis comprises 14,079 distinct predicted coding-segment gaps and 39,614 nearby control intervals on CoGe contigs. For each gap, up to three same-length controls were sampled within 100 kb on the same contig, outside predicted BUSCO model envelopes; none overlaps a reconstructed CoGe CDS or coding-model span. The controls represent nearby genomic DNA rather than experimentally established intergenic sequence. Comparisons average controls within gaps and contrasts within contigs, weighting contigs equally.

Among the 1,651 matched gaps longer than 15 kb on 1,103 contigs, GC content is 40.05% versus 36.47% in controls (difference +3.57 percentage points; 95% interval 3.38–3.76). CpG observed/expected is 0.593 versus 0.393, indicating greater CpG representation relative to the individual nucleotide frequencies; both groups remain depleted relative to the independent-nucleotide expectation. GC and CpG differentiation emerge below the 15-kb annotation parameter and extend across it (Figures 16B, C, S27, S28, S31; Table S35). Long gaps also have greater GC content than shorter gaps within the same predicted loci (Figure S30; Table S36). The long-gap central tiles show greater local sequence diversity, reduced short-word recurrence and lower short-range nucleotide identity compared with matched controls (Figures S27, S29, S31; Tables S35, S37).

##### *5.3. Local sequence complexity and recurrence across contigs*

Despite this lower local repetition, exact 15- and 21-mer sequences recur across more contigs among the long-gap tiles than among their matched controls at a Jaccard similarity threshold of 0.20 (first-draw Holm-adjusted permutation $P = 0.0024$ and $0.0006$; repeated draws and exclusion of large clusters assess robustness; Figure S31; Tables S38, S39).

##### *5.4. Preferential representation of individual repeat families*

Total nonredundant repeat coverage is 75.12% versus 93.56% in controls, and Gypsy-labelled repeat coverage is 52.58% versus 65.09%. In contrast, 52 positively associated families pass both multiple-testing correction and contig-level sign-flip sensitivity; the five strongest positive coverage contrasts involve Gypsy-labelled families (Figure 17; Table S40). Thus, the sequence composition of exceptionally long putative introns reflects differential representation of repeat families rather than a general excess of repetitive DNA. Experimental transcript evidence is required to establish splicing.

### Supplementary figures

**Figure S1. Contiguity and base composition of the CoGe 69464 draft assembly.** The circular snail plot divides the length-ranked contig inventory into 1,000 equal-span bins. The plot summarizes assembly span, contig lengths, cumulative contig counts and length-weighted GC content; N50 and N90 are marked. The analytical assembly contains 19.039 Gb in 200,000 contigs (Table S4).

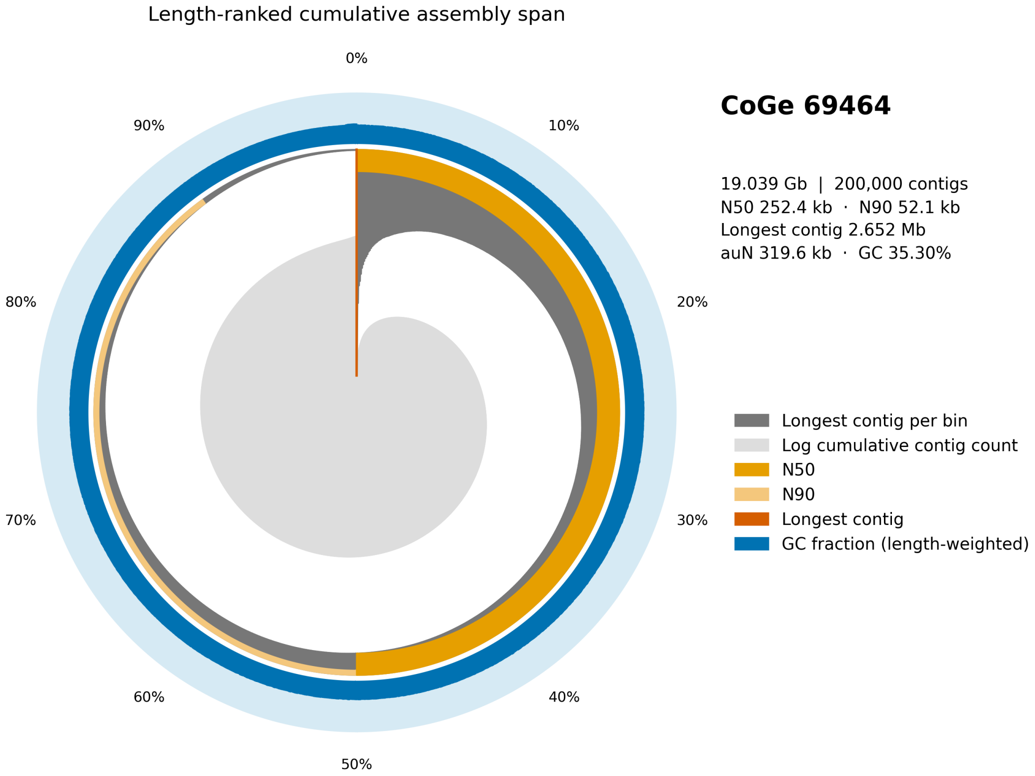

**Figure S2. One satellite-like family greatly exceeds the abundance of other repeat families.** The 30 largest repeat families are ranked by nonredundant genomic coverage in CoGe 69464. Colors indicate the original provisional Earl Grey classifications. Family RND-5_FAMILY-875 occupies 918 Mb (4.82% of the assembly), more than three times the coverage of the next-largest family. The dotted line marks 100 Mb (Table S6).

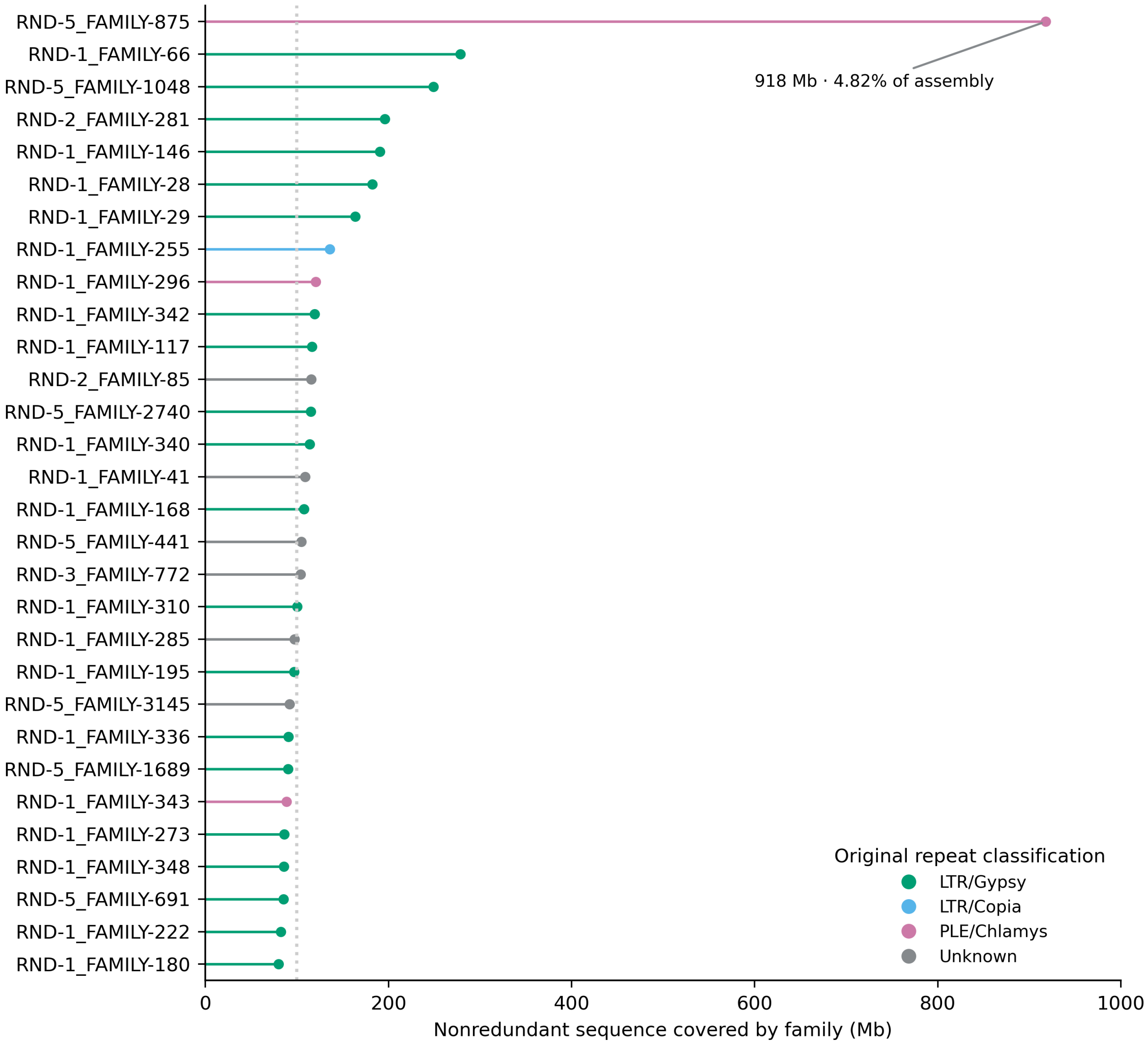

**Figure S3. Family 875 is characterized by unusually long annotated repeat segments.**
Cumulative distributions of annotated segment lengths for all repeats, Gypsy-labelled repeats, other PLE/Chlamys-labelled repeats and family 875. Each curve is weighted by the number of annotation records, and the horizontal reference denotes the median. Annotation lengths do not necessarily represent complete repeat elements (Table S6).

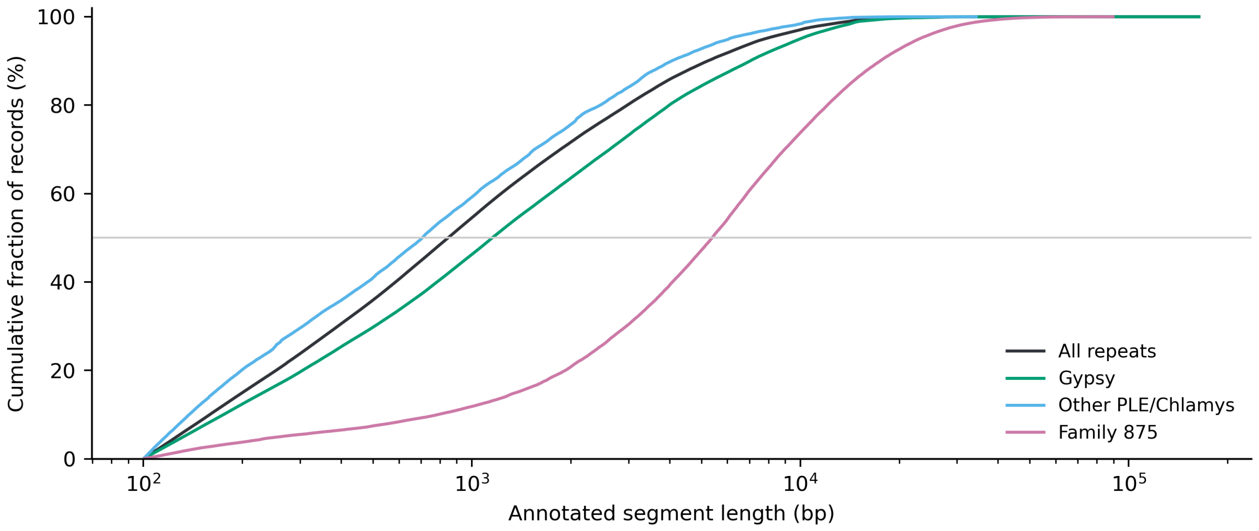

**Figure S4. The highest telomeric-motif concentrations are preferentially associated with the ends of long contigs.** Among the 5,900 contigs represented by at least 50 windows, windows were assigned by midpoint to the outer 10% at either end or the central 80%. (A) Ratio of the proportion of end-proximal windows meeting each motif-count threshold to the corresponding internal proportion. (B) Difference in these proportions, expressed as additional hits per 10,000 end-proximal windows, with 95% contig-bootstrap intervals. Comparisons are shown with shorter final windows included and using only complete 10-kb windows. The reference lines denote equal frequencies. Circular-shift tests assess end-proximal enrichment (Table S9).

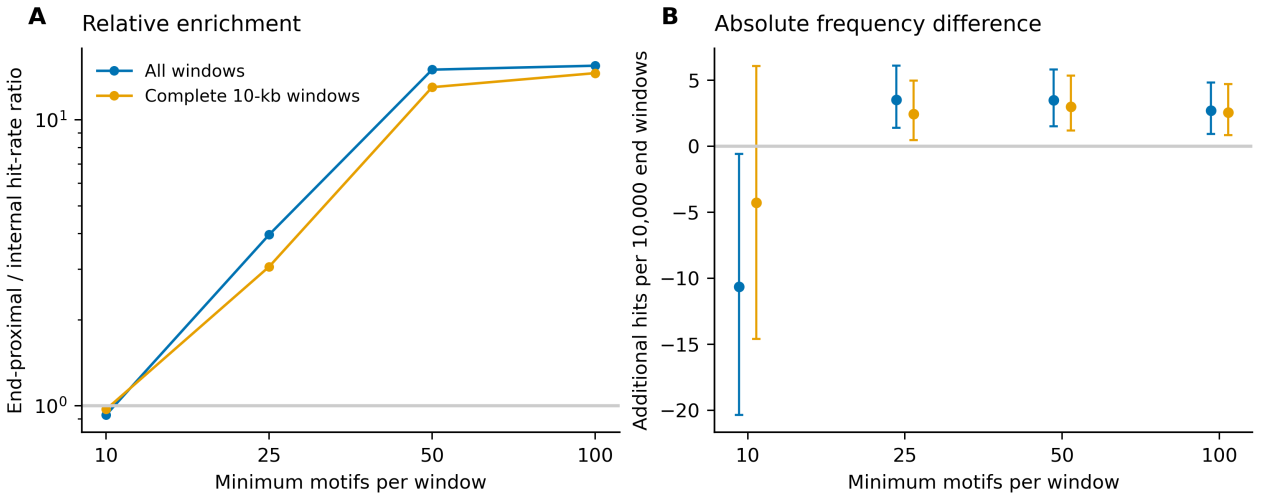

**Figure S5. Prominent internal telomeric-motif concentrations persist across heatmap visualization thresholds.** For the 50 selected long contigs in Figure 11, positive within-contig scaled values were retained at or above the indicated quantile in the central 80% of the 100 display bins. (A) All retained internal display bins and those whose maximum source-window count is at least ten motifs. (B) Internal bins containing source-window maxima of at least 25, 50 or 100 motifs. These stronger peaks are unchanged across the tested cutoffs. The vertical line marks the 98th-percentile display filter used in Figure 11; this is not a significance threshold (Table S16).

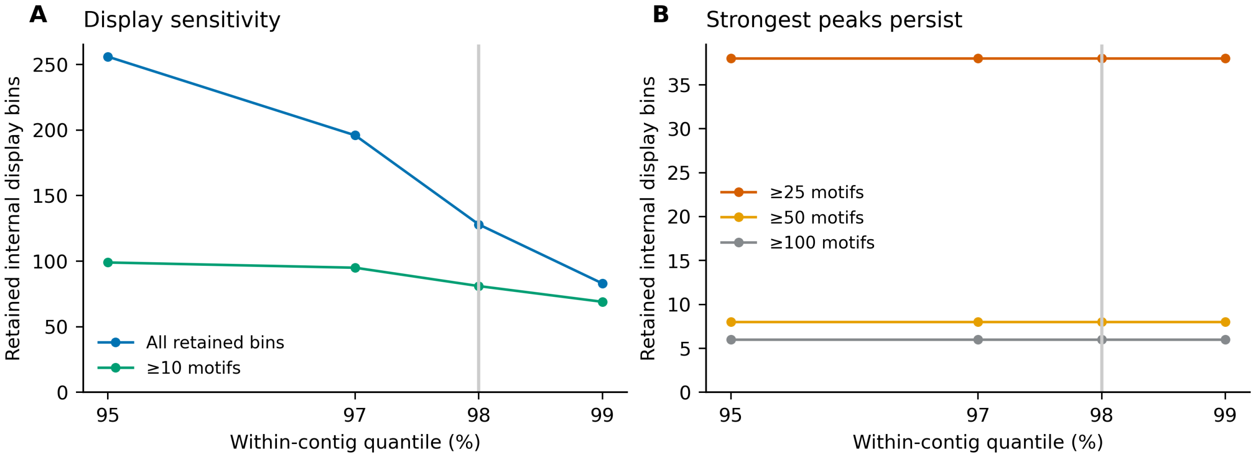

**Figure S6. End-proximal enrichment of strong telomeric-motif concentrations is robust to alternative region definitions.** Ratios compare the proportions of complete 10-kb windows meeting each motif-count threshold near contig ends and in the remaining internal sequence, for contigs represented by at least 50 windows. End-proximal regions comprise the outer 5%, 10% or 20% at each end. A ratio of one denotes equal frequencies (Table S11).

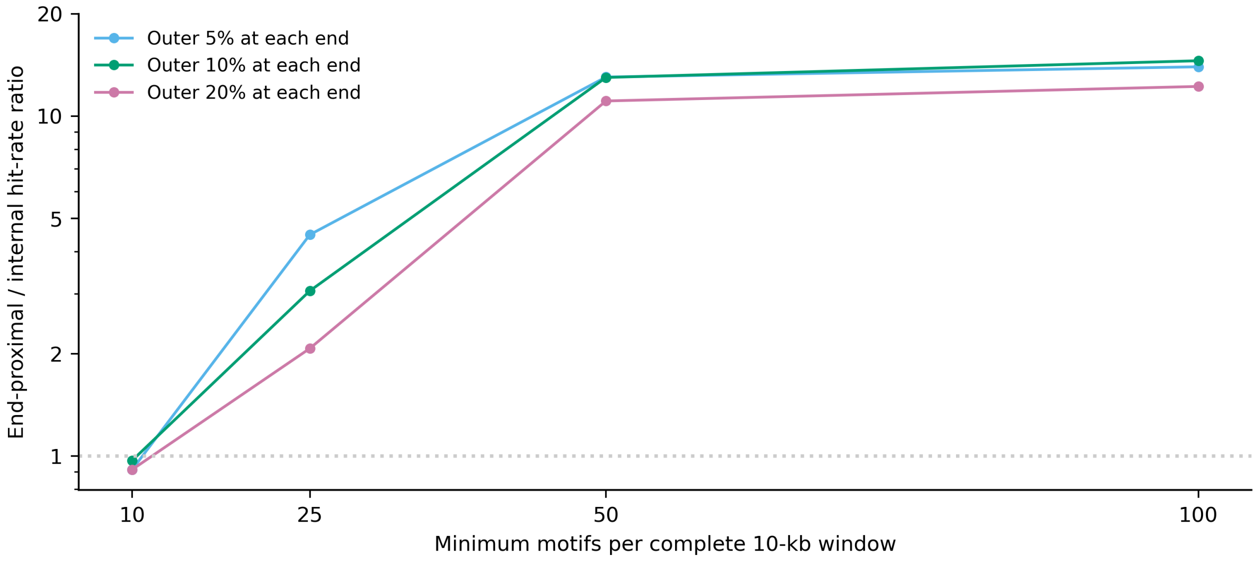

**Figure S7. Long uninterrupted telomeric arrays are found primarily on shorter contigs.** (A) Numbers of physical windows containing at least 100 motifs, by total windows per contig. (B) Whole-contig counts of maximal uninterrupted arrays meeting each minimum copy number. Positive counts are shown on a logarithmic scale; only one array of ten copies and no larger arrays occur on contigs with at least 50 windows. (C) Cumulative distributions of the longest uninterrupted run within windows containing at least 25 motifs, for shorter (<50 windows) and longer (≥50 windows) contigs and for end-proximal versus internal regions. High motif counts need not reflect long uninterrupted arrays (Tables S10, S12).

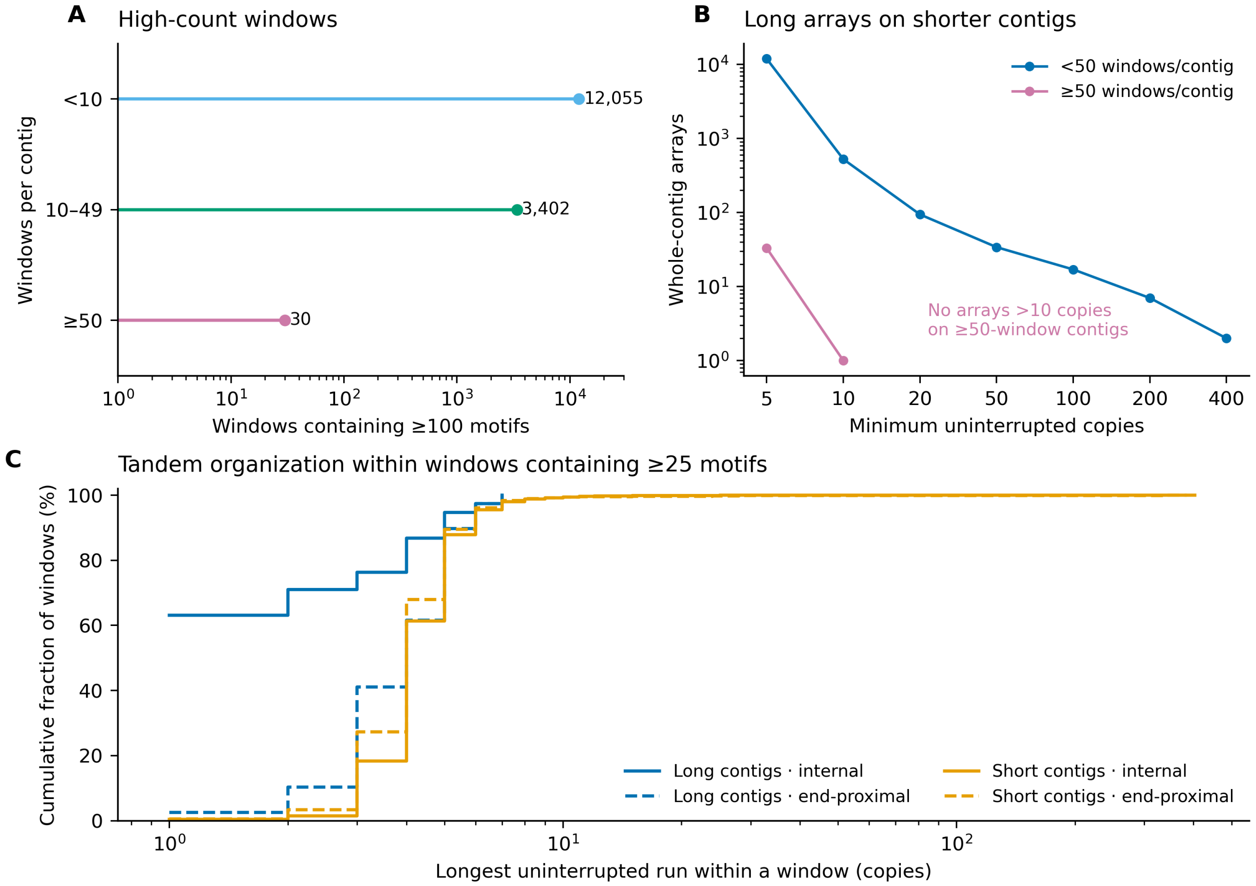

**Figure S8. Internal concentrations of telomeric motifs occur preferentially in coding-poor sequence.** (A) Difference in the percentage of windows overlapping an annotated CDS, comparing motif-rich windows with matched noncandidate windows. (B) Corresponding difference in $\log_{10}$(1 + distance in bp to the nearest gene-model span). Selected internal heatmap peaks and absolute motif-count thresholds are analyzed separately. Points show equal-contig means and bars 95% contig-bootstrap intervals. Controls are complete noncandidate windows on the same contig in the same relative-position decile. The ≥10-motif comparison supports an association after multiple-testing correction; selected internal peaks alone do not (Table S15).

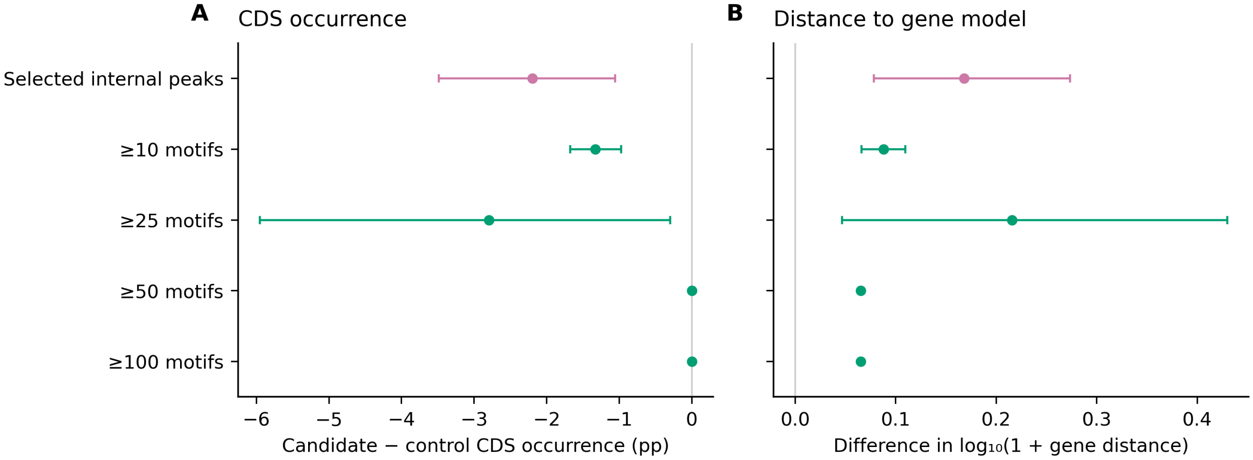

**Figure S9. Multiple coding anchors need not represent multiple duplicated genes.** (A) Cumulative distributions of the numbers of CDS anchor rows and distinct parent-model pairs supporting individual SynMap blocks. (B) Numbers of blocks supported by one, two or at least three distinct parent-model pairs. Multiple coding segments can derive from the same gene pair; the more restrictive multi-parent analysis requires at least three distinct parent models on each side of a block (Table S18).

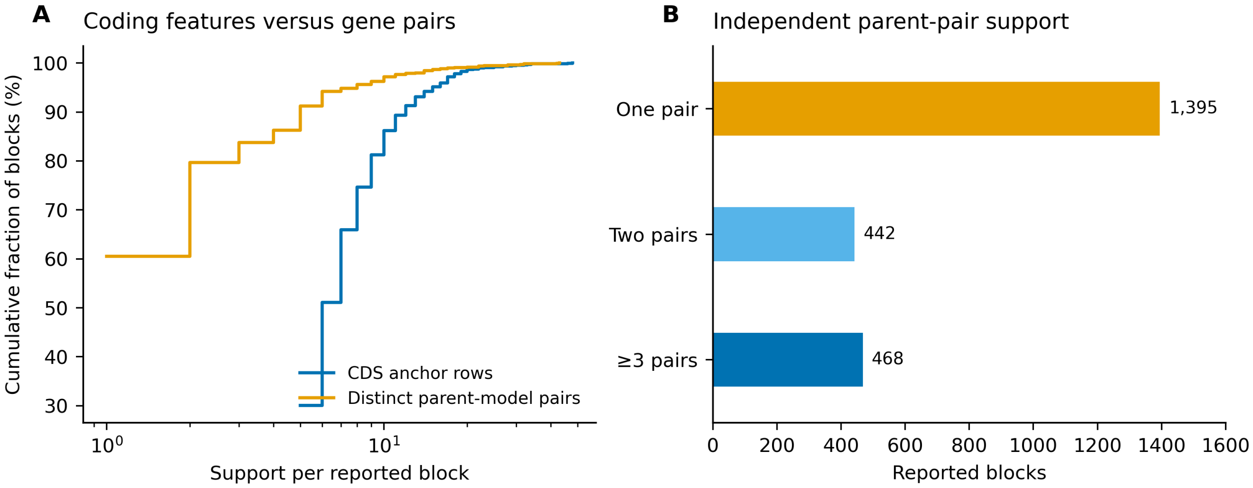

**Figure S10. Synonymous-divergence estimates depend on whether coding features or their parent gene models are counted.** (A) Positive median $K_s$ values at or below two, shown in 0.05-wide bins. The fractions of zero estimates among the retained pairs are given separately. (B) Numbers of unique CDS-feature and parent-model pairs retained at alternative upper $K_s$ cutoffs. Parent-model estimates summarize the feature-pair medians; multiple features from one gene pair are not independent gene duplications (Table S18).

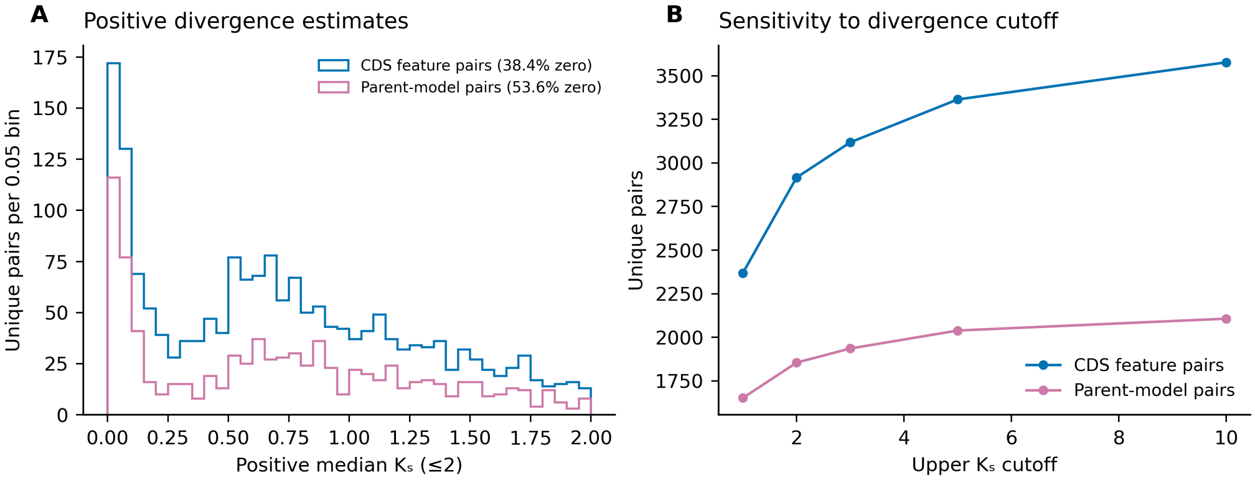

**Figure S11. Availability and magnitude of synonymous-divergence estimates vary with annotated coding-segment length.** Feature pairs are grouped by the shorter annotated CDS endpoint. Colored segments partition pairs into zero $K_s$, positive estimates at or below two, any estimate greater than two and unavailable estimates. Row labels give the total numbers of feature pairs; percentage labels are rounded. Annotated endpoint lengths do not specify the number of aligned codons (Table S18).

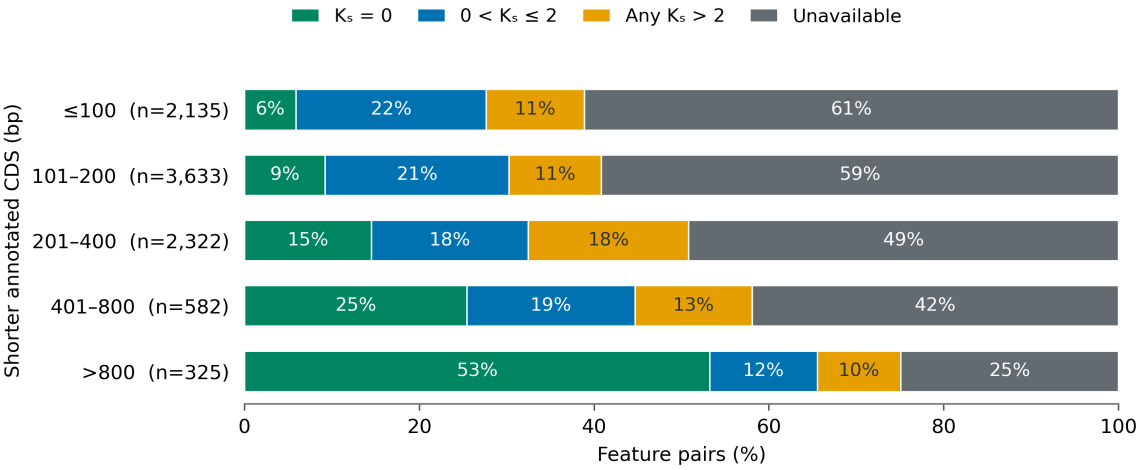

**Figure S12. Telomeric-motif depletion near syntenic coding anchors is attenuated in coding-containing internal windows.** Contrasts compare complete windows overlapping the selected coding anchors (or entire block spans in the last row) with other windows on the same contigs. Green includes all internal windows; pink restricts both groups to internal windows containing annotated CDSs. Points indicate equal-contig-weighted motif-count differences and bars 95% contig-bootstrap intervals. Alternative divergence and parent-model filters evaluate sensitivity to anchor definition (Table S19).

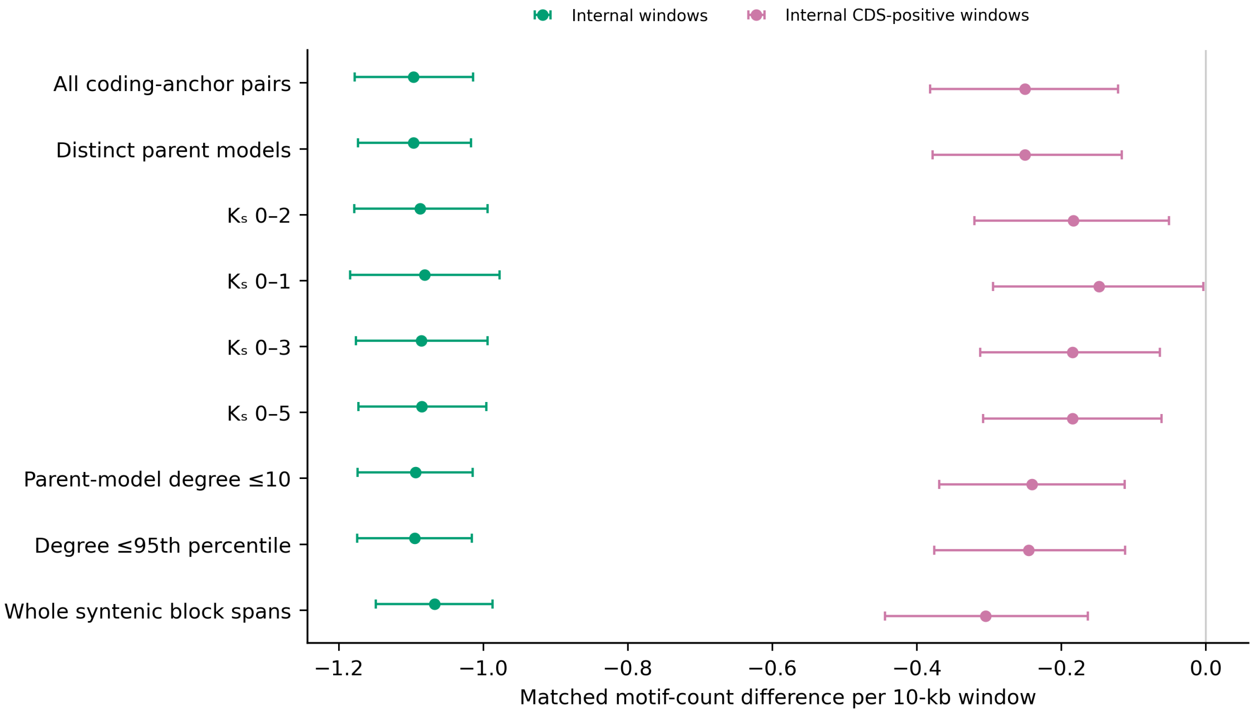

**Figure S13. Adjusted telomeric-motif depletion persists across whole syntenic block spans but not consistently at coding anchors.** Points show differences in motif count per complete 10-kb window after accounting for coding occupancy, relative contig position and contig effects; bars show 95% confidence intervals. Internal windows are analyzed with and without restriction to CDS-containing windows. The coding-anchor contrasts do not survive Holm correction, whereas depletion across whole block spans remains significant in both window subsets (Table S20).

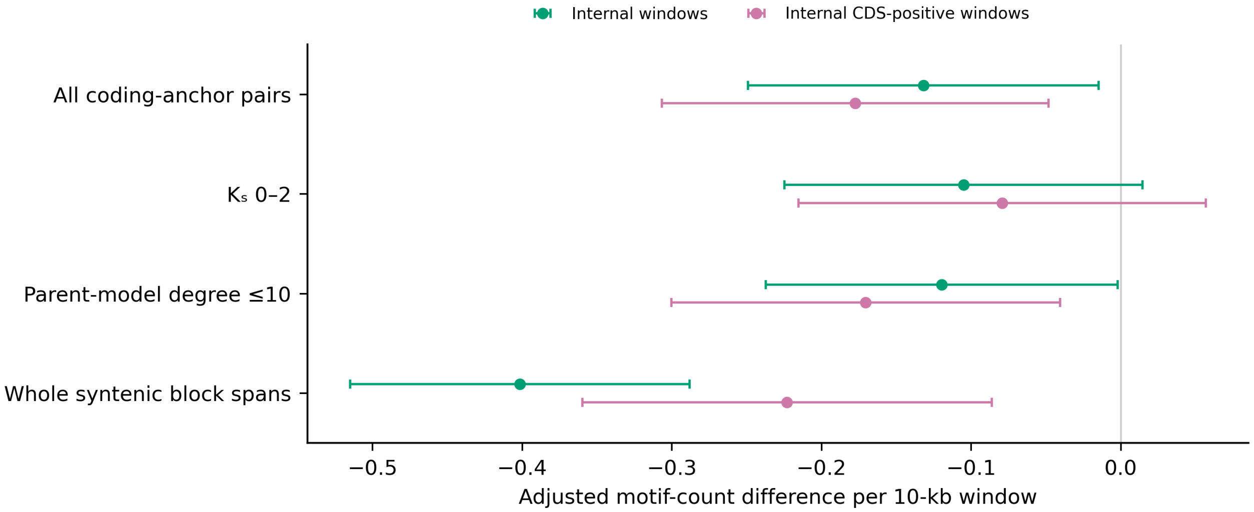

**Figure S14. The predominant 5S-associated spacing is recovered independently of query choice, whereas Cassandra alignments remain short.** (A) Consecutive same-strand nonoverlapping alignment pairs for the individual queries; labels show modal spacing in base pairs. The eleven native queries (5S__005–015) recover 524 bp, and the external query 5S__021 recovers 523 bp. (B) Length distribution of 10,132 accepted local alignments (13 reference identifiers among 17 reported screened references), with a maximum of 83 bp. Short 5S-related alignments do not establish element-wide homology (Tables S22, S23).

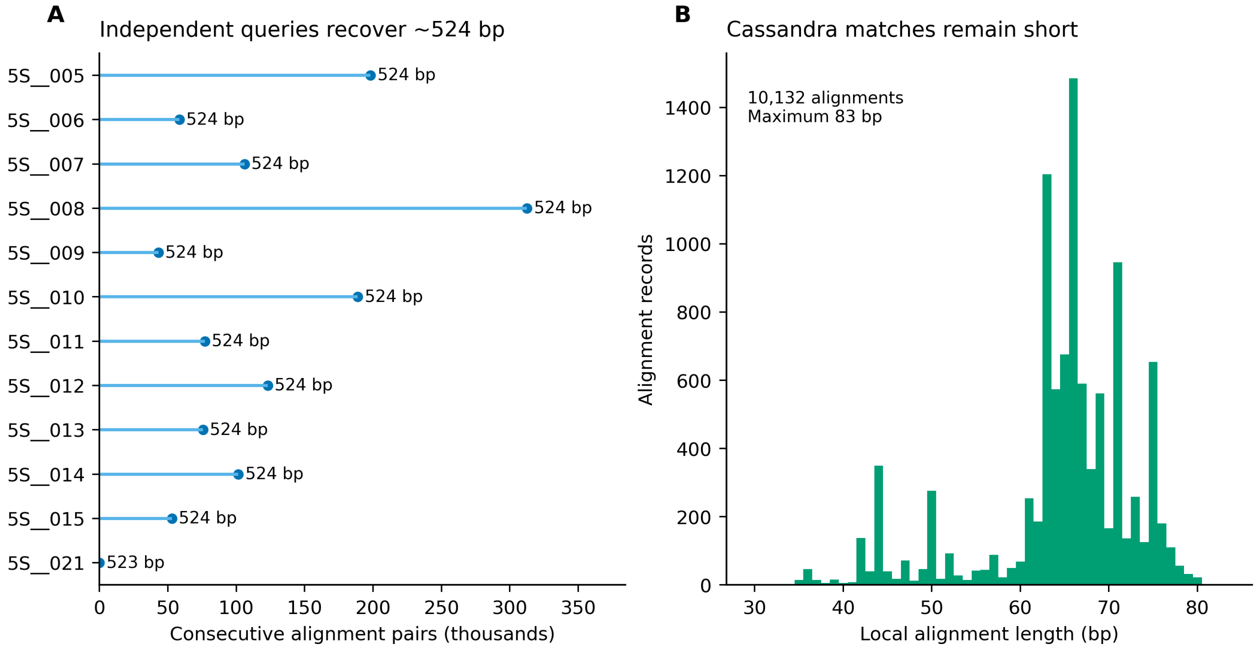

**Figure S15. Ordered 45S coding-region components are recovered on eleven contigs.** (A) Schematic, not to scale, of the conventional 18S–5.8S–25S order and the intervening internal transcribed spacers. (B) Total genomic spans of the twelve ordered, same-strand near-full alignment chains; strand is shown in parentheses and the two spans on contig 148420 are distinguished by their start coordinates. (C) Sequence identities of the respective component alignments to their reference queries, in the same row order as panel B. These are candidate coding-region spans rather than complete tandem repeat units. Two separately recovered ITS-to-ITS repeat intervals of approximately 13.9 kb lack exact telomeric motifs (Tables S24, S27).

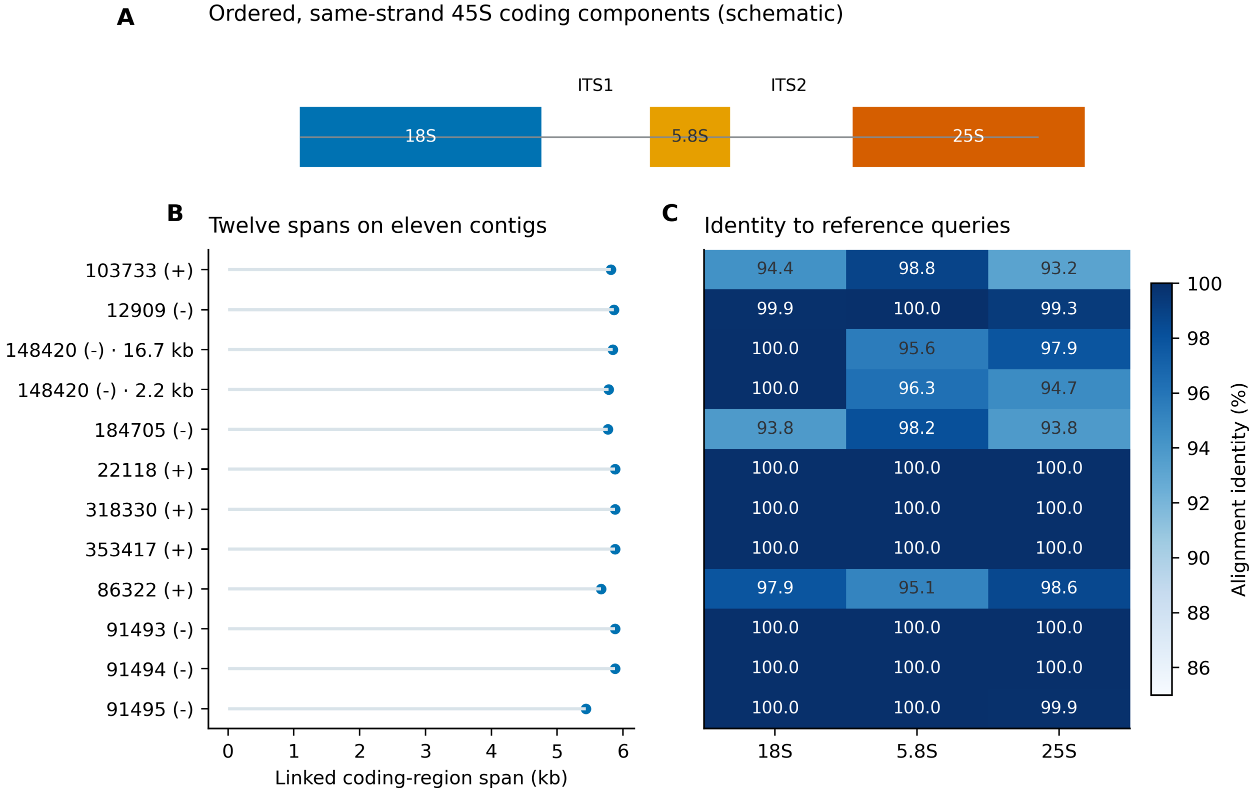

**Figure S16. rDNA-associated windows do not show generalized enrichment of telomeric motifs.** Differences in motif count compare windows containing the indicated rDNA-like alignments with matched windows on the same contigs, using GC-content and nearest-end distance tolerances of 0.025 and 100 kb, respectively. Points are equal-contig means; bars are 95% contig-bootstrap intervals and n is the number of informative contigs. Negative values denote depletion in rDNA-associated windows (Table S26).

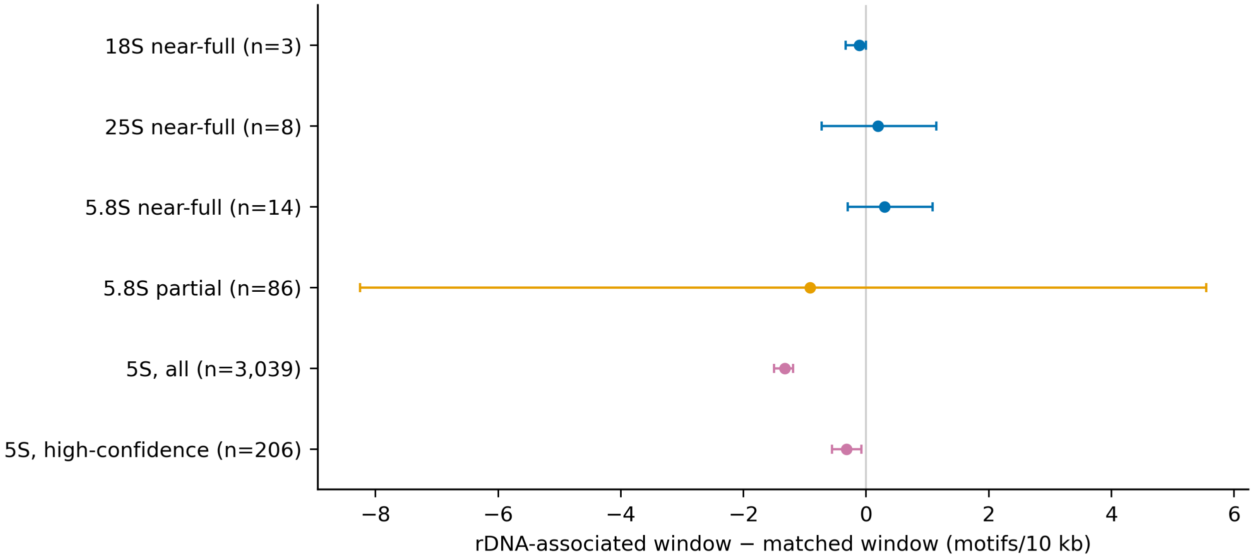

**Figure S17. Five partial 5.8S-like fragments account for most downstream telomeric motifs.** Exact motifs were counted in strand-oriented 5-kb upstream and downstream flanks. Removing the five fragments with the greatest downstream counts reduces the downstream total from 1,341 to 170, revealing that the strong local association is concentrated in a small subset of fragments rather than being a general feature of partial 5.8S-related sequence (Table S25).

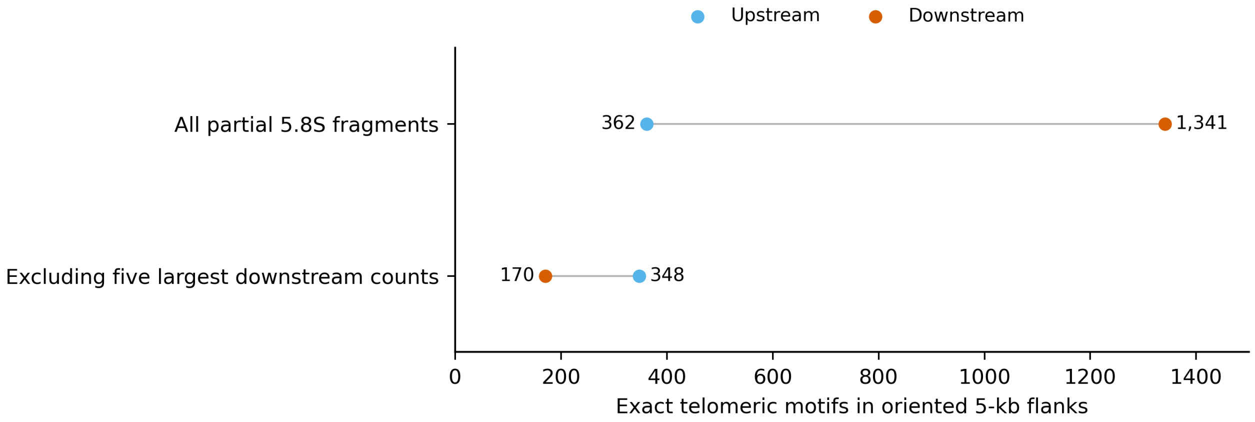

**Figure S18. Short rDNA-related fragments occur within larger repeated sequence structures.** Each row represents an independently recovered fragment-associated interval, identified by contig and principal repeat-family number. Blue points show the proportion of the interval covered by the merged principal-family annotations; orange points show the proportion spanned by local alignment of the interval to the rotated principal-family consensus. These are complementary measures of correspondence, not principal-family versus all-repeat coverage or nucleotide identity. The extended sequence correspondence supports complex repeat structures incorporating rDNA-related fragments but does not demonstrate functional ribosomal genes or retrotransposition (Table S42 and the associated interval-level plotting data).

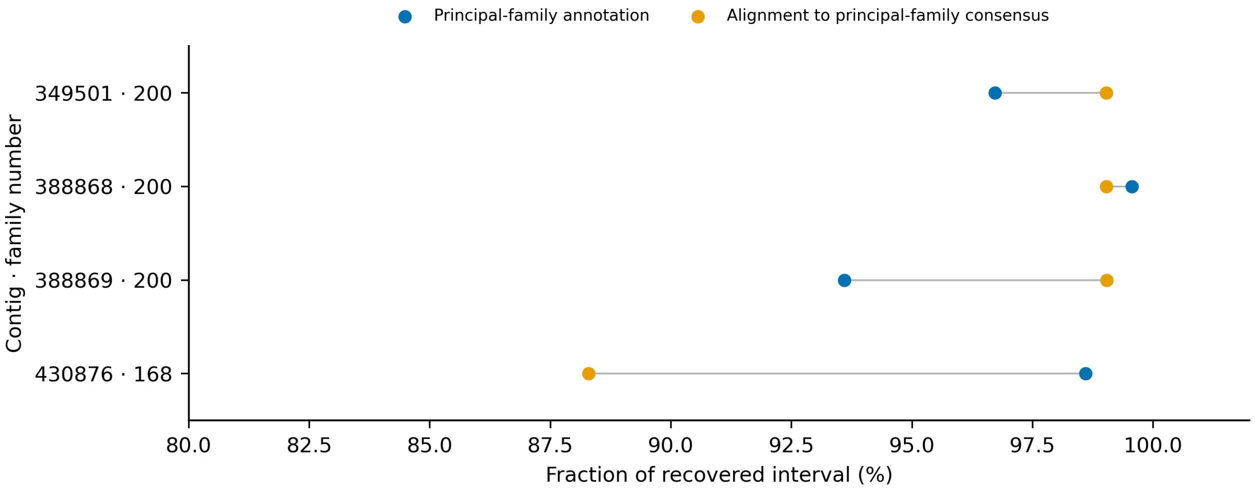

**Figure S19. Telomeric and rDNA-associated repeat families are depleted immediately outside satellite-like family-875 intervals.** Ratios compare observed repeat coverage in the two exterior distance bands with expected coverage based on sequence outside family 875 on the same contigs. Points denote observed/expected ratios and bars 95% contig-bootstrap intervals; the reference line indicates equal coverage. Immediate depletion contrasts with the weaker or absent depletion at distances of 1–10 kb (Table S28).

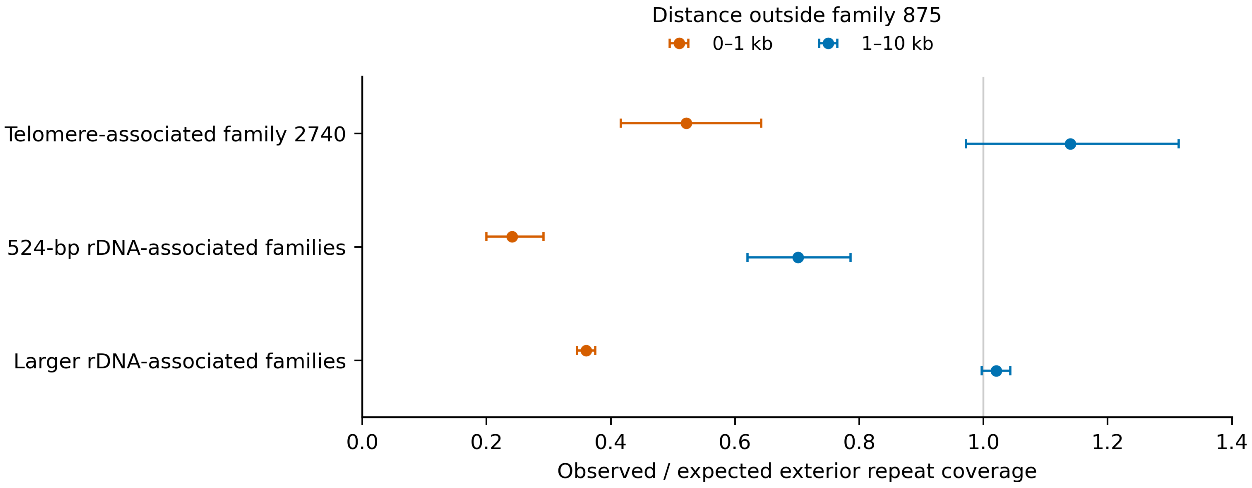

**Figure S20. Direct sequence comparisons support close juxtaposition of distinct repeat families.** The targeted family-875 junctions are grouped by the neighboring repeat family or rDNA-associated family set. Filled segments indicate junctions at which both flanks support the expected family under the sequence-alignment criteria; pale segments indicate at least one ambiguous flank. Fractions at right give supported and tested junction counts. Overall, 124 of 144 selected junctions support both expected families; the targeted sample is not an unbiased estimate of junction prevalence (Table S30).

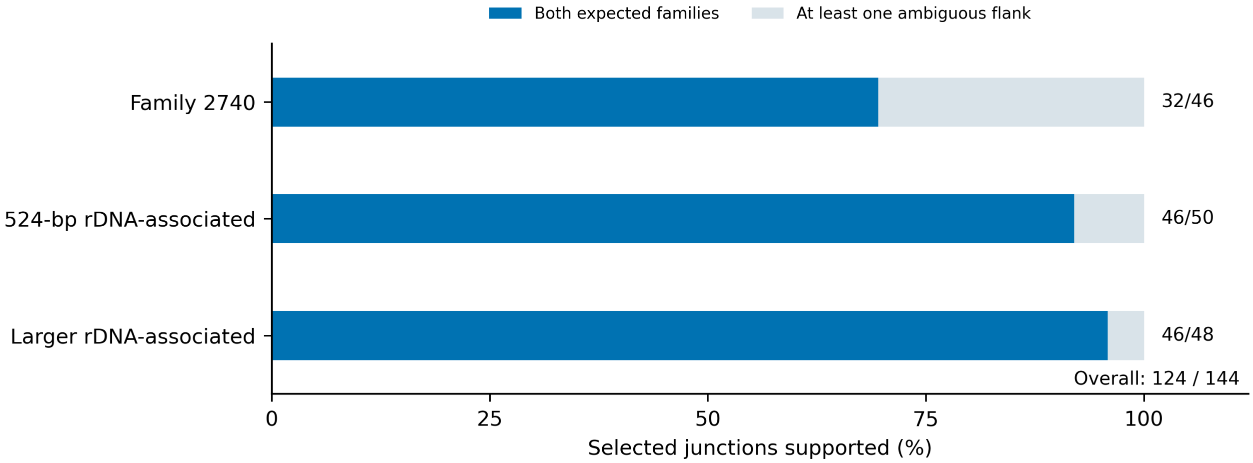

**Figure S21. Overlapping partial gene predictions recover conserved coding sequence missing from individual models.** Median recovery of MetaEuk coding sequence by the best individual CoGe model and by the union of overlapping models, separately for complete and incomplete protein-mode BUSCO groups in each lineage. The increase from individual to combined model coverage is especially apparent in groups not recovered as complete in protein mode (Table S31).

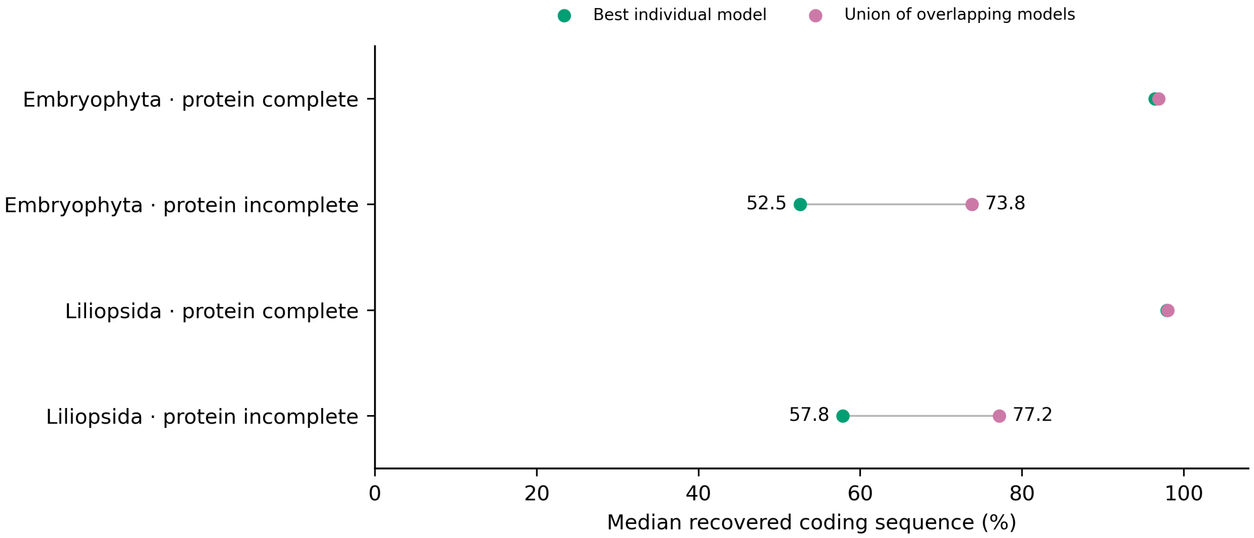

**Figure S22. Complementary coding predictions are frequent when conserved proteins are incompletely recovered.** The percentage of matched complete single-copy genome-mode BUSCO loci with complementary split-model candidates is shown for complete and incomplete protein-mode BUSCO groups, separately for the land-plant and monocot reference datasets. The groups overlap biologically (Table S31).

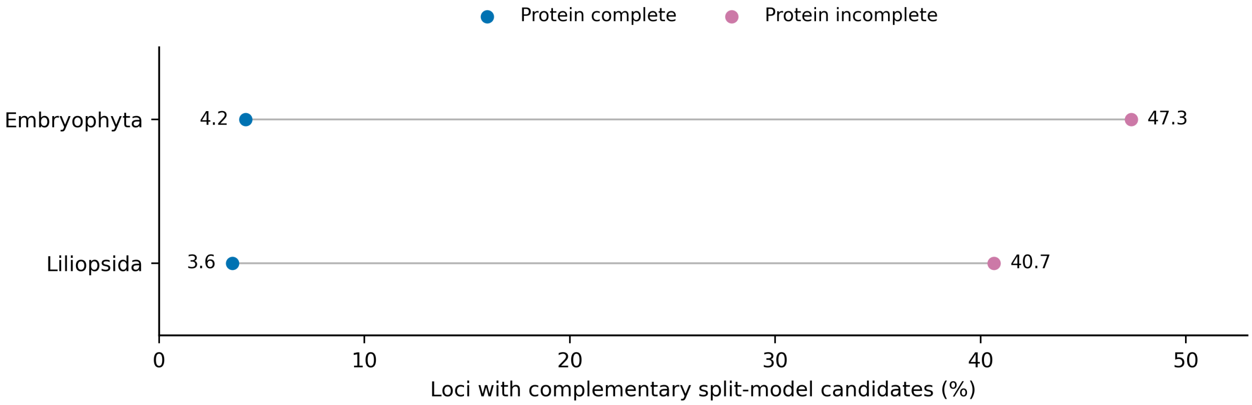

**Figure S23. Loci with exceptionally long predicted coding-segment gaps are more likely to have incomplete or split gene models.** Points and bars show adjusted odds ratios and 95% confidence intervals for protein-mode BUSCO failure and complementary split predictions, comparing loci with maximum gaps longer than 15 kb with those having shorter gaps. Models account for protein length, exon number, contig length and proximity to the nearest contig end. The vertical reference marks an odds ratio of one (Table S31).

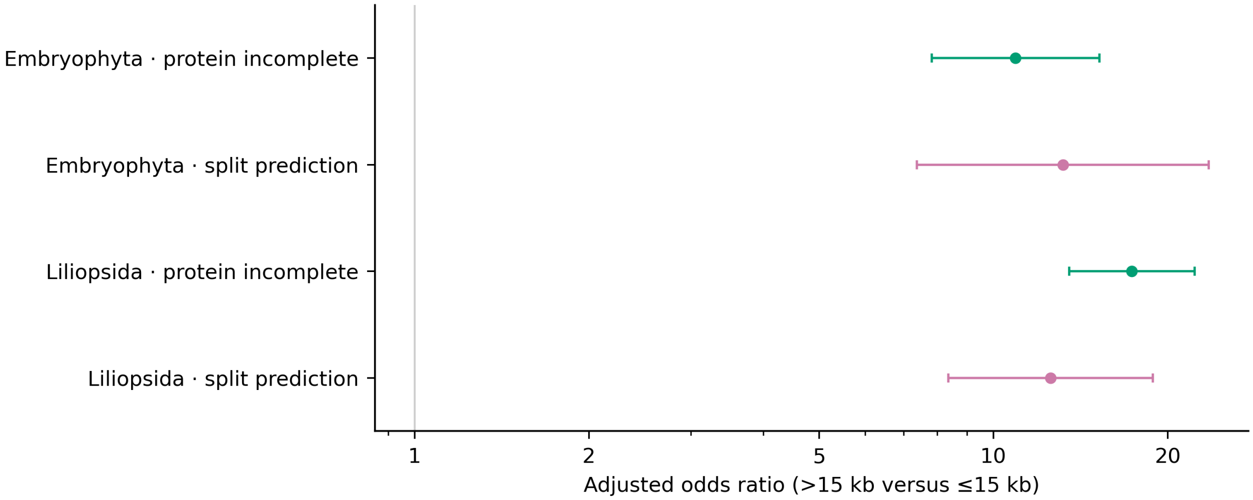

**Figure S24. Incomplete protein recovery increases with the length of the largest predicted coding-segment gap.** Within each BUSCO reference dataset, points indicate the percentages of loci not recovered as complete in protein mode and those having complementary split predictions, across maximum-gap-length classes. The dashed line marks the 15-kb GeMoMa intron-length parameter; categories are unequally spaced in base pairs (Table S31).

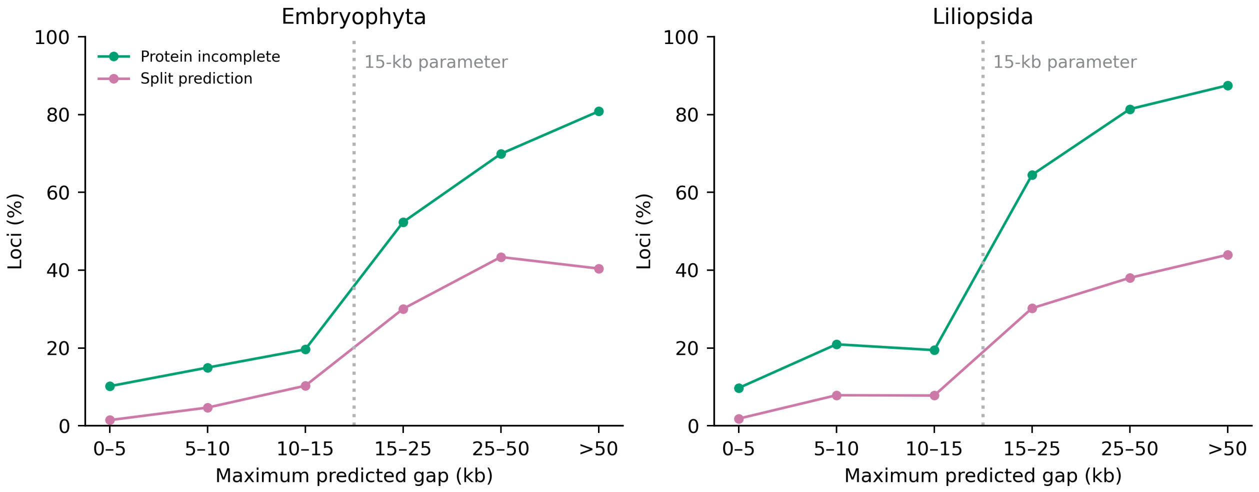

**Figure S25. The decline in gene-model reconstruction above 15 kb persists among gaps with GT–AG boundaries.** For each BUSCO reference dataset, points show the proportion of predicted GT–AG junctions for which a single model recovers at least half of each coding flank. Labels give bridged and total junction counts. The 15-kb division corresponds to the GeMoMa intron-length parameter, not a biological boundary (Table S34).

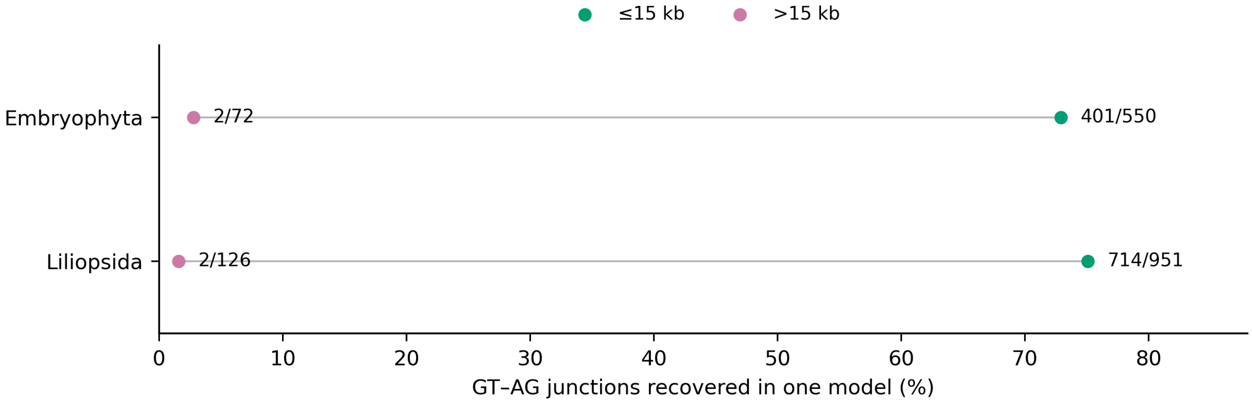

**Figure S26. Stricter coding-boundary requirements confirm the decline in reconstruction of long predicted gaps.** The two panels distinguish all predicted junctions and those with conventional GT–AG boundaries. Points show pooled proportions of junctions with a single model supporting both flanks immediately adjacent to the predicted gap boundaries, requiring 1, 10 or 25 bases of coding support at each flank. Solid lines indicate gaps of 15 kb or less; dashed lines indicate longer gaps. Land-plant and monocot BUSCO datasets are reported separately (Table S34).

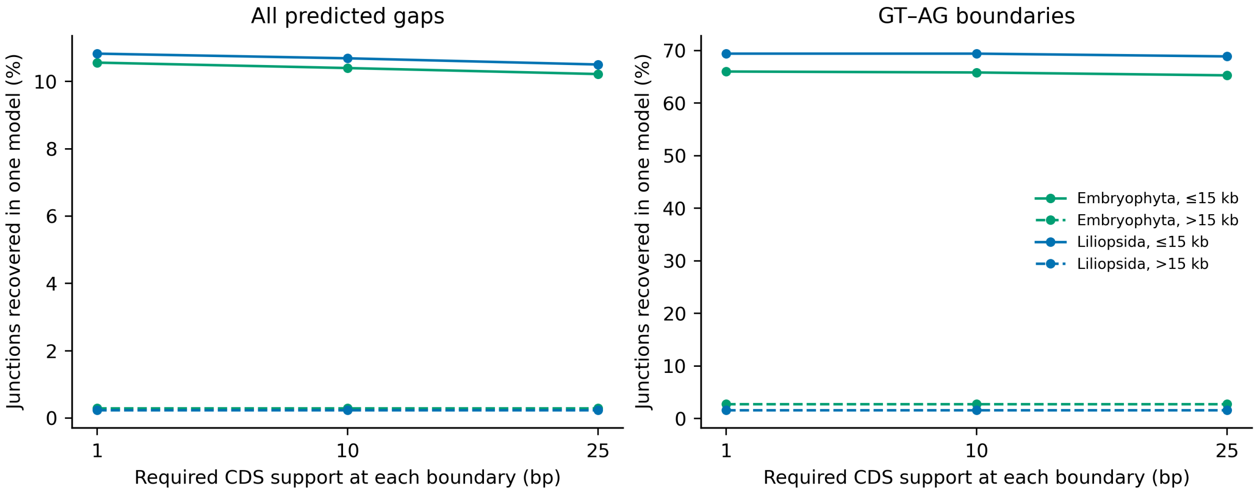

**Figure S27. Long putative introns are GC-rich and locally less repetitive than nearby DNA.** Panels show matched contrasts for (A) GC content, (B) canonical 5-mer Shannon entropy, (C) the fraction of canonical 8-mer occurrences represented by recurrent words and (D) maximum raw same-base identity across lags 1–64 bp. Contrasts are gap minus the mean of up to three same-length local controls, averaged first within gaps and then within contigs. Points show equal-contig means and bars pointwise 95% intervals from 5,000 contig bootstrap resamples. Short and long gaps, each with and without restriction to GT–AG boundaries, are shown separately. Full-interval GC contrasts use 12,044 short and 1,651 long matched gaps; corresponding tile-based contrasts use 3,213 and 1,651 eligible gaps. The reference line marks no difference (Table S35).

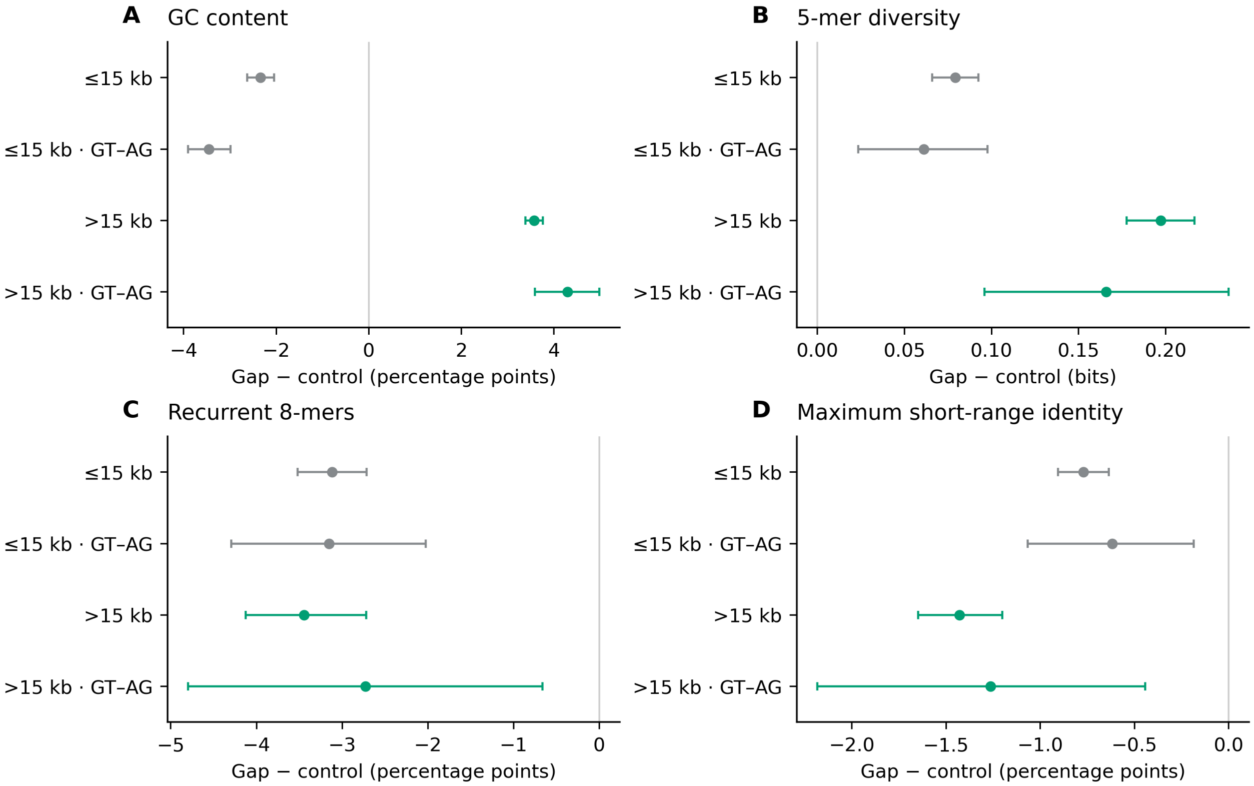

**Figure S28. CpG representation is greater in long putative introns than in nearby DNA of the same length.** (A) Equal-contig-weighted means of CpG observed/expected, calculated as $f(CG)/[f(C)f(G)]$, in gaps and local controls, separated by the 15-kb parameter and conventional GT–AG boundary status. A ratio of one denotes the independent-nucleotide expectation. (B) Matched gap-minus-control differences and pointwise 95% contig-bootstrap intervals. Long gaps contain relatively more CpG after accounting for C and G frequencies, although both gaps and controls are CpG-depleted relative to the independent-nucleotide expectation. These statistics do not measure DNA methylation (Table S35).

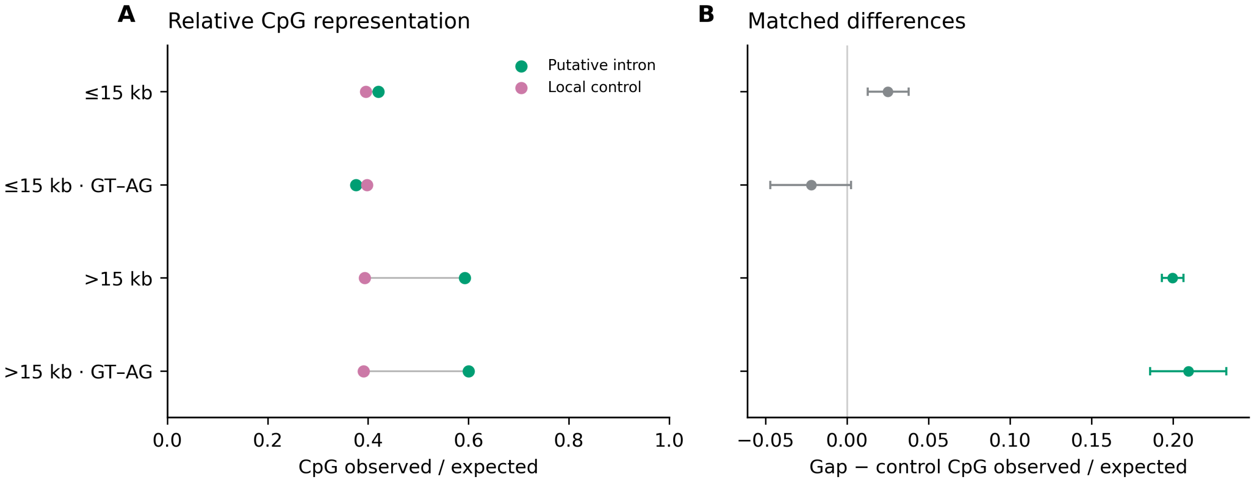

**Figure S29. Long putative introns exhibit reduced local nucleotide recurrence.** (A) Equal-contig-weighted mean fraction of identical nucleotide pairs separated by lags of 1–64 bp in standardized 1,024-bp tiles for 1,651 long gaps and their matched controls on 1,103 contigs. (B) Gap-minus-control differences for all long gaps (green) and 115 GT–AG gaps on 107 contigs (orange). Control tile values are averaged within gaps before averaging within contigs. Shading indicates pointwise 95% intervals from 5,000 contig bootstrap resamples. These diagnostics quantify local sequence organization rather than repeat-family identity; the intervals are not simultaneous significance bands (Table S37).

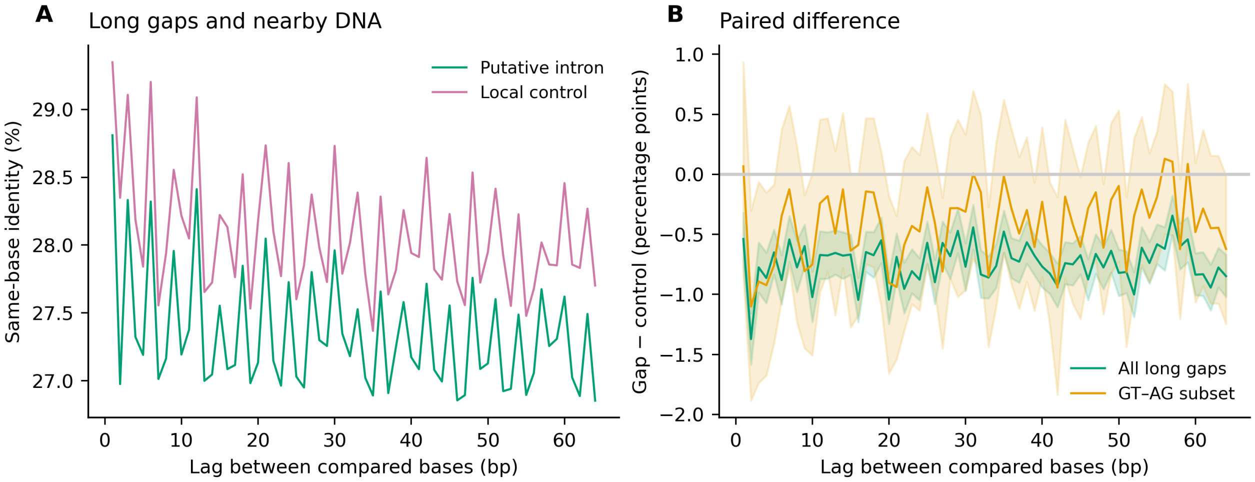

**Figure S30. Long putative introns are GC-rich relative to shorter gaps within the same predicted gene.** For each informative locus, the mean GC of predicted gaps longer than 15 kb is contrasted with that of shorter gaps in the same locus, and locus contrasts are averaged within contigs. Points and bars show equal-contig means and pointwise 95% intervals from 5,000 contig bootstrap resamples, for all gaps and for the GT–AG subset in each BUSCO reference dataset. Row labels give informative locus counts. The two lineage datasets overlap biologically (Table S36).

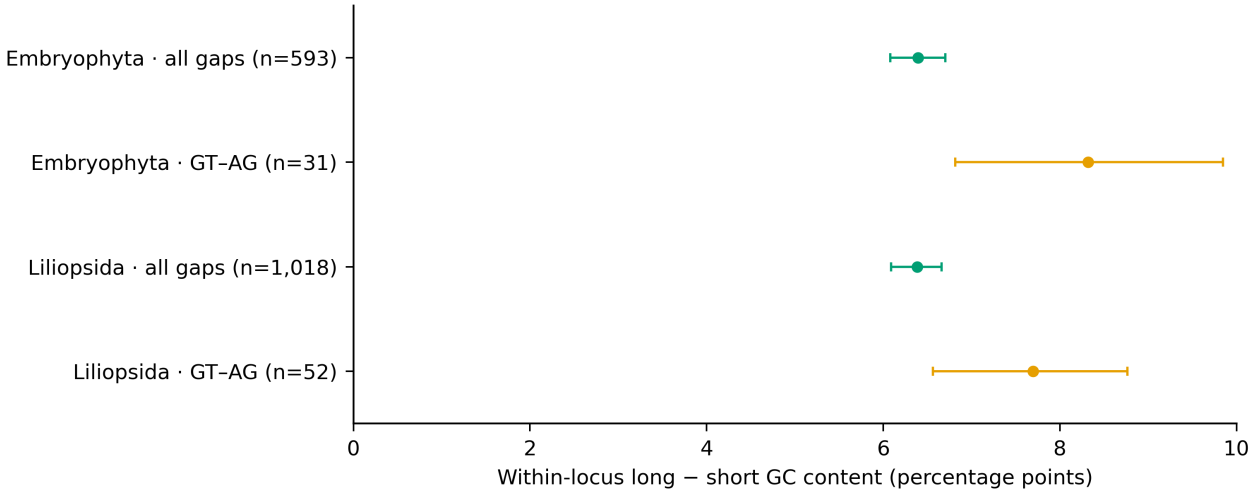

**Figure S31. Length-associated sequence differentiation and cross-contig recurrence distinguish expanded putative introns.** (A, B) Matched GC and CpG observed/expected contrasts for gaps exceeding each indicated length cutoff, with pointwise 95% contig-bootstrap intervals; the conventional GT–AG subset is shown separately. (C) Mean fractions of recurrent canonical 8-mer occurrences in central tiles of gaps longer than 15 kb and their length-matched local controls. (D) Median numbers of tiles connected to at least one other contig by shared exact canonical 15- or 21-mers at Jaccard similarity 0.20, across repeated matched sampling draws. Higher cross-contig recurrence contrasts with reduced local short-word recurrence. Permutation tests used the first draw, and sensitivity to cluster exclusion and similarity threshold is reported separately (Tables S35, S38, S39).

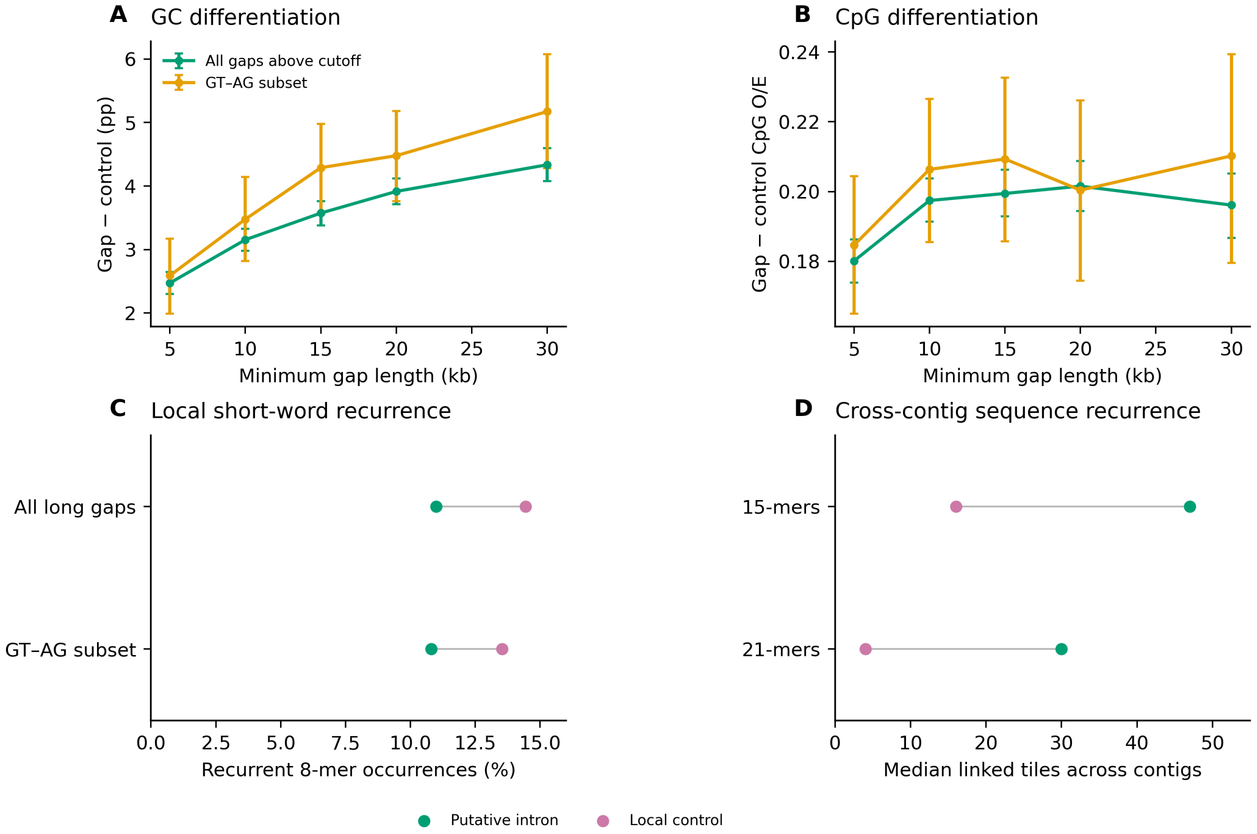

**Figure S32. Conserved ortholog groups are more completely recovered in genome mode than in protein mode.** BUSCO group statuses are shown separately for the land-plant and monocot reference datasets. Labels at right indicate the combined percentages of complete single-copy and duplicated groups. Genome-mode analyses used the full Flye assembly, with all reported hit-bearing contigs retained in CoGe; protein-mode analyses used the CoGe-compatible predicted proteome (Table S5).

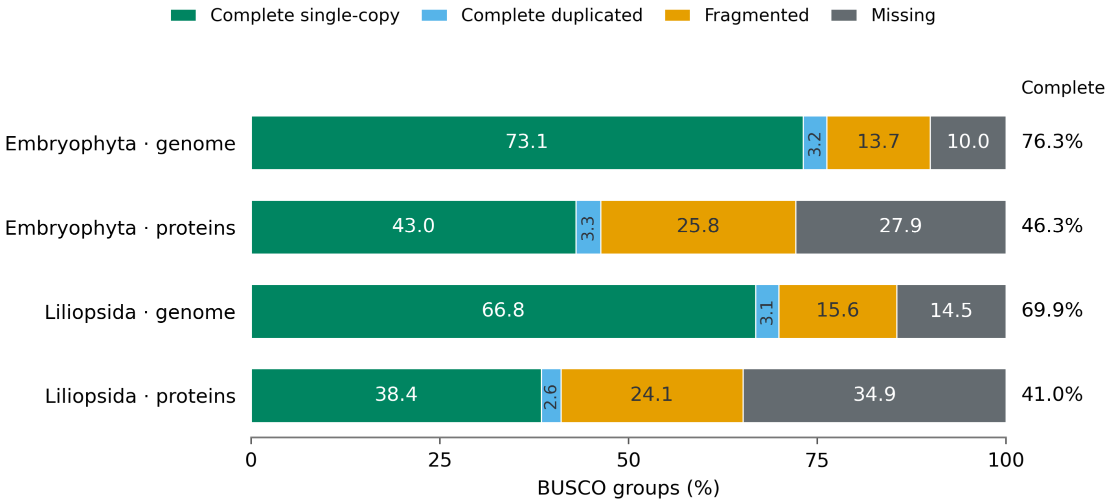

**Figure S33. Conserved ortholog groups change completeness status between genome- and protein-mode BUSCO analyses.** Rows represent genome-mode status and columns protein-mode status: S, complete single-copy; D, complete duplicated; F, fragmented; M, missing. Each cell gives the number of ortholog groups and the percentage of the corresponding genome-mode row, which determines the color. Both reference datasets are shown separately; they overlap biologically. The status-transition data are from the archived BUSCO runs (Table S5 and associated transition data).

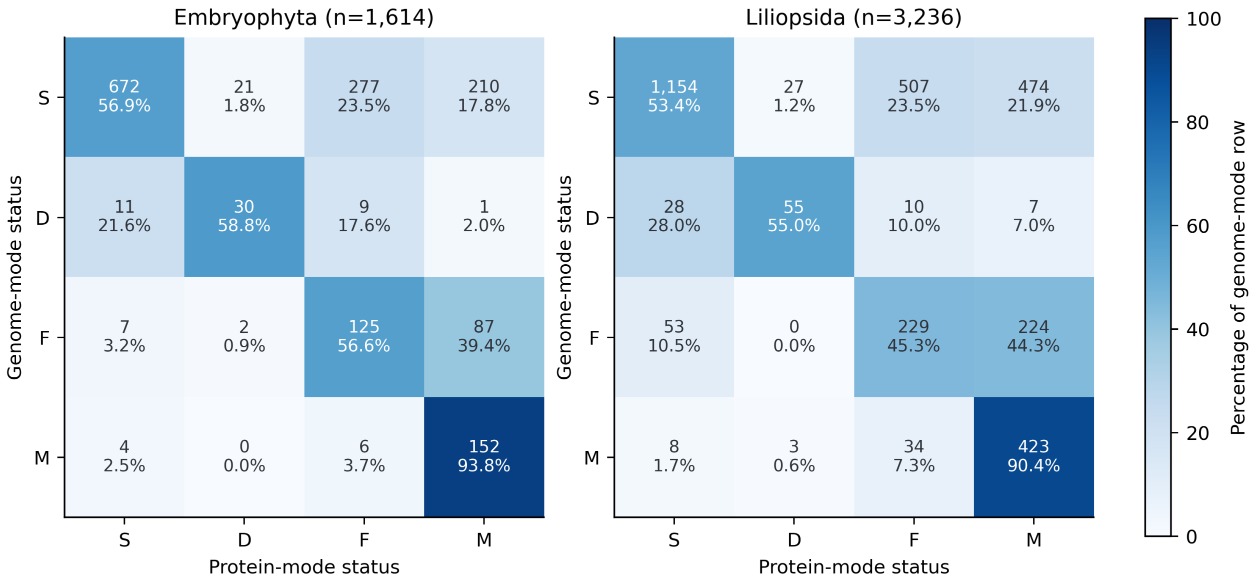

**Figure S34. The two strongest internal telomeric-motif concentrations on long contigs occur in regions lacking annotated coding sequence.** The upper tracks show exact telomeric motif counts in consecutive physical TIDK windows on contig_379703 and contig_260142; the lower tracks show the percentage of each window covered by merged CoGe CDS intervals. Shorter final windows are retained; motif counts are not rescaled to 10 kb. Shading denotes the outer 10% at each contig end. The maximum CDS coverage anywhere on these contigs is only 5.16% per window, and neither of the two strongest internal motif windows (509 and 468 motifs) overlaps an annotated CDS (Tables S12, S17 and associated window-level plotting data).

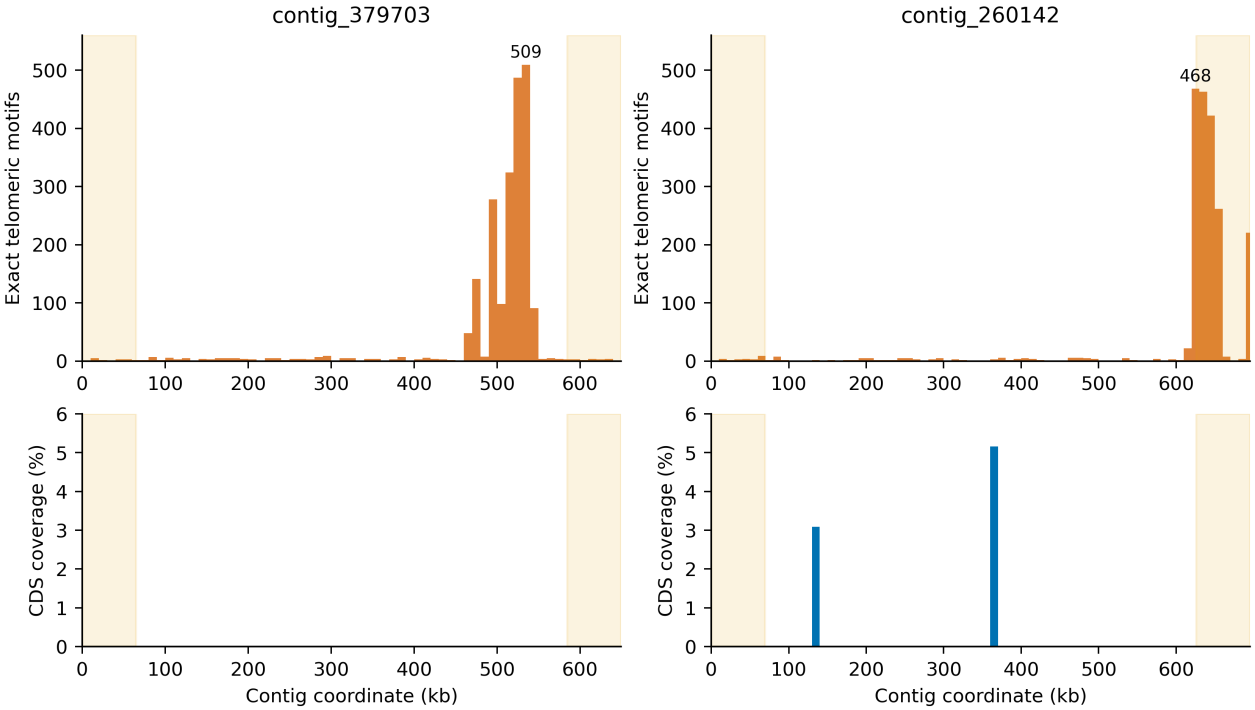

**Figure S35. Local telomeric-motif concentrations are strongly asymmetric around five partial 5.8S-like fragments.** Exact motif counts in the strand-oriented upstream and downstream 5-kb flanks are shown for the five fragments with the largest downstream counts. Contig identifiers and fragment strands are indicated at left. These fragments account for 1,171 of the 1,341 downstream motifs in the complete set of partial 5.8S-like alignments (Table S25).

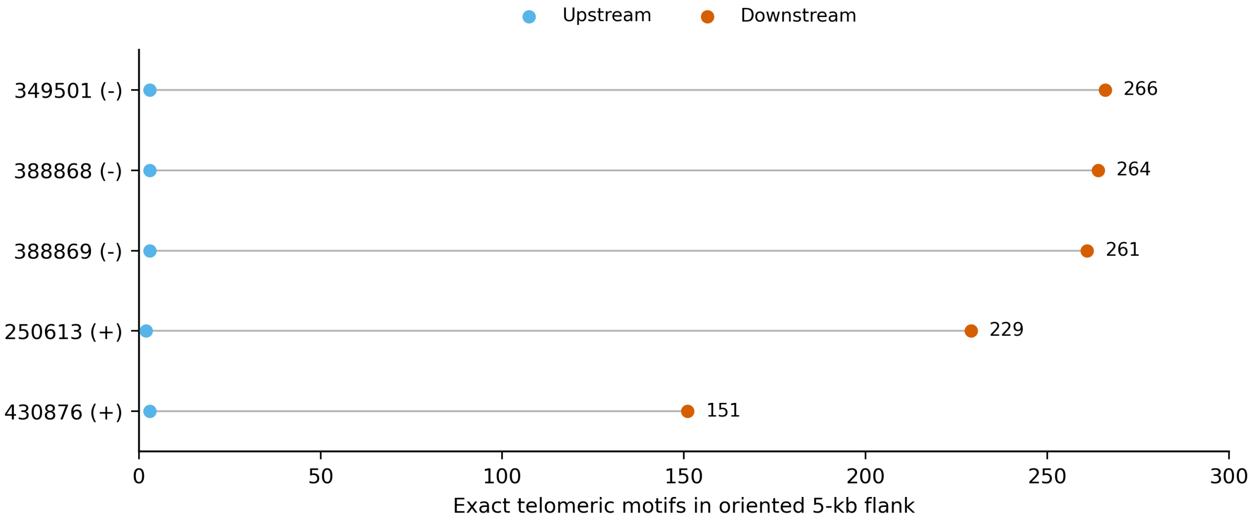

**Figure S36. Conventional GT–AG boundaries occur in only a minority of MetaEuk-predicted coding-segment gaps.** Points compare the percentage of gaps with the expected strand-oriented donor and acceptor dinucleotides in each length class, separately for Embryophyta (6,174 gaps ≤15 kb and 1,049 longer gaps) and Liliopsida (10,834 and 1,724). MetaEuk does not require conventional splice signatures, and these homology-derived boundaries are not experimentally verified splice junctions (Tables S33, S34).

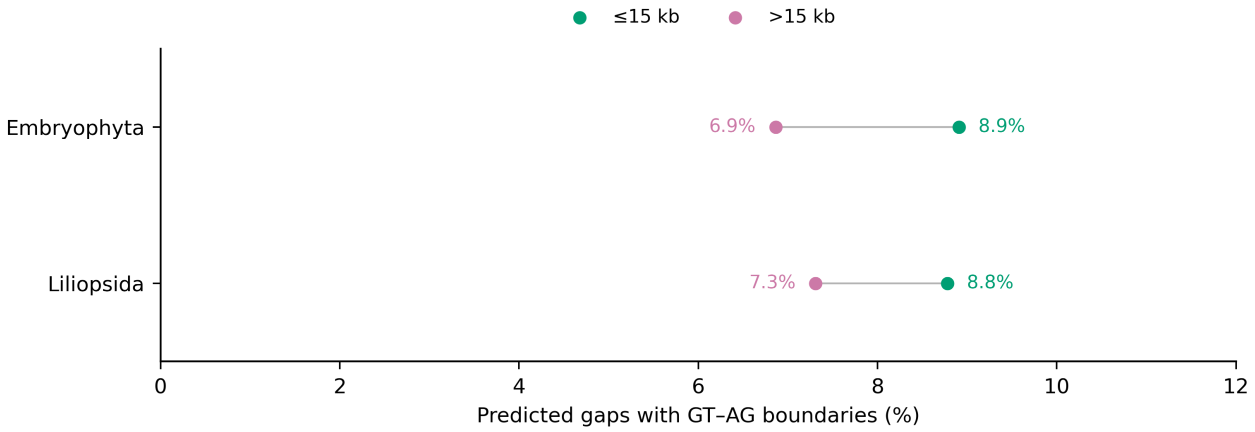

#### Supplementary tables and files

**Table S1.** Cytogenetic species/section counts. CSV files: Table_S01_FISH_41_species.csv, Table_S01_FISH_section_summary.csv.

**Table S2.** Comparative cytogenetic data for the matched telomeric and ribosomal DNA surveys. CSV file: Table_S02.csv.

**Table S3.** Comparative cytogenetic tests of telomeric and ribosomal DNA distributions. CSV file: Table_S03.csv.

**Table S4.** CoGe assembly characteristics; CoGe snailplot length-ranked bins. CSV files: Table_S04.csv, Table_S04_snail_bins.csv.

**Table S5.** Conserved gene-space assessment. CSV file: Table_S05.csv.

**Table S6.** Complete repeat-family abundance and annotated segment lengths; Exact annotated segment-length distributions. CSV files: Table_S06.csv, Table_S06_length_histogram.csv.

**Table S7.** Repeat-class abundance. CSV file: Table_S07.csv.

**Table S8.** Focal repeat family and repeat-group coverage; Focal repeat annotation records; Nonredundant repeat coverage by contig; Repeat-class intersections with distinct annotated coding intervals. CSV files: Table_S08_groups.csv, Table_S08_focal.csv, Table_S08_contigs.csv, Table_S08_coding_intersections.csv. The two largest coordinate-level datasets (Table_S08_contigs.csv and Table_S08_coding_intersections.csv) are supplied in full as CSVs rather than duplicated in the Excel workbook.

**Table S9.** Primary physical-window tests of telomeric motif enrichment on long contigs. CSV file: Table_S09.csv.

**Table S10.** CoGe motif windows by contig length and position. CSV file: Table_S10.csv.

**Table S11.** Sensitivity of long-contig telomeric motif enrichment to alternative end-proximal zone widths. CSV file: Table_S11.csv.

**Table S12.** Exact CoGe telomeric arrays; Array census by contig length and position; Repeat-class intersections with exact tandem arrays; Longest uninterrupted runs in high-count CoGe windows. CSV files: Table_S12_inventory.csv, Table_S12_summary.csv, Table_S12_repeat_classes.csv, Table_S12_high_count_runs.csv.

**Table S13.** Telomeric motif density by family-2740 coverage; Design-based CoGe domain estimate; Design strata for CoGe-domain motif estimate; Sampled CoGe motif coordinates and inclusion probabilities. CSV files: Table_S13_density.csv, Table_S13_HT.csv, Table_S13_strata.csv, Table_S13_design.csv.

**Table S14.** Qualified recurrent telomere-associated structures; Translated internal segments. CSV files: Table_S14_structures.csv, Table_S14_orf.csv.

**Table S15.** CoGe coding-context or anchor analysis. CSV file: Table_S15.csv.

**Table S16.** Physical source windows for relative-position motif peaks; Normalized maximum counts for the top-50 heatmap; Scaled top-50 heatmap matrix. CSV files: Table_S16.csv, Table_S16_heatmap.csv, Table_S16_scaled.csv.

**Table S17.** Relative-position candidate windows and CoGe CDS overlap. CSV file: Table_S17.csv.

**Table S18.** CoGe self-SynMap feature and parent-model evidence. CSV files: Table_S18.csv, Table_S18_anchor_rows.csv, Table_S18_feature_pairs.csv, Table_S18_block_parent_support.csv, Table_S18_ks_pair_distributions_upper2.csv, Table_S18_ks_length_status.csv.

**Table S19.** Matched-contig telomeric motif contrasts by syntenic anchor and block definitions; contig-level correlations and multi-parent block sensitivity. CSV files: Table_S19.csv, Table_S19_contig_correlations.csv, Table_S19_multi_parent_block_sensitivity.csv, Table_S19_paired_contig_contrasts.csv.

**Table S20.** Adjusted statistical models of telomeric motif abundance at syntenic anchors and across block spans. CSV file: Table_S20.csv.

**Table S21.** Higher-order organization in retained extracts; Monomer spacing; Library/sequence-level satellite tests. CSV files: Table_S21_windows.csv, Table_S21_spacings.csv, Table_S21_SatA_oligo_alignments.csv, Table_S21_SatA_probe_shuffled_null.csv, Table_S21_masked_reference_protein_hits.csv.

**Table S22.** Nonredundant same-strand 5S spacing; Retained candidate 524-bp chains; Single-query validation. CSV files: Table_S22_spacing.csv, Table_S22_chains.csv, Table_S22_query.csv.

**Table S23.** Sampled CoGe 5S-associated repeat-unit alignments; Cassandra sequence comparisons on CoGe contigs; Cassandra query coverage on CoGe contigs. CSV files: Table_S23_sample.csv, Table_S23_Cassandra_HSPs.csv, Table_S23_Cassandra_coverage.csv.

**Table S24.** Exact re-extraction of rDNA-related repeat intervals. CSV file: Table_S24.csv.

**Table S25.** Oriented 5.8S fragment flank motifs. CSV file: Table_S25.csv.

**Table S26.** Matched rDNA motif effects by contig; Matched rDNA motif effect estimates. CSV files: Table_S26_effects.csv, Table_S26_summary.csv.

**Table S27.** Linked 45S spans. CSV file: Table_S27.csv.

**Table S28.** Repeat coverage exterior to family 875; Per-contig spatial intersections. CSV files: Table_S28_exterior.csv, Table_S28_contigs.csv. Table_S28_contigs.csv is supplied in full as a CSV rather than duplicated in the Excel workbook.

**Table S29.** Arrays relative to family 875. CSV file: Table_S29_arrays.csv.

**Table S30.** Retained targeted junction calls. CSV file: Table_S30_calls.csv.

**Table S31.** Conserved locus regression (CoGe proteome and coding models); Conserved coding-locus recovery and gap architecture; Separate coding-model recovery by protein-mode status; Gene recovery across maximum predicted gap lengths. CSV files: Table_S31.csv, Table_S31_loci.csv, Table_S31_split.csv, Table_S31_length_classes.csv.

**Table S32.** Independent BUSCO failure analysis. CSV file: Table_S32.csv.

**Table S33.** CoGe junction recovery at 50% flank support; CoGe junction-level analysis. CSV files: Table_S33.csv, Table_S33_junction_length_bins.csv, Table_S33_junction_threshold_rates.csv, Table_S33_junction_fixed_effects.csv, Table_S33_within_locus_bootstrap.csv.

**Table S34.** CoGe boundary support (1, 10 and 25 bases); Canonical boundary bridge counts. CSV files: Table_S34.csv, Table_S34_canonical.csv.

**Table S35.** Expanded gap composition contrasts; Sequence composition of CoGe putative intron and matched-control intervals. CSV files: Table_S35.csv, Table_S35_intervals.csv.

**Table S36.** Within-locus gap contrasts. CSV file: Table_S36.csv.

**Table S37.** Lag identity contrasts. CSV file: Table_S37.csv.

**Table S38.** Exact k-mer recurrence tests. CSV file: Table_S38.csv.

**Table S39.** Exact recurrence sensitivity. CSV file: Table_S39.csv.

**Table S40.** Gap repeat composition; Gap repeat-family tests; Gap repeat-family sign-flip sensitivity; Gap repeat consensus architecture; Exact repeat-family intersections for long putative introns and controls; Repeat-family mean coverage and matched contrasts; Repeat-class intersections for matched putative introns. CSV files: Table_S40_composition.csv, Table_S40_families.csv, Table_S40_maxT.csv, Table_S40_consensus.csv, Table_S40_interval_families.csv, Table_S40_top.csv, Table_S40_interval_classes.csv.

**Table S41.** CoGe assembly and sequence census. CSV file: Table_S41.csv.

**Table S42.** Repeat-family intersections with rDNA-associated intervals; rDNA-associated repeat sequence homology; Repeat-class intersections with rDNA-associated intervals. CSV files: Table_S42_interval_families.csv, Table_S42_full_structural_local_alignments.csv, Table_S42_rotated_structural_alignments.csv, Table_S42_rdna_consensus_seed_screen.csv, Table_S42_interval_classes.csv.

**File S3.** Computational analyses, source tables, sequence-validation outputs and scripts, including additional plotting data for Figures S5, S18, S33 and S34.
